# KmerFormer: *k*-mer Transformers for Short-Read Metagenomic Taxonomic Classification and Systematic Comparison with Genomic Foundation Models

**DOI:** 10.64898/2026.12.18.775114

**Authors:** Ming-Ju Yang, Chien-Yu Chen, Ting-Yu Yen, Joyce Tzu-Yu Liu

## Abstract

Short-read metagenomic taxonomic classification increasingly relies on machine learning, but published comparisons differ in training data, tokenization, and evaluation design, and often evaluate reads simulated from the training reference genomes. We introduce KmerFormer, a transformer trained from scratch for genus-level short-read classification that extends MetaTransformer with up to 29 pre-norm layers, a two-layer classification head and reverse-complement augmentation. We compare KmerFormer with Nucleotide Transformer v2 (NT-v2), a pre-trained genomic foundation model adapted with LoRA, MetaTransformer, and Kraken 2. Evaluations cover gut and soil benchmarks, genomes with varying degrees of divergence from the training references within known genera, and community-level profiling under incomplete reference coverage. NT-v2 leads KmerFormer when labeled reads are scarce. At a 50M-read budget, however, KmerFormer using NT-v2’s 6-mer tokenizer reaches 69.5% versus 67.1% for NT-v2 on reference-derived gut reads while storing 77× fewer parameters. The same shift in relative performance occurs between the tested low and high training budgets on soil. Exact 13-mer KmerFormer also outperforms MetaTransformer on reference-derived gut reads at the same 50M-read budget. Longer 13-mers yield higher in-distribution accuracy, but this advantage reverses as test genomes become more divergent from the training references, with 6-mers retaining substantially higher accuracy. As divergence increases, Kraken 2 increasingly leaves reads unassigned, whereas neural classifiers without confidence thresholds assign every read, highlighting distinct trade-offs among read classification, abundance estimation, and taxon detection. These results support KmerFormer as a practical from-scratch alternative when labeled data are abundant and show that model and tokenizer selection should account for divergence from the training references, computational resources, and the intended task.

**Key Points:**

- Pre-training is most useful when labeled reads are scarce; as the training set grows, a compact model trained from scratch matches or exceeds an adapted foundation model.
- At a 50M-read budget under the shared 6-mer representation, KmerFormer outperforms Nucleotide Transformer v2 while storing 77*×* fewer parameters; its exact 13-mer configuration also outperforms MetaTransformer on the gut test set.
- Longer 13-mers provide higher in-distribution accuracy, whereas 6-mers retain substantially higher accuracy as test genomes become more divergent from the training references.
- Model selection should account for labeled-data availability, divergence from the training references, *k*-mer representation, and the intended task, alongside in-distribution accuracy.

## 1 Introduction

Short-read shotgun sequencing is widely used in human microbiome studies [1, 2]. Because assembly and binning can be unreliable for complex communities, taxonomic profiling is routinely performed directly on individual reads of roughly 150 bp [3, 4]. The production standard remains exact *k*-mer matching, typically Kraken 2 [5] followed by Bayesian re-estimation of abundance with Bracken [6]. However, classification sensitivity declines when reads originate from genomes absent from the reference database [7–9]. Learned classifiers offer a potential solution, but their ability to generalize beyond the training references requires systematic evaluation.

Two broad strategies have emerged for learned short-read taxonomic classification: adapting pre-trained genomic foundation models (GFMs) [10–14] and training task-specific models from scratch on labeled reads [15, 16]. Recent reviews summarize GFM applications in bioinformatics [17, 18], and metagenome-specific models and GFM-based classifiers are also emerging [19–23]. Although self-supervised pre-training can provide transferable representations, evidence for taxonomic classification across many labels remains limited. For example, the 18 downstream tasks reported for Nucleotide Transformer v2 (NT-v2) [13] involve at most three labels, whereas our primary gut benchmark requires assigning each 150 bp read to one of 120 genera. Differences in datasets, label spaces, tokenizers, and evaluation protocols, together with inconsistent reporting of computational costs, complicate comparisons between the two strategies. It therefore remains unclear when genomic pre-training offers a practical advantage over training from scratch under comparable conditions.

Tokenizer choice affects genomic language-model performance [24], and biologically informed tokenizers are being proposed [25], but these tokenization choices have not been compared across model and data scales in one experiment. Simple *k*-mer profiles rival GFMs for representation learning [26], and reverse-complement equivariance has been incorporated into architectures [27–29] and training objectives [30], motivating direct tests of *k*-mer tokenization and reverse-complement augmentation for genus assignment. These developments complement work on assembled contigs and large-scale classical pipelines [31–33].

Exact matching and learned classification also differ in their treatment of uncertain reads. Kraken 2 can leave reads unassigned when matching evidence is insufficient [5], whereas a softmax classifier assigns every read unless a confidence threshold is applied [34]. Comparisons of accuracy across all reads must therefore account for differences in the proportion of reads classified.

Here, we investigate three questions: when does foundation-model adaptation outperform training from scratch; how does tokenizer performance change as test genomes diverge from the training references; and how do learned classifiers compare with Kraken 2 when all methods can abstain? We introduce KmerFormer, which extends MetaTransformer [16], and evaluate model depth, *k*-mer length, stride, and vocabulary indexing across labeled-read budgets. Our framework combines gut and soil benchmarks, evaluation on genomes absent from the training catalog, and community-level abundance and detection analyses (Fig. 1). An ANI ladder, based on skani average nucleotide identity [35], groups unseen genomes within known genera into strain, species, and far rungs; the far rung denotes no reliable same-genus reference hit. Shared GPU benchmarks quantify neural-model throughput and memory requirements.

**Figure 1:**
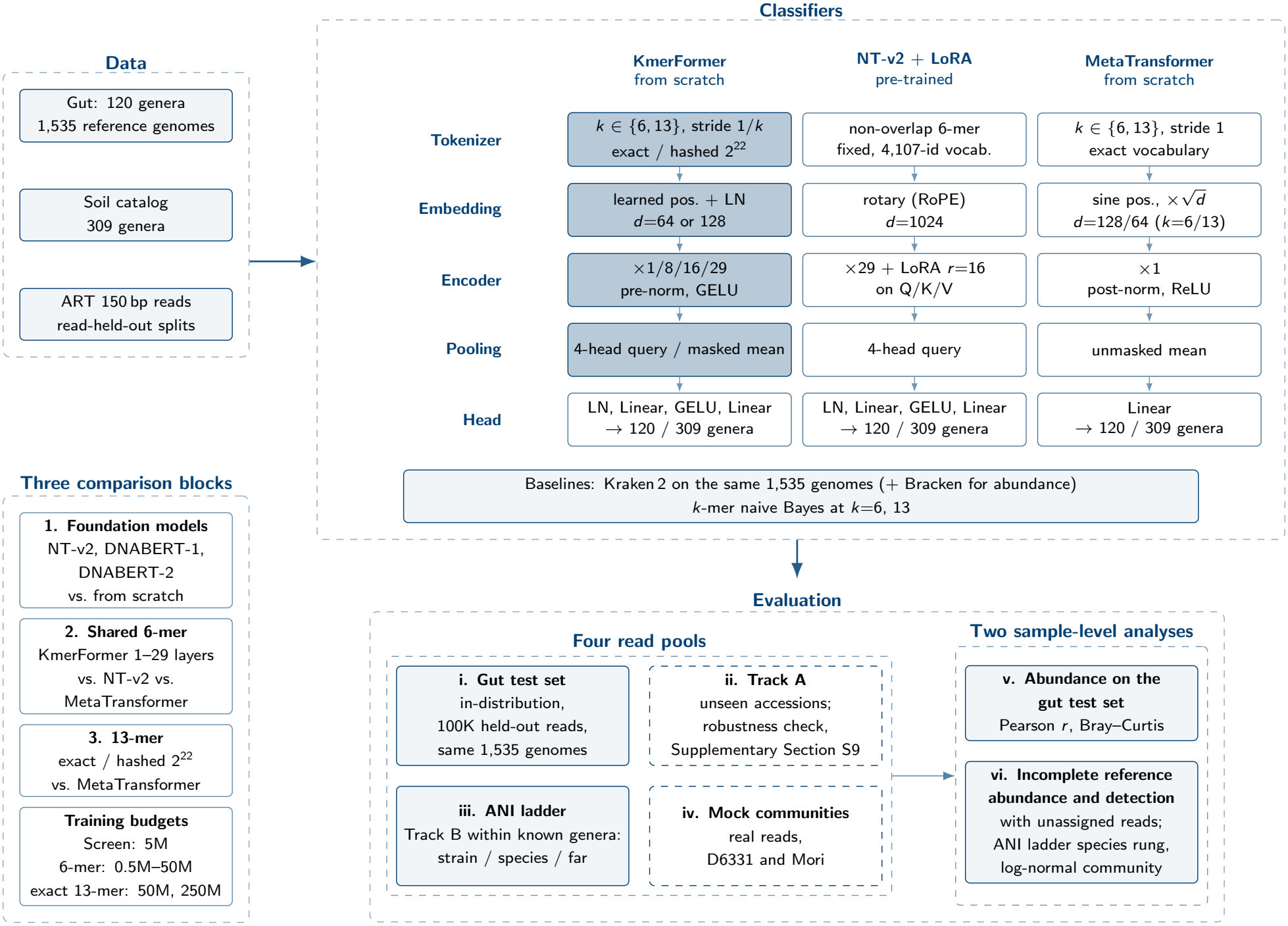
Study design. Reads pass through a five-stage classifier pipeline: tokenizer, embedding, encoder, pooling and head. Shading marks the KmerFormer components varied in this study. NT-v2 is adapted with low-rank adaptation (LoRA) on Q/K/V; MetaTransformer retains its single-layer design. The baselines are *k*-mer naive Bayes and Kraken 2 on the matched 1,535-genome index, with Bracken added for abundance analyses. Read-held-out denotes read-level, not genome-level, splitting. Track A (ii) separates accessions; the ANI ladder, Track B (iii), stratifies similarity to same-genus training references. Solid outlines mark primary evaluations; dashed outlines mark the accession-based robustness check (ii) and descriptive real-community panel (iv). Analyses (v) and (vi) assess abundance on the gut test set and incomplete-reference abundance and detection. ANI, average nucleotide identity; ART, short-read simulator; LN, layer normalization; GELU, Gaussian error linear unit; ReLU, rectified linear unit; RoPE, rotary position embedding; Q/K/V, query, key and value projections; pos., positional embedding; *d*, embedding width; *r*, LoRA rank.

The comparisons reveal a training-budget-dependent reversal between NT-v2 and KmerFormer, a shift from 13-mer to 6-mer superiority as genomes diverge from the references, and distinct trade-offs among accuracy, abstention, abundance estimation, and taxon detection. Together, these findings provide practical guidance for selecting classifiers according to labeled-data availability, reference similarity, computational resources, and the intended task.

## 2 Methods

### 2.1 Reference catalogs and training data

The gut catalog contains 1,535 human gut reference (HGR) and unclassified metagenomic species (UMGS) genome entries [36] assigned to 120 genera: 219 named RefSeq assemblies and 1,316 metagenome-assembled genomes (MAGs) resolved only to genus. ART [37] simulates 150 bp reads. Unless stated otherwise, models use the same balanced 50M-read source pool and primary test set. A *labeled-read budget* is the nominal number of genus-labeled simulated reads in the source pool before train/validation splitting. The pool contains 49.64M distinct sequence strings (99.28%; Supplementary Section S3).

RefSoil [38] supplies a second catalog of 309 soil genera, tested at 5M and 50M balanced reads with the same read length and one shared soil test set. Label space, composition, source and the NT-v2 recipe also differ (Supplementary Section S10), so soil serves as a cross-environment replication rather than a one-factor catalog comparison.

### 2.2 Evaluation datasets and divergence from the references

The evaluation framework covers six settings (Fig. 1):

i. *Gut test set*: 100,000 held-out reads from the training-reference genomes. KmerFormer and NT-v2 use reverse-complement test-time augmentation (RC-TTA; Supplementary Section S7); MetaTransformer uses its authors’ forward-only protocol. Reads are held out at the read level: 1,345 of the 99,997 distinct test sequences also occur in the 50M pool. Supplementary Section S3 reports exclusion controls and a separate archived 99,742-read NT-v2 pool (Section 3.1.2).
ii. *Track A*: accession-separated RefSeq assemblies, without divergence stratification. Removing three training-overlapping accessions leaves 580,000 of 595,000 simulated reads and 116 genera (Supplementary Sections S8– S9).
iii. *ANI ladder (Track B)*: genomes stratified by skani [35] similarity to same-genus training references, using the 95% species boundary [39]. Strain, species and far rungs represent different strains of represented species, different species of represented genera, and genomes without a reliable same-genus reference hit. ART simulates 5,000 reads per genome, capped at 10,000 per genus. Supplementary Section S14 and Table S11 specify boundaries, counts and alignment-fraction filters. The far definition does not establish ANI below 80%.
iv. *Sequenced mocks*: two Illumina replicates of ZymoBIOMICS D6331 and the Mori gut cell-mix [40] (DRR466867, MetaHIT extraction). Only sample-level abundance is evaluated; Mori expectations are pre-extraction, genome-mass-weighted compositions of eighteen equal-cell strains.
v. *Gut-test-set abundance*: genus profiles aggregated from the primary test predictions.
vi. *Incomplete-reference abundance and detection*: a log-normal community resampled without replacement from species-rung reads, retaining unassigned reads. This reuses a read pool rather than adding an independent dataset.

*In-distribution* evaluation (i) uses held-out reads from training-reference genomes; *out-of-genome* evaluation (ii, iii) uses assemblies absent from the training catalog. All reads in Tracks A and B belong to the 120 training genera. Novel-genus rejection is evaluated separately on L3 (Section 3.5.4). Track B is the primary analysis of divergence from the training references: none of its 560 retained genomes has reported ANI above 99.9% to a training reference, whereas Track A, an accession-based robustness check, includes nine (Supplementary Sections S8 and S9; Fig. S4).

### 2.3 Evaluation metrics

Read-level performance is genus Top-1 accuracy. Community profiles *p* are compared with expected composition *q* using Pearson correlation, Bray–Curtis dissimilarity [41] and, where relevant, Spearman correlation. On the gut test set, fractions divide by all reads: a Kraken 2 decline is incorrect for accuracy; in Bray–Curtis, a declined read counts toward no genus, whereas a misassigned read counts toward another genus. Conditional Bray–Curtis instead renormalizes over classified reads; coverage and conditional accuracy are reported separately.

Genus detection ranks genus–community pairs by predicted read fraction and reports sensitivity at 95% and 99% specificity on the tie-grouped ROC [42]. Supplementary Sections S6 and S11 give the interpolation, the recomputation without Kraken 2-declined reads and the denominators for incomplete-reference and real-mock profiles, which do not measure accuracy outside the label space.

### 2.4 Uncertainty scores and the unclassifiable output

We evaluated confidence-based abstention, leaving a read unassigned [34], for exact 13-mer KmerFormer trained at 50M and 250M reads and 29-layer 6-mer KmerFormer. The primary score is maximum softmax probability after RC-TTA [43], with a validation-NLL-fitted temperature (TS-MSP) [44]; Monte Carlo (MC) dropout [45] and a last-layer Laplace approximation [46, 47] are alternatives. The main threshold retains the most confident 99.065% of 500,000 validation reads, a target taken from Kraken 2’s gut-test coverage, and is fixed across test, ladder and L3 (492,000 reads from 123 novel-genus genomes). The common-read comparison scores the reads that KmerFormer 250M (TS-MSP), MetaTransformer 250M and Kraken 2 all classify. MetaTransformer keeps its original rule (raw maximum softmax probability *≥* 0.5), a choice made after both versions had been run (Supplementary Section S19).

### 2.5 Models and baselines

We compared KmerFormer, MetaTransformer [16] and NT-v2 [13]. NT-v2 uses a 29-layer, 500M-parameter pre-trained backbone adapted through low-rank adaptation (LoRA) [48], a parameter-efficient fine-tuning method [49]. It was selected from a 5M-read screen including DNABERT-1 [10] and DNABERT-2 [12] (Supplementary Section S5; Section 3.1). For the shared-tokenizer comparison, KmerFormer was trained from scratch with 1, 8, 16 or 29 layers using NT-v2’s non-overlapping 6-mer tokenizer. MetaTransformer retains its authors’ one-layer configuration.

KmerFormer combines *k*-mer embeddings, learned positional embeddings, a pre-norm transformer stack, pooling and a two-layer classifier (Fig. 2). At *k* = 6, the encoder uses *d*_model_ = 128, two attention heads and feed-forward width 512.

**Figure 2:**
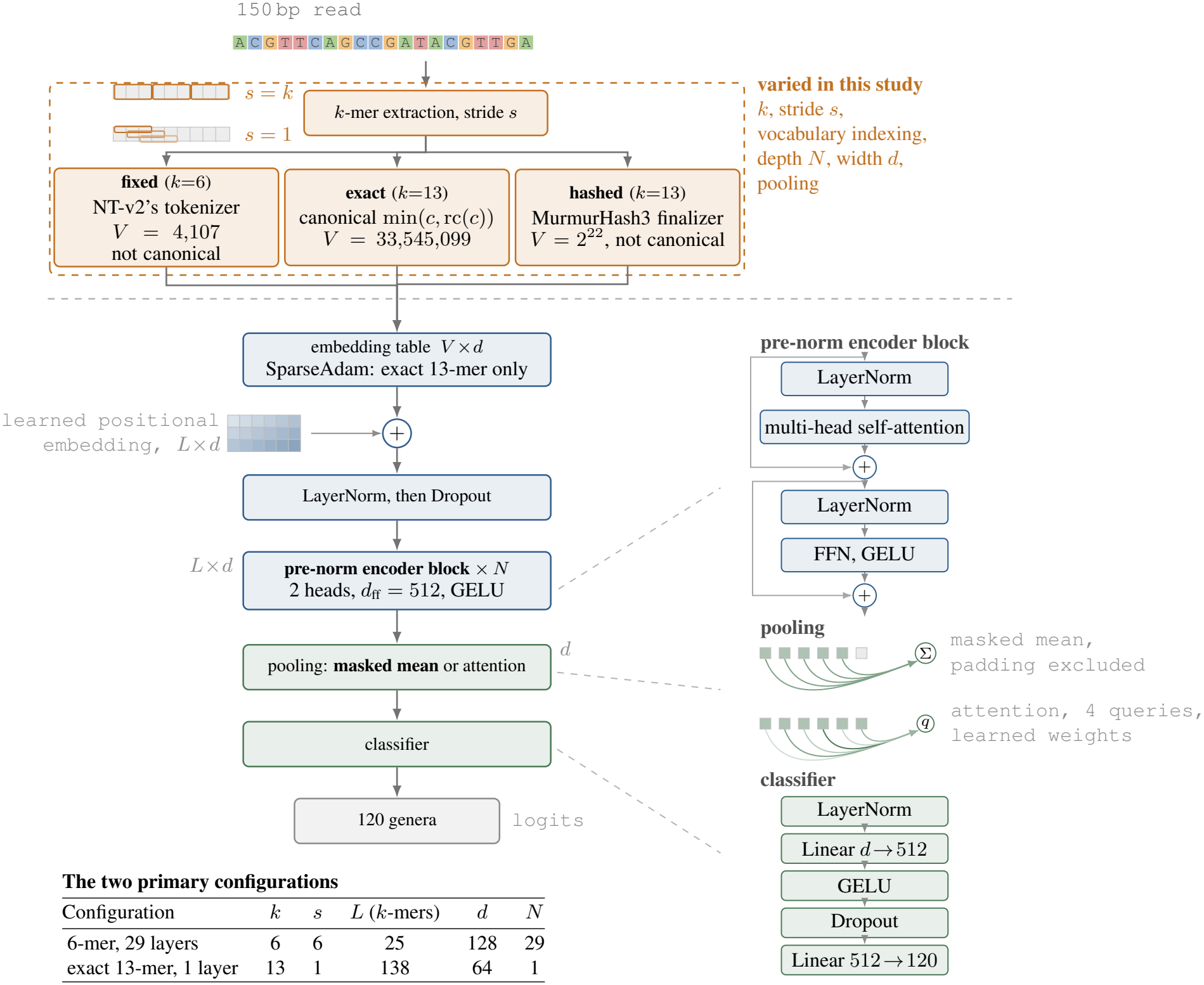
KmerFormer architecture. The stages below the dashed line are shared; encoder width, depth and pooling vary as indicated. Above the line, *k*, stride and the *k*-mer indexing scheme vary. At *k* = 6 the configurations load NT-v2’s tokenizer, whose 4,107-id vocabulary is the same at stride 6 and stride 1. At *k* = 13 the exact path enumerates MetaTransformer’s 33,545,099 canonical keys; the hashed path maps each 13-mer into 2^22^ buckets. The hashed *d*=128 table occupies 2 GiB, compared with 8 GiB for the exact *d*=64 table. The right-hand callouts open the encoder block, the two pooling options (masked mean and 4-query attention) and the two-layer classifier. *L* counts *k*-mer positions only, before the prepended class token and before padding; Table 2 reports the padded lengths, 32 and 140. SparseAdam applies only to the exact 13-mer vocabulary; the hashed table is dense and is updated with AdamW. No LayerNorm closes the encoder stack (Supplementary Table S8). Output sizes are shown for the 120 gut genera; soil models output 309. *V*, vocabulary size; *d*, embedding width; *N*, number of encoder blocks; *d*_ff_, feed-forward width; FFN, feed-forward network; GELU, Gaussian error linear unit; rc(*c*), reverse complement of *c*.

We evaluated masked mean and four-head attention pooling; both give a pooled vector of width *d* (Supplementary Section S13).

**Table 1:** Genus accuracy (%) along the ANI ladder. Each rung contains the same fourteen genera; far denotes no reliable same-genus reference hit. Retention is far-rung accuracy divided by strain-rung accuracy: **13–22%** for long-*k* versus **49–54%** for 6-mer configurations. Rows are ordered by strain-rung accuracy. Bold marks the highest far-rung accuracy. Point-estimate rankings reverse between strain and far in 32/36 cross-vocabulary pairs (nine long-*k* by four 6-mer configurations, including naive Bayes), distinct from the 24 neural-pair bootstrap comparisons in the text. Neural configurations use all 94,999, 109,997 and 114,991 matched-subset reads; naive Bayes uses an 18–37*×* smaller subsample, with sampling intervals near *±*1.2 rather than *±*0.2 points (Supplementary Table S13).

| Configuration | strain rung<br>(95–99% ANI) | species rung<br>(80–95% ANI) | far rung<br>(no reliable hit) | retention |
|---|---|---|---|---|
| *long k* |  |  |  |  |
| MetaTransformer 13-mer, 250M | 78.12 | 46.96 | 11.07 | 14% |
| KmerFormer exact 13-mer, 1 layer, 250M | 77.89 | 45.97 | 10.80 | 14% |
| KmerFormer exact 13-mer, 1 layer, 50M | 64.94 | 41.62 | 10.08 | 16% |
| MetaTransformer 13-mer, 50M | 62.66 | 41.54 | 11.10 | 18% |
| KmerFormer exact 13-mer, 16 layers, 50M | 55.89 | 35.59 | 8.47 | 15% |
| 13-mer naive Bayes | 55.62 | 41.96 | 12.36 | 22% |
| KmerFormer hashed 13-mer *d*=128, 1 layer | 50.03 | 31.51 | 6.57 | 13% |
| KmerFormer hashed 13-mer *d*=128, 16 layers | 44.41 | 29.50 | 6.55 | 15% |
| KmerFormer hashed 13-mer *d*=64, 16 layers | 39.14 | 28.11 | 6.39 | 16% |
| *k* = 6 |  |  |  |  |
| KmerFormer 6-mer, 29 layers | 45.87 | 45.77 | **22.37** | 49% |
| NT-v2 500M + LoRA, 6-mer | 41.87 | 42.26 | 20.79 | 50% |
| MetaTransformer 6-mer | 26.07 | 27.79 | 13.31 | 51% |
| 6-mer naive Bayes | 22.31 | 24.23 | 12.00 | 54% |

**Table 2:**
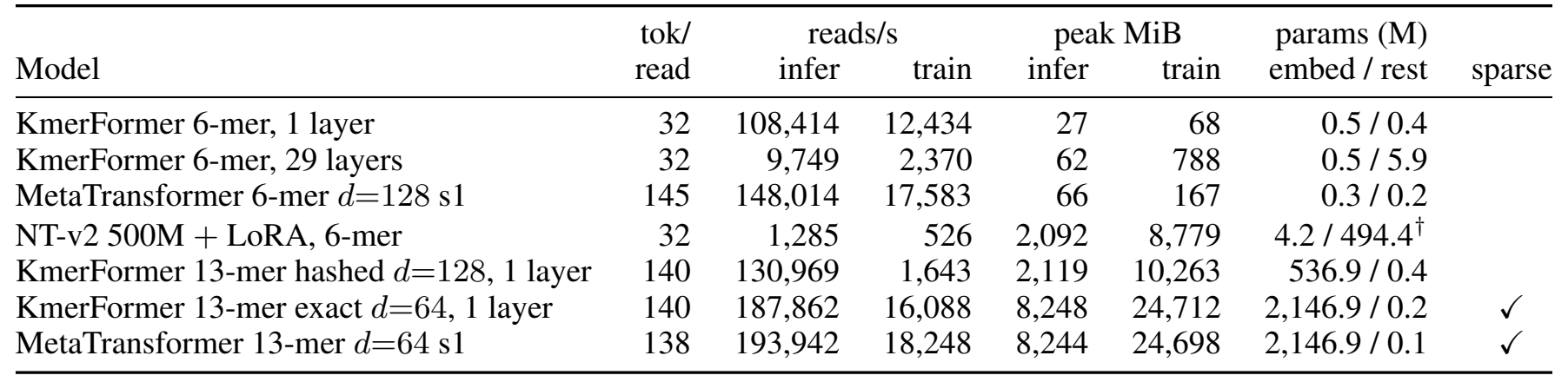
Throughput and peak memory. One RTX A6000 (48 GiB), batch 128, 150 bp synthetic reads. Inference times one forward pass on pre-tokenized GPU inputs; tokenization, input/output and the second RC-TTA pass are excluded. KmerFormer and NT-v2 share one code path; MetaTransformer is timed in its own codebase under the same device, batch and protocol. Parameters are split into the vocabulary embedding table and the remaining network. ^*†*^NT-v2 contains 498.6M parameters, of which 5.54M are trainable with LoRA. *d*=64/*d*=128 denote the shared embedding and encoder hidden width; s1 denotes stride-1 overlap; sparse marks SparseAdam embedding updates.

|  | tok/ | reads/s |  | peak MiB |  | params (M) |  |
| Model | read | infer | train | infer | train | embed / rest | sparse |
|---|---|---|---|---|---|---|---|
| KmerFormer 6-mer, 1 layer | 32 | 108,414 | 12,434 | 27 | 68 | 0.5 / 0.4 |  |
| KmerFormer 6-mer, 29 layers | 32 | 9,749 | 2,370 | 62 | 788 | 0.5 / 5.9 |  |
| MetaTransformer 6-mer *d*=128 s1 | 145 | 148,014 | 17,583 | 66 | 167 | 0.3 / 0.2 |  |
| NT-v2 500M + LoRA, 6-mer | 32 | 1,285 | 526 | 2,092 | 8,779 | 4.2 / 494.4<sup>†</sup> |  |
| KmerFormer 13-mer hashed *d*=128, 1 layer | 140 | 130,969 | 1,643 | 2,119 | 10,263 | 536.9 / 0.4 |  |
| KmerFormer 13-mer exact *d*=64, 1 layer | 140 | 187,862 | 16,088 | 8,248 | 24,712 | 2,146.9 / 0.2 | ✓ |
| MetaTransformer 13-mer *d*=64 s1 | 138 | 193,942 | 18,248 | 8,244 | 24,698 | 2,146.9 / 0.1 | ✓ |

Gut neural classifiers are optimized using unweighted multiclass cross-entropy over the 120 genus labels, without label smoothing.

Non-neural baselines are *k*-mer naive Bayes and Kraken 2 [5], with Bracken [6] used for specified abundance analyses. Kraken 2 uses default *k* = 35 and a matched 1,535-genome database with genus nodes between root and species; this genus-aware build is the complete-reference baseline. Taxonomy-construction controls are reported in Supplementary

Section S8 and Fig. S5; architectures and training settings appear in Supplementary Fig. S1 and Table S1.

### 2.6 Tokenization configurations

KmerFormer was trained with overlapping and non-overlapping 6-mers, hashed 13-mers (a MurmurHash3 64-bit finalizer into 2^22^ buckets [50, 51]; *d*=64 and *d*=128) and MetaTransformer’s exact canonical 13-mer vocabulary (*d*=64). Exact 13-mers are canonical and use SparseAdam; hashed 13-mers are non-canonical and use dense AdamW, so accuracy gaps combine hashing, strand handling and embedding optimization. MetaTransformer already uses hashing to reduce vocabulary memory [16], with a different multi-hash scheme. Vocabulary sizes, token counts, embedding memory and the index formula are in Supplementary Section S1.

## 3 Results

### 3.1 Foundation model comparison

We first screened three genomic foundation models for genus-level classification of 150 bp reads at a 5M-read budget, then compared the selected backbone with KmerFormer across labeled-read budgets. The screen included NT-v2 (500M parameters, 29 layers, non-overlapping 6-mers), DNABERT-1 (overlapping 6-mers) and DNABERT-2 (byte-pair encoding). Each used its pre-training tokenizer, LoRA with rank 16 on the query/key/value projections, and the same attention-pooling head.

#### 3.1.1 Backbone screen

NT-v2 achieved the highest accuracy at 63.05%, followed by DNABERT-1 at 61.78% and DNABERT-2 at 58.88% (Fig. 3a). Scores were calculated from stored predictions on each model’s 500,000-read internal validation split (Supplementary Section S5; Table S2). These results support selecting NT-v2 among the tested adaptation pipelines. Its pre-training corpus includes 667 bacterial genomes among 850 genomes [13], whereas DNABERT-1 was pre-trained on the human genome alone [10]. Corpus composition may therefore contribute to the ranking, consistent with evidence that task-specific design and pre-training data influence downstream performance [18]. However, because the backbone, tokenizer and corpus vary together, the screen isolates neither corpus effects nor tokenizer-specific performance limits.

**Figure 3:**
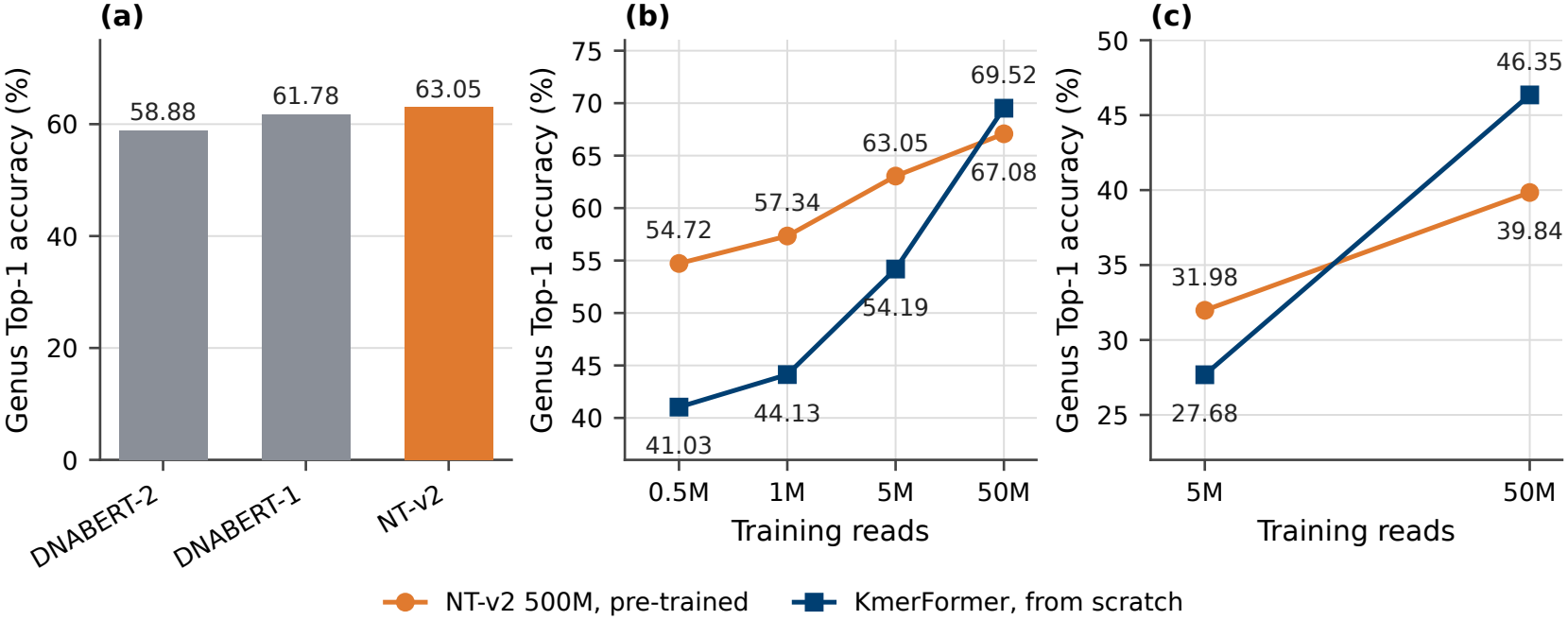
Foundation models versus from-scratch training. (a) Genus Top-1 for three backbones at 5M reads, used to select NT-v2, from each backbone’s stored predictions on a 500,000-read internal validation split. (b,c) NT-v2 versus 29-layer KmerFormer at increasing labeled-read budgets on gut (b, 120 genera, 0.5M–50M reads) and soil (c, 309 genera, 5M and 50M reads). Panel (c) tests whether the direction of the crossover in (b) is restricted to gut; soil also changes the label space, composition, source and NT-v2 recipe, and both soil budgets share one test set. Training-set sizes are equally spaced categories; connecting lines imply neither interpolation nor a precise crossover budget. Depth is matched in both environments. In panel (b), KmerFormer at every budget and NT-v2 at 50M are scored on the primary 100,000-read pool, distinct from the archived 99,742-read series containing the 250M NT-v2 results (Section 3.1.2; Supplementary Section S3). NT-v2 at 5M is its internal validation score on 500,000 reads, and NT-v2 at 0.5M and 1M are reported scores on 100,000 reads whose identities were not recorded, so the gut differences below 50M compare different evaluation sets. NT-v2 500M denotes the 500-million-parameter NT-v2 model.

#### 3.1.2 Labeled-read budget

NT-v2 outperformed 29-layer KmerFormer at smaller gut training budgets (Fig. 3b). At 0.5M, 1M and 5M reads, NT-v2 achieved 54.72%, 57.34% and 63.05% accuracy, respectively, versus 41.03%, 44.13% and 54.19% for KmerFormer. At 50M reads, the ordering reversed: KmerFormer achieved 69.52% versus 67.08%, a 2.44-percentage-point advantage (Section 3.2.1). Only the 50M comparison uses the same test set; the lower-budget NT-v2 scores use the evaluation pools specified in Fig. 3.

The same reversal occurred on soil, where both budgets share one test set (Fig. 3c). At 5M reads, NT-v2 achieved 31.98% versus 27.68% for KmerFormer; at 50M, KmerFormer achieved 46.35% versus 39.84%. This supports replication across environments, although differences in reference composition, label space and the NT-v2 training recipe prevent attributing cross-environment differences to any single factor (Supplementary Section S10; Table S5).

Increasing KmerFormer depth from 16 to 29 layers produced the largest gains at 50M reads: 1.58 percentage points on gut and 2.67 on soil. At smaller budgets, gains were negligible or slightly negative on gut and modest on soil (Supplementary Section S4; Table S5).

In the separate archived NT-v2 series, warm-start continuation from 50M to 250M reads increased accuracy from 67.12% to 67.29%. A 250M run with newly initialized adapters and classifier achieved 64.84%. These results use the archived 99,742-read evaluation pool and differ in initialization and optimization; they describe specific training recipes rather than a single scaling curve (Supplementary Sections S3–S4).

Thus, NT-v2 led at the smaller tested budgets, whereas KmerFormer led at 50M reads in both environments. KmerFormer also stores approximately 1*/*77 as many parameters and achieves 7.6 *×*NT-v2’s single-forward-pass throughput on the same GPU (Section 3.5).

### 3.2 6-mer comparison

At the 50M-read budget, we compared KmerFormer and NT-v2 using the same non-overlapping 6-mer tokenizer, 29-layer depth, 120-genus label space and primary gut test set. Their architectures and training strategies differ: NT-v2 adapts a frozen pre-trained *d* = 1024 backbone with LoRA, whereas KmerFormer trains a *d* = 128 transformer from scratch. MetaTransformer provides an additional baseline using its authors’ one-layer, overlapping stride-1 configuration; stride-6 retraining is reported in Supplementary Section S17.

#### 3.2.1 Comparison with NT-v2

The 29-layer KmerFormer achieved 69.52% accuracy versus 67.08% for NT-v2, a 2.44-percentage-point advantage (Fig. 4a). It stores 6.45M parameters, approximately 1*/*77 of NT-v2’s 498.6M, although its trainable parameter count is slightly higher: 6.45M versus 5.54M. NT-v2’s trainable parameters comprise 2.85M in LoRA adapters and 2.69M in the pooling and classification head. The 16-layer KmerFormer also exceeded NT-v2, achieving 67.94% with 3.88M stored parameters.

**Figure 4:**
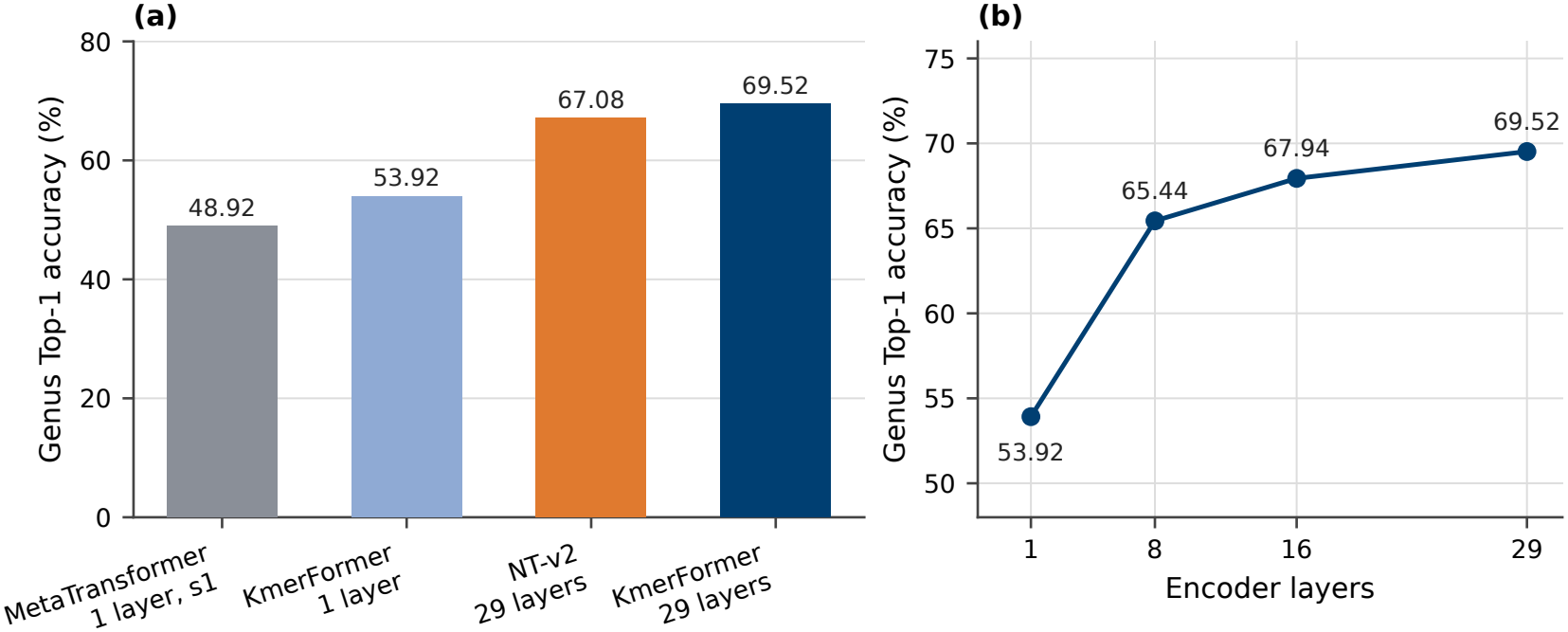
Three architectures at *k* = 6. All use the same 50M-read supervised source pool and genus label space. KmerFormer and NT-v2 share the non-overlapping tokenizer and 29-layer depth in the primary matched comparison; MetaTransformer is shown at its authors’ stride-1 design (s1 denotes stride 1). (a) Genus Top-1 on the gut test set, with one- and 29-layer KmerFormer configurations separating within-model depth gains from the one-layer cross-architecture gap. (b) KmerFormer depth series on the same test set; incremental gains diminish. Out-of-genome comparisons appear in Supplementary Fig. S6 (Track A) and Section 3.4 (ANI ladder).

Within KmerFormer, accuracy increased from 53.92% to 65.44%, 67.94% and 69.52% at 1, 8, 16 and 29 layers, respectively, with diminishing incremental gains (Fig. 4b). The 29-layer model exceeded one-layer MetaTransformer by 20.60 percentage points (69.52% versus 48.92%); at one layer each, the gap was 5.00 points. These cross-model comparisons also differ in stride and architecture. All configurations exceeded 6-mer naive Bayes (25.9%). Out-of-genome depth trends are reported in Section 3.4.

#### 3.2.2 Controls for stride, pooling and reverse complement

Stride-1 tokenization lowers 16-layer accuracy from 67.94% to 62.75% at about four times the training memory; mean instead of attention pooling changes 5M-read accuracy by less than run-to-run variation; and RC-TTA changes the 6-mer configurations by at most 0.21 points but adds 5.44–6.95 points to the hashed 13-mer configurations (Supplementary Sections S7, S13, S15 and S16).

### 3.3 13-mer comparison

We compared exact canonical 13-mer configurations with smaller, non-canonical hashed alternatives (Section 2.6). At the 50M-read budget, single-layer exact KmerFormer achieved 91.15% accuracy on the gut test set, versus 87.46% for MetaTransformer and 86.80% for single-layer hashed *d* = 128 KmerFormer (Fig. 5).

**Figure 5:**
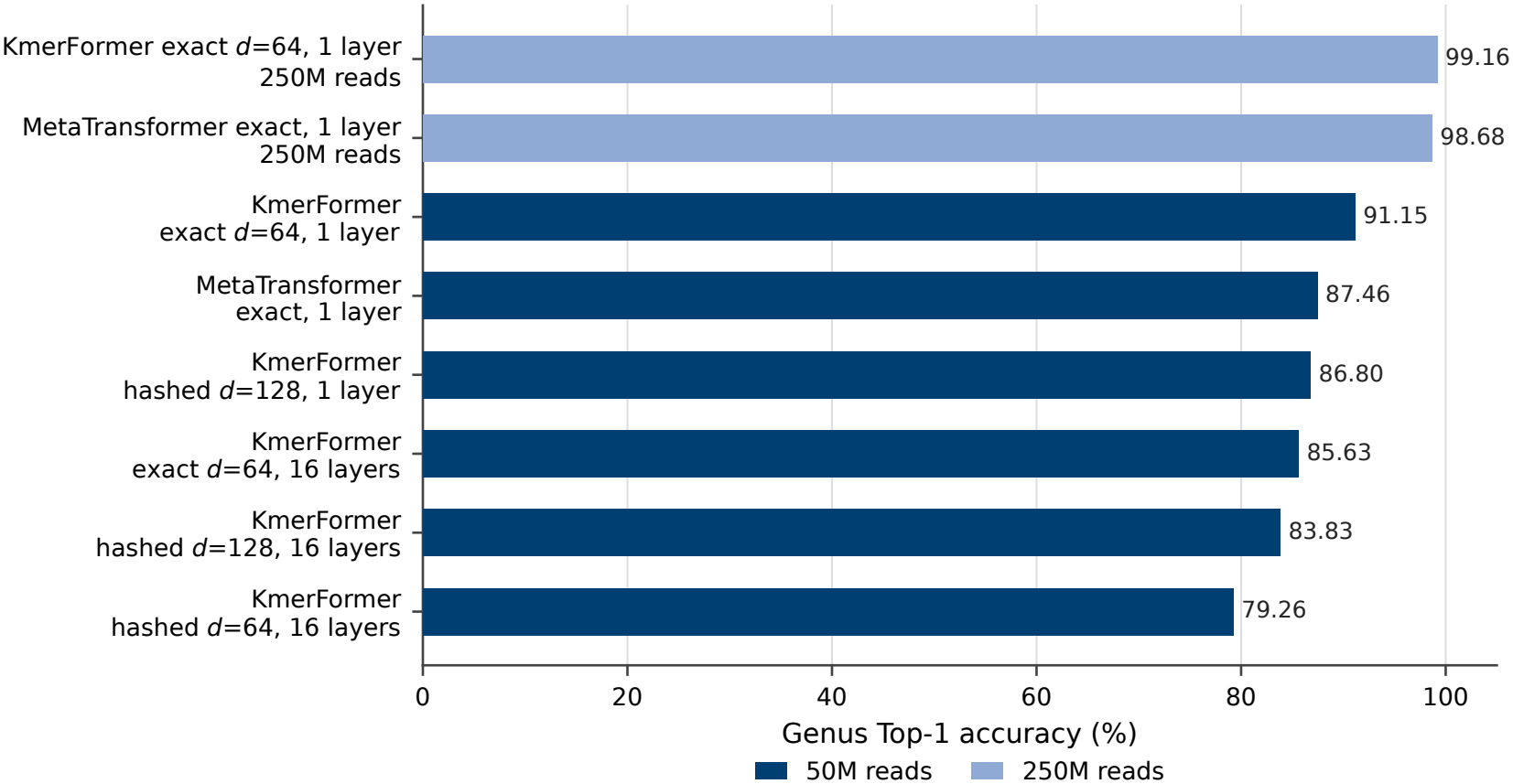
Accuracy of the 13-mer configurations on the gut test set. The lower six configurations use the same 50M-read source pool; the single-layer exact configuration is shown with its higher-accuracy mean pooling. The exact configurations use the 33,545,099-entry canonical vocabulary, whereas the non-canonical hashed configurations map packed 13-mers into 2^22^ buckets; *d*=64/*d*=128 denote the embedding width. The top two repeat the exact KmerFormer–MetaTransformer comparison at 250M reads on the same primary 100,000-read test set. This ordering reverses on Track A at 250M reads (Supplementary Fig. S7). Table 1 separately compares 6-mer and 13-mer configurations along the ANI ladder.

The primary exact comparison matches vocabulary, 50M-read source pool, 120 labels, test set and encoder dimensions (*d* = 64, two heads, *d*_ff_ = 512, one layer, dropout 0.1). KmerFormer reaches 91.15% versus MetaTransformer’s 87.46%, a 3.69-point margin, with similar single-pass cost (Table 2); RC-TTA changes KmerFormer by only 0.008 points, and MetaTransformer is scored forward-only. Both use mean pooling; replacing KmerFormer’s mean pooling with attention pooling lowers its accuracy to 90.74% (Supplementary Section S7; Section S12, Table S8; Section S13, Table S10).

Converting KmerFormer to MetaTransformer’s recorded architecture, available training hyperparameters and 90,936 non-embedding parameters gives 90.17%, retaining 2.71 of the 3.69 points; the individual changes are non-additive, and token-sequence handling, random read trimming, checkpoint selection and data shuffling are not isolated (Supplementary Section S12).

At 16 layers, exact *d* = 64 reaches 85.63%, hashed *d* = 64 79.26% and hashed *d* = 128 83.83%, with embedding tables of 8, 1 and 2 GiB, respectively. These configuration gaps include canonicalization and optimization differences.

At matched attention pooling, one-layer exact scores 90.74% versus 85.63% at sixteen layers; the primary mean-pooling comparison additionally changes pooling. One-layer hashed *d* = 128 leads its deeper counterpart by 2.97 points.

The exact one-layer model stores 99.99% of its 2.15 B parameters in the shared lookup table, leaving 187,704 above it versus MetaTransformer’s 90,936. Because both exact models are dominated by the same lookup table, table size alone does not explain their accuracy difference. Long *k*-mers alone carry a strong signal: the non-neural 13-mer naive Bayes baseline reaches 74.9%. RC-TTA barely changes the exact canonical models, whose reverse complements share ids, but helps the hashed ones; canonicalization and hashing are not separately controlled (Supplementary Section S7).

At the 250M-read budget, KmerFormer reaches 99.155% versus MetaTransformer’s 98.683% on the same primary 100,000-read test set, a 0.472-point margin (Supplementary Section S12). Increasing the labeled training budget fivefold therefore raises KmerFormer’s score on the gut test set from 91.15% to 99.16%, bringing this evaluation close to saturation.

On real reads, supplementary evaluation of the 50M- and 250M-read single-layer exact checkpoints gives Pearson correlations ranging from 0.487 to 0.509 across the two D6331 replicates, and 0.601 and 0.576, respectively, on the matched 1.5M-read Mori pool. Every genus-bootstrap interval includes zero, so these results are descriptive (Supplementary Section S11; other models in Supplementary Table S6).

### 3.4 Out-of-genome experiments

The ANI ladder (Track B) tests genomes absent from the training references while holding fourteen known genera fixed across strain, species and far rungs (Section 2.2; Supplementary Section S14).

#### 3.4.1 ANI ladder

The relative performance of 6-mer and 13-mer configurations reversed along the ANI ladder (Table 1; Supplementary Fig. S9). At the common 50M-read budget, single-layer exact 13-mer KmerFormer outperformed 29-layer 6-mer KmerFormer on the strain rung (64.94% versus 45.87%). The 6-mer model led on the species rung (45.77% versus 41.62%) and far rung (22.37% versus 10.08%), where no same-genus reference hit passed the skani screening and alignment-fraction criteria.

Increasing MetaTransformer’s 13-mer training budget from 50M to 250M reads raised strain-rung accuracy from 62.66% to 78.12% and species-rung accuracy from 41.54% to 46.96%, while far-rung accuracy remained essentially unchanged (11.10% versus 11.07%). Rankings differ on the subset of far-rung reads classified by Kraken 2 (Section 3.5.3).

We summarize accuracy retention as

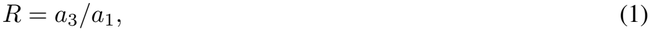

where *a*_1_ and *a*_3_ are strain- and far-rung accuracies (read-weighted genus counts in Supplementary Table S12). The nine long-*k* configurations in Table 1 retain 13–22%, versus 49–54% for its four 6-mer configurations, across depths, implementations and neural/non-neural models. The single-layer 6-mer KmerFormer of the depth series (Supplementary Section S14) retains 45%, just below this band. Equal genus weighting preserves the separation (14–25% versus 49–53%; Supplementary Table S14).

The split persists when strain-rung accuracies cross, and retention describes the shape of a curve rather than the overall value of a model (Supplementary Section S14).

A paired genus/genome bootstrap preserves the vocabulary-level separation: all 24 neural cross-vocabulary pairs have positive 6-mer-minus-long-*k* retention intervals, and sixteen also show an endpoint reversal (Supplementary Section S14). These exploratory intervals concern fixed checkpoints and sampled taxa, not training-seed variation. Together, these comparisons support a consistent association between *k*-mer length and sensitivity to divergence across neural and non-neural classifiers.

Depth acts in opposite directions on the two vocabularies. Far-rung accuracy of the 6-mer KmerFormer rose from 12.01% at one layer to 22.37% at 29, whereas the tested 13-mer configurations were more accurate with one layer than with 16 on every rung; these configurations also differ in pooling (Supplementary Section S14).

#### 3.4.2 Embedding structure

The pooled representations provide a complementary view of the same transition. Genus-neighbor purity, the fraction of each read’s twenty nearest neighbors in the original embedding space that share its genus (Supplementary Section S14), reproduces the crossover between the strain and far rungs (Fig. 6); with the same fourteen genera at every rung, chance purity is 7.1%.

**Figure 6:**
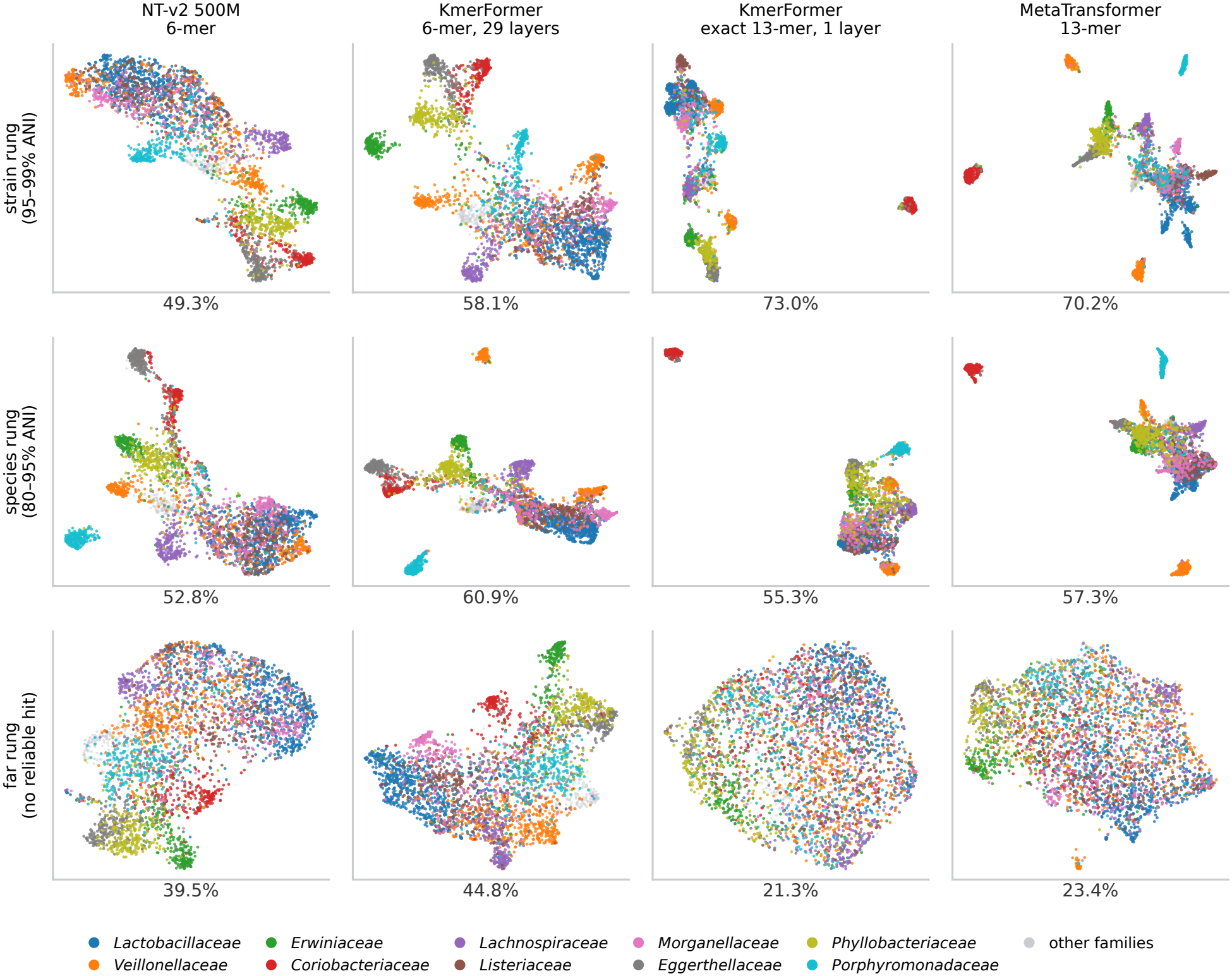
Embeddings along the ANI ladder. Rows show strain, species and far rungs; far denotes no reliable same-genus reference hit. Columns show four models. Each panel is a uniform manifold approximation and projection (UMAP) [52] of pooled vectors for 250 reads from each of fourteen genera (3,500 reads; Supplementary Section S14). Fixed colors identify the ten most frequent annotated families across panels; remaining reads are gray. Percentages show genus purity among twenty nearest neighbors in the original embedding space (chance: 7.1%). The 6-mer KmerFormer overtakes both 13-mer configurations at the species rung. ANI, average nucleotide identity; NT-v2 500M, the 500-million-parameter NT-v2 model.

Genus purity also reverses (Fig. 6): the exact 13-mer KmerFormer and MetaTransformer begin above the 29-layer 6-mer KmerFormer and NT-v2 (73.0% and 70.2% versus 58.1% and 49.3%) but end below them (21.3% and 23.4% versus 44.8% and 39.5%). The 6-mer KmerFormer overtakes both long-*k* models at the species rung; NT-v2 does so at the far rung. The 6-mer models retain 77–80% of their initial purity and the long-*k* models 29–33%. Similar within-representation trajectories across codebases support representation-dependent sensitivity. Purity is computed without the classifier head but uses representations learned through supervised training, so it is not independent of the classification objective.

Together, these results suggest that the in-distribution advantage of 13-mers may partly reflect recognition of reference-specific sequence patterns. Performance on reference-derived reads should therefore be interpreted alongside generalization to divergent genomes.

### 3.5 Compute cost, abstention and sample-level evaluation

#### 3.5.1 Speed and memory

Table 2 reports throughput and peak memory for selected neural configurations on one RTX A6000 at batch 128. Inference measures one forward pass on pre-tokenized inputs and excludes RC-TTA’s second pass. Intermediate configurations are in Supplementary Table S17.

At matched 29-layer depth, KmerFormer achieves 7.6*×* NT-v2’s single-pass inference throughput and 4.5*×* its training throughput, using approximately 1*/*34 and 1*/*11 as much peak inference and training memory, respectively (Table 2).

Vocabulary memory dominates at long *k*: one-layer 13-mer MetaTransformer needs 8,244 MiB of peak inference memory, against 66 MiB at *k* = 6 (the two also differ in width and tokens per read), and exact 13-mer training exceeds a 24 GiB card, which is why hashed alternatives are reported. Supplementary Section S16 compares training speed across vocabularies, one-layer MetaTransformer at *k* = 6 and Kraken 2 on CPU.

#### 3.5.2 Sample-level metrics

Adding genus nodes to Kraken 2’s otherwise matched index increased gut-test abundance correlation from 0.831 to 0.9999 and reduced Bray–Curtis dissimilarity from 0.111 to 0.005. Detection changed little: genus-aware and species-only builds achieved areas under the receiver operating characteristic curve (AUROCs) of 0.955 and 0.954, respectively (Supplementary Section S6; Fig. S2). The abundance deficit therefore primarily reflects taxonomy construction.

The genus-aware build exceeded 250M-read exact 13-mer KmerFormer in detection sensitivity at 95% specificity by 2.84 percentage points. This gap narrowed to 0.42 points when all methods were evaluated only on Kraken 2-classified reads (Supplementary Section S6).

Across the learned configurations in Supplementary Fig. S2, read-level Top-1 spans 48.92–99.16%, whereas abundance correlation on partitions of the gut test set spans only *r* = 0.978–1.000. Correlation therefore compresses large read-level differences, to a degree that depends on community composition (Supplementary Section S6).

#### 3.5.3 Abstention behavior

As genomes diverged from the training references, Kraken 2’s unassigned fraction increased from 0.94% on the gut test set to 88.51% at the far rung, while incorrect assignments remained 0.00–3.92% of all reads (Fig. 7; ladder rungs use the fourteen genera present at every rung). Neural classifiers assigned every read unless a confidence threshold was applied.

**Figure 7:**
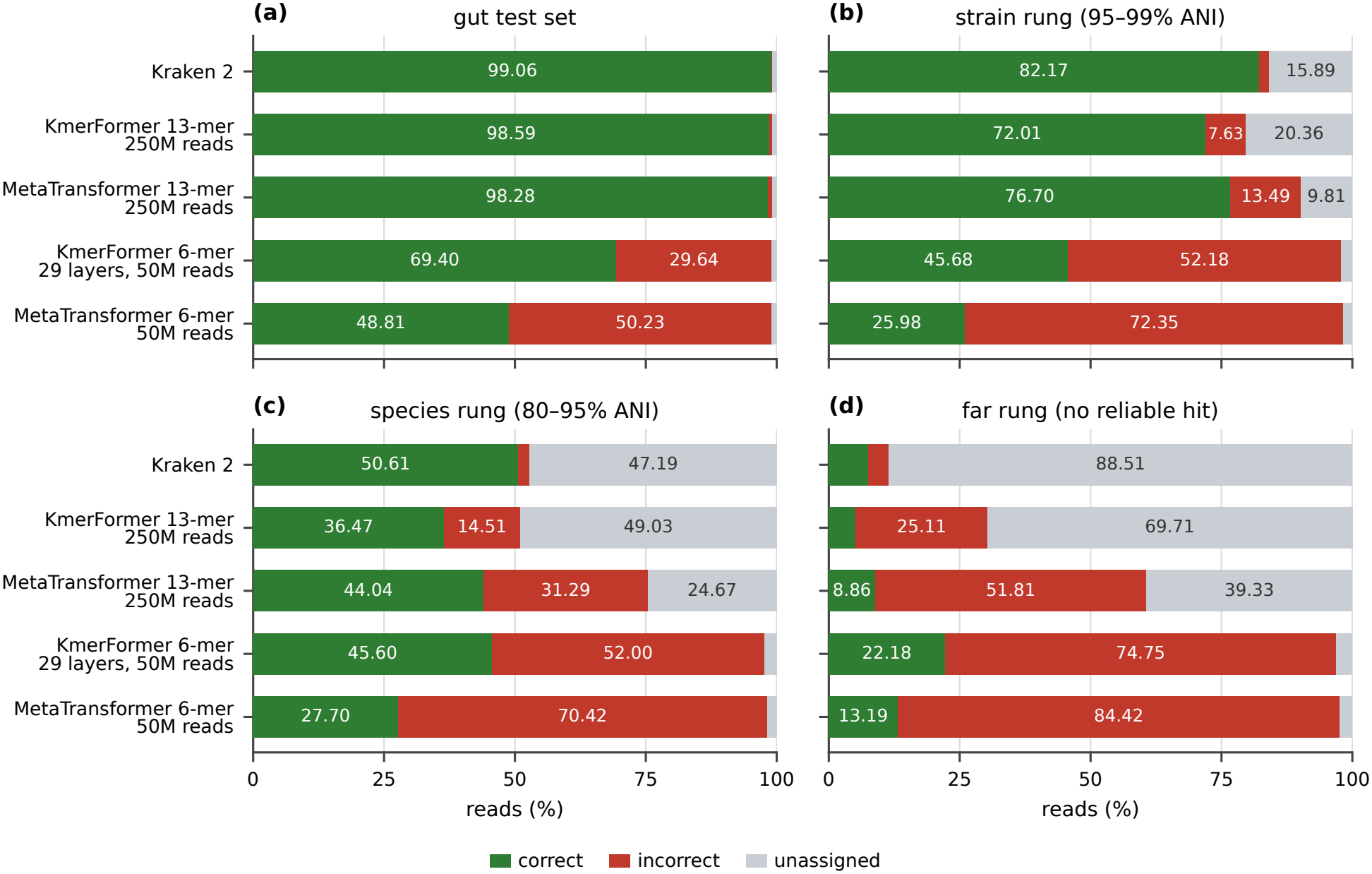
Correct, incorrect and unassigned reads when every method may abstain. Panels show (a) the gut test set and (b–d) the strain, species and far rungs of the ANI ladder, restricted to the fourteen genera present at every rung; the far rung has no reliable same-genus reference hit. Bars show Kraken 2 on the genus-aware 1,535-genome index (Supplementary Fig. S5), the exact 13-mer KmerFormer configuration and 13-mer MetaTransformer, both trained on 250M reads, and the 29-layer 6-mer KmerFormer configuration and 6-mer MetaTransformer, both trained on 50M reads. KmerFormer and MetaTransformer leave a read unassigned when its temperature-scaled maximum softmax probability falls below a threshold fixed on validation reads to retain 99.065% of them, Kraken 2’s gut-test coverage (Section 2.4). MetaTransformer’s thresholds are fitted on its own validation reads and replace its published rule, a raw maximum softmax probability of at least 0.5 (Supplementary Section S19). Each segment is a fraction of all reads in its evaluation pool. Without the threshold, both KmerFormer configurations assign every read (Section 3.5.3). ANI, average nucleotide identity.

On the gut test set, 250M-read exact 13-mer KmerFormer and Kraken 2 achieved 99.155% and 99.062% accuracy over all reads. Kraken 2 combined 99.065% coverage with 99.997% accuracy on classified reads; KmerFormer achieved 99.628% on that subset.

At the far rung, 250M-read exact 13-mer KmerFormer without a threshold misclassified 89.20% of all reads, whereas Kraken 2 left 88.51% unassigned. Among Kraken 2-classified reads, accuracy was 65.90% for Kraken 2, 40.97% for 250M-read MetaTransformer, 39.77% for 250M-read exact 13-mer KmerFormer, and 29.55% for 29-layer 6-mer KmerFormer. Thus, the 6-mer model’s advantage in the fraction of all far-rung reads correctly classified reverses on this Kraken 2-selected subset, which retains long exact matches to the references.

#### 3.5.4 Uncertainty scores and the unclassifiable output

When every method may decline reads and all three are scored on the 98,272 gut test reads they all answer (Section 2.4), KmerFormer misassigns 148 of them and MetaTransformer 604, against 2 for Kraken 2. KmerFormer is thus 0.46 points more accurate than MetaTransformer (95% interval 0.41 to 0.51) and 9.92 points more sensitive at 99% specificity (87.43% versus 77.51%). Kraken 2 remains the most accurate and leads KmerFormer in detection by 0.14 and 2.82 points at 95% and 99% specificity, against 2.84 and 20.07 points when all reads are scored. These gaps are measured on a different read pool with redrawn communities. The accuracy ordering on this primary pool persists under three further validation rules for KmerFormer and Kraken 2 confidence thresholds up to 0.5.

A validation-set threshold on the temperature-scaled maximum softmax probability (TS-MSP) lets KmerFormer report low-confidence reads as unclassifiable (Section 2.4). Temperature scaling gives the lowest calibration error; MC dropout ranks errors best only for the exact 13-mer configurations, and the Laplace approximation is practically identical to the deterministic model (Supplementary Section S19). Thresholds fitted for Kraken 2’s 99.065% coverage give 99.03–99.08% coverage on the test set. The 250M exact configuration then declines 919 reads and is 99.507% accurate on the rest, against Kraken 2’s 99.997%. Its remaining errors are confident: even at Kraken 2’s coverage set on the test set itself, its accuracy is 99.512%.

The threshold does not transfer to distant genomes (Fig. 7). On the far rung’s fourteen shared genera, the 29-layer 6-mer configuration accepts 96.93% of reads, of which 22.88% are correct, whereas Kraken 2 declines 88.51%. The 250M exact configuration declines 20.36%, 49.03% and 69.71% of reads at the strain, species and far rungs but still misassigns 25.11% of far-rung reads (89.20% without the threshold), against 3.92% for Kraken 2 (Fig. 7b–d). At the same 95% acceptance of gut test reads, the 250M exact configuration admits fewer far-rung reads than MetaTransformer at 250M (10.22% versus 15.67%; AUROC 0.971 versus 0.958; Supplementary Data 1). With the thresholds of Fig. 7, it also declines more far-rung reads and misassigns fewer (Fig. 7d). Reads from genera outside the label space (L3) are accepted at nearly each configuration’s far-rung rate. Separation is weak: across all scores and neural configurations the far-versus-L3 AUROC is 0.507–0.545, and neither Kraken 2, a deep ensemble nor a family-level fallback head separates the two (Supplementary Section S19). The scores support coverage control and an unclassifiable output, but do not reliably distinguish novel genera from distant genomes of known genera.

#### 3.5.5 Real and incomplete-reference communities

On two real mock communities, Pearson correlations range from *r* = 0.07 to 0.68, and every bootstrap interval over genera includes zero (Supplementary Table S6). These results are descriptive and do not support a reliable ranking among methods.

On the tested incomplete-reference log-normal community, the 29-layer KmerFormer gives the best neural Pearson point estimate (*r* = 0.522), while Kraken 2+Bracken leads overall at *r* = 0.818, ahead of raw Kraken 2 (*r* = 0.814), which leaves 50.1% of reads unassigned. At a 1% abundance threshold on this single community, KmerFormer recovers 22 of 33 expected genera, raw Kraken 2 recovers 18 and Kraken 2+Bracken recovers 23, with 10, 0 and 3 false positives, counted as genera predicted at or above 1% whose expected abundance is below 1%. This thresholded calculation differs from the detection protocol of Supplementary Fig. S2.

Over all 120 catalog genera, with each genus’s share taken over all reads so that unassigned reads count toward no genus, the 29-layer KmerFormer has Bray–Curtis dissimilarity 0.390, above raw Kraken 2’s 0.351 and Kraken 2+Bracken’s 0.204 (Supplementary Section S6).

## 4 Discussion

### 4.1 Contributions of KmerFormer

KmerFormer extends MetaTransformer [16] with pre-norm blocks, GELU activations, learned positional embeddings, optional attention pooling, a two-layer classifier, reverse-complement augmentation and depths up to 29 layers (Supplementary Table S8). The main contribution of this study is the comparative framework: evaluating training-data requirements, tokenization, generalization to unseen genomes, computational cost and abstention together. The results show that model rankings depend on both the evaluation setting and the intended task. Benefits from depth, hashing and reverse-complement augmentation also vary across configurations, precluding a single universally preferred design.

### 4.2 Practical guidance

The comparisons identify three linked choices: labeled-read budget, *k*-mer representation for the expected divergence from the references, and whether abstention is acceptable.

#### Match pre-training to the labeled-data regime

At 50M reads, KmerFormer exceeds NT-v2 under their shared 6-mer representation (69.5% versus 67.1%) while storing 77 *×*fewer parameters; with scarce labels, NT-v2 leads by 8.9 points on gut and 4.3 points on soil at 5M reads (on gut, NT-v2’s 5M score comes from its validation split). Trainable counts are comparable (6.45M versus 5.54M with LoRA), so the difference lies in stored parameters, throughput and memory. Pre-training is therefore most useful in the tested settings when labeled reads are limited. One plausible explanation is that pre-trained features help when supervision is scarce [13], whereas full task-specific training gains more than LoRA adaptation [48] of a frozen backbone as labels grow.

#### Choose *k* according to expected divergence from the references

Exact 13-mers give the highest accuracy among the learned configurations on the gut test set (91.15% at 50M reads) and on the strain rung, at the cost of an 8 GiB embedding table. At the common 50M-read budget, the 29-layer 6-mer configuration leads the single-layer exact 13-mer configuration from the species rung outward (45.77% versus 41.62%, and 22.37% versus 10.08% at the far rung), and the four 6-mer configurations in Table 1 retain 49–54% of their strain-rung accuracy at the far rung against 13–22% for the long-*k* configurations. Retention patterns across model families support an association between token length and sensitivity to divergence, although other configuration differences remain.

#### Consider abundance estimation, detection and abstention separately

Kraken 2 with Bracken gave the best abundance estimates on the tested incomplete-reference community. Confidence thresholds allowed neural classifiers to abstain but did not reliably distinguish novel genera from distant genomes of known genera. On gut reads accepted by all three methods, KmerFormer remained more accurate than MetaTransformer (99.849% versus 99.385%) and more sensitive at 99% specificity, while Kraken 2 was most accurate (Section 3.5.4). These conditional comparisons must be considered alongside coverage and performance over all reads.

### 4.3 Reporting recommendations

Benchmarks should pair reference-derived evaluations with tests on divergent genomes (Section 3.4) and report read-level accuracy alongside abundance and detection metrics across community compositions (Sections 3.5.2 and 3.5.5). For methods that abstain, report coverage, accuracy on accepted reads and acceptance of reads outside the label space, with thresholds fitted on validation data (Sections 3.5.3 and 3.5.4). Computational comparisons should specify timing scope and include embedding tables in parameter and memory totals (Section 3.5.1).

### 4.4 Limitations

These conclusions are bounded by the benchmark. Reads are simulated at 150 bp from two reference collections, the real-community panel is small, and the ANI ladder varies divergence from the references only within the trained genera; rejection of unseen genera is tested on a single simulated pool. The foundation-model comparison covers three general-purpose backbones. Most configurations were trained once (repeats in Supplementary Table S16 and Section S15), and the genus/genome bootstrap captures taxon sampling, not training seeds. The 5M screen that selected NT-v2 used internal validation splits, and NT-v2’s gut scores below 50M come from evaluation sets other than the primary test pool. Finally, comparisons are between complete configurations: NT-v2’s pre-training, width and LoRA adaptation are not separated, and the common-read analysis compares complete classifier–abstention pipelines on their jointly selected subset.

## 5 Conclusion

Under the tested settings, KmerFormer improves genus accuracy over NT-v2 at 50M labeled reads under the shared 6-mer representation while requiring far fewer stored parameters. Long *k*-mers give the highest accuracy on the gut test set, whereas shorter tokens retain more genus accuracy as divergence from the references increases. NT-v2 retains an advantage when labeled reads are scarce, but that advantage reverses by 50M reads. A validation-set confidence threshold lets KmerFormer report reads as unclassifiable; on the gut test reads that all three methods answer it is more accurate than MetaTransformer and less accurate than Kraken 2, and the tested scores do not reliably separate novel genera from distant known genera. Model selection should therefore consider labeled-data availability, divergence from the references, *k*-mer representation and whether abstention is acceptable rather than in-distribution accuracy alone.

## Acknowledgements

We thank Tzu-Shuo Su, I-Sin Chiu and Chen Zeng for helpful discussions of the research. The use of generative AI tools is described in Supplementary Section S18.

## Author contributions

M.-J. Yang designed and performed the experiments, analyzed the data and wrote the manuscript. C.-Y. Chen provided feedback on experiment design and data analysis. T.-Y. Yen provided clinical advice for the applications. J. T.-Y. Liu supervised the work.

## Ethics approval

This study used only publicly available bacterial genome assemblies and sequencing runs, together with short reads simulated from them. No human or animal subjects, samples or personal data were collected, and no ethical approval was required. The gut reference catalog consists of bacterial genomes assembled and released by an earlier study [36]; no human sequence data were analyzed.

## Data availability

The analysis code, including read-simulation commands, training configurations and evaluation scripts, is at https://github.com/m2lab-ntu/KmerFormer [53] under an MIT license. The version described here is tagged v0.2.0rc1, and the tag v0.2.0-submission preserves the original submission; evaluation records and primary-pool rescoring code are in reproduction/evaluation. The repository also holds the per-read predictions behind the abundance-versus-detection comparison and the evidence files needed to rescore existing predictions. Trained weights for four KmerFormer configurations are available at https://huggingface.co/ymj1123/kmerformer-0.2.0rc1-weights [54]: the 29-layer 6-mer model, the single-layer exact 13-mer model and the one-layer hashed *d* = 128 13-mer model at the 50M-read budget, and the single-layer exact 13-mer model at the 250M-read budget. The weight files are under an Apache-2.0 license and the tokenizer assets keep their upstream licenses.

Supplementary Data 1 documents the 1,535-entry gut catalog and its 120 genera, including the 219 named RefSeq assemblies; the 309 soil genera; the Track A candidate assemblies, including the three excluded for training overlap; and the Track B ANI ladder with each genome’s accession, rung-placing reference hit, ANI, alignment fraction and audit hits. The sequence-uniqueness and Mori-composition audits, paired-bootstrap results and recovered NT-v2 evaluation records accompany it.

The soil catalog is built from RefSoil [38]. The real mock-community data are public: ZymoBIOMICS D6331 under NCBI SRA accessions SRR33710519 and SRR33710518 [55], and the Mori gut mock under DDBJ accession DRR466867 [56].

## References

[1] Human Microbiome Project Consortium. Structure, function and diversity of the healthy human microbiome. Nature, 486(7402):207–214, 2012. doi: 10.1038/nature11234.

[2] Christopher Quince, Alan W. Walker, Jared T. Simpson et al. Shotgun metagenomics, from sampling to analysis. Nature Biotechnology, 35(9):833–844, 2017. doi: 10.1038/nbt.3935.

[3] Alexander Sczyrba, Peter Hofmann, Peter Belmann et al. Critical assessment of metagenome interpretation—a benchmark of metagenomics software. Nature Methods, 14(11):1063–1071, 2017. doi: 10.1038/nmeth.4458.

[4] Fernando Meyer, Adrian Fritz, Zhi-Luo Deng et al. Critical assessment of metagenome interpretation: the second round of challenges. Nature Methods, 19(4):429–440, 2022. doi: 10.1038/s41592-022-01431-4.

[5] Derrick E. Wood, Jennifer Lu, and Ben Langmead. Improved metagenomic analysis with Kraken 2. Genome Biology, 20:257, 2019. doi: 10.1186/s13059-019-1891-0.

[6] Jennifer Lu, Florian P. Breitwieser, Peter Thielen et al. Bracken: Estimating species abundance in metagenomics data. PeerJ Computer Science, 3:e104, 2017. doi: 10.7717/peerj-cs.104.

[7] Simon H. Ye, Katherine J. Siddle, Daniel J. Park et al. Benchmarking metagenomics tools for taxonomic classification. Cell, 178(4):779–794, 2019. doi: 10.1016/j.cell.2019.07.010.

[8] Florian P. Breitwieser, Jennifer Lu, and Steven L. Salzberg. A review of methods and databases for metagenomic classification and assembly. Briefings in Bioinformatics, 20(4):1125–1136, 2019. doi: 10.1093/bib/bbx120.

[9] Alexa B. R. McIntyre, Rachid Ounit, Ebrahim Afshinnekoo et al. Comprehensive benchmarking and ensemble approaches for metagenomic classifiers. Genome Biology, 18:182, 2017. doi: 10.1186/s13059-017-1299-7.

[10] Yanrong Ji, Zhihan Zhou, Han Liu et al. DNABERT: Pre-trained bidirectional encoder representations from transformers model for DNA-language in genome. Bioinformatics, 37(15):2112–2120, 2021. doi: 10.1093/bioinformatics/btab083.

[11] Eric Nguyen, Michael Poli, Marjan Faizi et al. HyenaDNA: Long-range genomic sequence modeling at single nucleotide resolution. In Advances in Neural Information Processing Systems (NeurIPS), volume 36, pages 43177–43201, 2023. doi: 10.52202/075280-1872.

[12] Zhihan Zhou, Yanrong Ji, Weijian Li et al. DNABERT-2: Efficient foundation model and benchmark for multi-species genomes. In International Conference on Learning Representations (ICLR), 2024. URL https://openreview.net/forum?id=oMLQB4EZE1.

[13] Hugo Dalla-Torre, Liam Gonzalez, Javier Mendoza-Revilla et al. Nucleotide Transformer: Building and evaluating robust foundation models for human genomics. Nature Methods, 22(2):287–297, 2025. doi: 10.1038/s41592-024-02523-z.

[14] Zhihan Zhou, Weimin Wu, Harrison Ho et al. DNABERT-S: Pioneering species differentiation with species-aware DNA embeddings. Bioinformatics, 41(Supplement_1):i255–i264, 2025. doi: 10.1093/bioinformatics/btaf188.

[15] Qiaoxing Liang, Paul W. Bible, Yu Liu et al. DeepMicrobes: Taxonomic classification for metagenomics with deep learning. NAR Genomics and Bioinformatics, 2(1):lqaa009, 2020. doi: 10.1093/nargab/lqaa009.

[16] Alexander Wichmann, Etienne Buschong, André Müller et al. MetaTransformer: Deep metagenomic sequencing read classification using self-attention models. NAR Genomics and Bioinformatics, 5(3):lqad082, 2023. doi: 10.1093/nargab/lqad082.

[17] Liang Shu, Jian Tang, Xin Guan et al. A comprehensive survey of genome language models in bioinformatics. Briefings in Bioinformatics, 27(1):bbaf724, 2026. doi: 10.1093/bib/bbaf724.

[18] Marton Veiner and Fran Supek. The DNA dialect: a comprehensive guide to pretrained genomic language models. Molecular Systems Biology, 22(3):309–332, 2026. doi: 10.1038/s44320-025-00184-4.

[19] Florian Mock, Fleming Kretschmer, Anton Kriese et al. Taxonomic classification of DNA sequences beyond sequence similarity using deep neural networks. Proceedings of the National Academy of Sciences, 119(35): e2122636119, 2022. doi: 10.1073/pnas.2122636119.

[20] Qiuyi Li, Wei Wu, Yiheng Zhu et al. GENERanno: A genomic foundation model for metagenomic annotation. bioRxiv, 2025. doi: 10.1101/2025.06.04.656517.

[21] Ollie Liu, Sami Jaghouar, Johannes Hagemann et al. METAGENE-1: Metagenomic foundation model for pandemic monitoring. arXiv preprint 2501.02045, 2025.

[22] Weimin Wu, Zhihan Zhou, Robert Riley et al. Uncovering the genomic manifold via scalable learning from the global microbiome. bioRxiv, 2025. doi: 10.1101/2025.01.30.635558.

[23] Yichun Gao, Jiaxing Bai, Feng Zhou et al. ICCTax: A hierarchical taxonomic classifier for metagenomic sequences on a large language model. Bioinformatics Advances, 5(1):vbaf257, 2025. doi: 10.1093/bioadv/vbaf257.

[24] LeAnn M. Lindsey, Nicole L. Pershing, Anisa Habib et al. The impact of tokenizer selection in genomic language models. Bioinformatics, 41(9):btaf456, 2025. doi: 10.1093/bioinformatics/btaf456.

[25] Xiaoxiao Zhou, Zihan Wang, Jingbo Shang et al. DNAMotifTokenizer: Towards biologically informed tokenization of genomic sequences. arXiv preprint 2512.17126, 2025.

[26] Abdulkadir Çelikkanat, Andres R. Masegosa, and Thomas D. Nielsen. Revisiting k-mer profile for effective and scalable genome representation learning. In Advances in Neural Information Processing Systems (NeurIPS), volume 37, pages 118930–118952, 2024. URL https://proceedings.neurips.cc/paper_files/paper/2024/hash/d76c56082390d960499e14ccc157e6a1-Abstract-Conference.html.

[27] Vincent Mallet and Jean-Philippe Vert. Reverse-complement equivariant networks for DNA sequences. In Advances in Neural Information Processing Systems (NeurIPS), volume 34, pages 13511–13523, 2021. URL https://proceedings.neurips.cc/paper/2021/hash/706608cfdbcc1886bb7eea5513f90133-Abstract.html.

[28] Hannah Zhou, Avanti Shrikumar, and Anshul Kundaje. Towards a better understanding of reverse-complement equivariance for deep learning models in genomics. In Proceedings of the 16th Machine Learning in Computational Biology Meeting (MLCB), volume 165, pages 1–33, 2022. URL https://proceedings.mlr.press/v165/zhou22a.html.

[29] Yair Schiff, Chia-Hsiang Kao, Aaron Gokaslan et al. Caduceus: Bi-directional equivariant long-range DNA sequence modeling. In Proceedings of the 41st International Conference on Machine Learning (ICML), volume 235, pages 43632–43648, 2024. URL https://proceedings.mlr.press/v235/schiff24a.html.

[30] Mingqian Ma. Reverse-complement consistency for DNA language models. arXiv preprint 2509.18529, 2025.

[31] Rongye Ye, Lun Li, Zheng Luo et al. TaxDistill: Improving metagenomic taxonomic annotation via distilled genomic foundation models. arXiv preprint 2605.28868, 2026.

[32] Qiong Chen, Boliang Zhang, Chen Peng et al. Kun-peng enables scalable and accurate pan-domain metagenomic classification. Briefings in Bioinformatics, 27(2):bbag119, 2026. doi: 10.1093/bib/bbag119.

[33] Giuseppe Defazio, Marco Antonio Tangaro, Graziano Pesole et al. kMetaShot: a fast and reliable taxonomy classifier for metagenome-assembled genomes. Briefings in Bioinformatics, 26(1):bbae680, 2025. doi: 10.1093/bib/bbae680.

[34] Yonatan Geifman and Ran El-Yaniv. Selective classification for deep neural networks. In Advances in Neural Information Processing Systems (NeurIPS), volume 30, 2017. URL https://proceedings.neurips.cc/paper_files/paper/2017/hash/4a8423d5e91fda00bb7e46540e2b0cf1-Abstract.html.

[35] Jim Shaw and Yun William Yu. Fast and robust metagenomic sequence comparison through sparse chaining with skani. Nature Methods, 20(11):1661–1665, 2023. doi: 10.1038/s41592-023-02018-3.

[36] Alexandre Almeida, Alex L. Mitchell, Miguel Boland et al. A new genomic blueprint of the human gut microbiota. Nature, 568(7753):499–504, 2019. doi: 10.1038/s41586-019-0965-1.

[37] Weichun Huang, Leping Li, Jason R. Myers et al. ART: A next-generation sequencing read simulator. Bioinformatics, 28(4):593–594, 2012. doi: 10.1093/bioinformatics/btr708.

[38] Jinlyung Choi, Fan Yang, Ramunas Stepanauskas et al. Strategies to improve reference databases for soil microbiomes. The ISME Journal, 11(4):829–834, 2017. doi: 10.1038/ismej.2016.168.

[39] Donovan H. Parks, Maria Chuvochina, Christian Rinke et al. GTDB: An ongoing census of bacterial and archaeal diversity through a phylogenetically consistent, rank normalized and complete genome-based taxonomy. Nucleic Acids Research, 50(D1):D785–D794, 2022. doi: 10.1093/nar/gkab776.

[40] Hiroshi Mori, Tamotsu Kato, Hiroaki Ozawa et al. Assessment of metagenomic workflows using a newly constructed human gut microbiome mock community. DNA Research, 30(3):dsad010, 2023. doi: 10.1093/dnares/dsad010.

[41] J. Roger Bray and J. T. Curtis. An ordination of the upland forest communities of southern Wisconsin. Ecological Monographs, 27(4):325–349, 1957. doi: 10.2307/1942268.

[42] Tom Fawcett. An introduction to ROC analysis. Pattern Recognition Letters, 27(8):861–874, 2006. doi: 10.1016/j.patrec.2005.10.010.

[43] Dan Hendrycks and Kevin Gimpel. A baseline for detecting misclassified and out-of-distribution examples in neural networks. In International Conference on Learning Representations (ICLR), 2017. URL https://arxiv.org/abs/1610.02136.

[44] Chuan Guo, Geoff Pleiss, Yu Sun et al. On calibration of modern neural networks. In Proceedings of the 34th International Conference on Machine Learning (ICML), volume 70, pages 1321–1330, 2017. URL https://proceedings.mlr.press/v70/guo17a.html.

[45] Yarin Gal and Zoubin Ghahramani. Dropout as a Bayesian approximation: Representing model uncertainty in deep learning. In Proceedings of the 33rd International Conference on Machine Learning (ICML), volume 48, pages 1050–1059, 2016. URL https://proceedings.mlr.press/v48/gal16.html.

[46] Agustinus Kristiadi, Matthias Hein, and Philipp Hennig. Being Bayesian, even just a bit, fixes overconfidence in ReLU networks. In Proceedings of the 37th International Conference on Machine Learning (ICML), volume 119, pages 5436–5446, 2020. URL https://proceedings.mlr.press/v119/kristiadi20a.html.

[47] Erik Daxberger, Agustinus Kristiadi, Alexander Immer et al. Laplace redux – effortless Bayesian deep learning. In Advances in Neural Information Processing Systems (NeurIPS), volume 34, pages 20089–20103, 2021. URL https://proceedings.neurips.cc/paper/2021/hash/a7c9585703d275249f30a088cebba0ad-Abstract.html.

[48] Edward J. Hu, Yelong Shen, Phillip Wallis et al. LoRA: Low-rank adaptation of large language models. In International Conference on Learning Representations (ICLR), 2022. URL https://openreview.net/forum?id=nZeVKeeFYf9.

[49] Neil Houlsby, Andrei Giurgiu, Stanislaw Jastrzebski et al. Parameter-efficient transfer learning for NLP. In Proceedings of the 36th International Conference on Machine Learning (ICML), volume 97, pages 2790–2799, 2019. URL https://proceedings.mlr.press/v97/houlsby19a.html.

[50] Kilian Weinberger, Anirban Dasgupta, John Langford et al. Feature hashing for large scale multitask learning. In Proceedings of the 26th Annual International Conference on Machine Learning (ICML), pages 1113–1120, 2009. doi: 10.1145/1553374.1553516.

[51] Hao-Jun Michael Shi, Dheevatsa Mudigere, Maxim Naumov et al. Compositional embeddings using complementary partitions for memory-efficient recommendation systems. In Proceedings of the 26th ACM SIGKDD International Conference on Knowledge Discovery and Data Mining (KDD), pages 165–175, 2020. doi: 10.1145/3394486.3403059.

[52] Leland McInnes, John Healy, Nathaniel Saul et al. UMAP: Uniform manifold approximation and projection. Journal of Open Source Software, 3(29):861, 2018. doi: 10.21105/joss.00861.

[53] [dataset] Ming-Ju Yang. KmerFormer: analysis code, read-simulation commands, training configurations and evaluation scripts. GitHub, m2lab-ntu/KmerFormer, version v0.2.0rc1, 2026. URL https://github.com/m2lab-ntu/KmerFormer.

[54] [dataset] Ming-Ju Yang. KmerFormer 0.2.0rc1 trained weights. Hugging Face, ymj1123/kmerformer-0.2.0rc1weights, 2026. URL https://huggingface.co/ymj1123/kmerformer-0.2.0rc1-weights.

[55] [dataset] University of Auckland. Gut Bugs in Anorexia Nervosa Trial: ZymoBIOMICS gut microbiome standard samples Zymo-GMS-1 and Zymo-GMS-2. NCBI Sequence Read Archive, SRR33710519 and SRR33710518 (BioProject PRJNA1268178), 2025. URL https://www.ncbi.nlm.nih.gov/sra/SRR33710519.

[56] [dataset] Hiroshi Mori et al. A benchmark of DNA extraction kits, PCR primers and bioinformatics analysis strategies for human gut microbiome analyses: cell-mix mock community of 18 human gut bacterial species, library Cmix_MetaHit_Hi. DDBJ Sequence Read Archive, DRR466867 (BioProject PRJDB10817), 2023. URL https://ddbj.nig.ac.jp/resource/sra-run/DRR466867.

