## Supplementary information for "KmerFormer: *k*-mer Transformers for Short-Read Metagenomic Taxonomic Classification and Systematic Comparison with Genomic Foundation Models"


---

This document collects supporting results and settings referenced from the main text: data splits, training configurations, the matched-scale backbone screen that selected NT-v2, detection and reverse-complement analyses, the full soil study matrix, the real mock-community breakdown, computational cost, and the uncertainty scores behind the unclassifiable output. Sections, figures, and tables are numbered with an “S” prefix.

#### S1 Model architectures (detail)

Figure S1 details the four compared classifier families. KmerFormer (panel c) extends MetaTransformer (panel a). The main-text family stacks 1/8/16/29 identical encoder blocks on the 6-mer tokenizer. The tokenization-axis configurations additionally vary the input representation at 16 blocks (overlapping 6-mer; hashed 13-mer mapped to $2^{22}$ buckets at embedding widths $d$=64/$d$=128; exact 13-mer at $d$=64) or the depth of the 13-mer configurations (1 block). MetaTransformer (a) is fixed at one block with mean pooling and a single linear classifier. NT-v2 (b) is a frozen 29-layer pre-trained backbone adapted with LoRA, and the $k$-mer naive Bayes (d) is non-neural.

At $k = 13$, panels (c) and (a) are matched in encoder dimensions and share the same 33,545,099-key canonical vocabulary. They do not use identical token sequences: KmerFormer prepends a class token and pads its resulting sequence to length 140, whereas MetaTransformer uses 138 $k$-mer positions without a prepended class token. Their remaining architectural differences are visible in and around the block: normalization placement, activation, masking of the mean and classifier depth. Section S12 adds the optimization settings.

**Hashed 13-mer indexing.** The **hashed** configuration instead maps each packed 13-mer directly into a fixed bucket table using feature hashing (Weinberger et al., ICML 2009, doi:10.1145/1553374.1553516), an approach also used for memory-efficient embedding tables (Shi et al., KDD 2020, doi:10.1145/3394486.3403059). MetaTransformer already uses hashing for this purpose, reporting hash embeddings for $k = 13$ with $2^{22}$ buckets and six hash weights per $k$-mer, and locality-sensitive hashing for $k = 15$ (Wichmann et al., NAR Genomics and Bioinformatics 2023, doi:10.1093/nargab/lqad082). Our implementation applies one 64-bit hash to each packed, non-canonicalized $k$-mer. A $k$-mer is packed using two bits per base, with $\mathrm{A, C, G, T}$ represented as $0, 1, 2, 3$ and the most significant base first, so that $c = \sum_j b_j 4^{k-1-j}$. Its embedding index is then

$$\mathrm{id}(c) = 3 + \big(\mathrm{fmix64}(c \oplus s) \ \& \ (B - 1)\big), \tag{1}$$

with seed $s = 42$ and $B = 2^{22} = 4{,}194{,}304$ buckets, where fmix64 is MurmurHash3’s 64-bit finalizer and $\oplus$ denotes bitwise exclusive or. The offset of three reserves id 0 for padding, id 1 for the class token prepended to every read, and id 2 for any $k$-mer containing a base outside $\{\mathrm{A, C, G, T}\}$. At $d_{\mathrm{model}} = 128$, this produces a 2 GiB embedding table. Dense hashed embeddings support the data-parallel training path used here; sparse embeddings failed under the tested reducer and backend.

**Vocabulary, token counts and memory.** Vocabulary size depends on $k$ and on canonicalization: there are $4^6 = 4{,}096$ possible 6-mers (2,080 canonical) and $4^{13}/2 = 33{,}554{,}432$ canonical 13-mers. Exact 13-mers use $c^* = \min(c, \mathrm{rc}(c))$, yielding 33,545,099 observed canonical keys (99.97% of the possible odd-$k$ vocabulary); hashed 13-mers are non-canonical. Stride sets only the token count: a 150 bp read gives 25 non-overlapping or 145 overlapping 6-mers and 138 overlapping 13-mers, and a class token is prepended ahead of the $k$-mer positions. Tokenizer-axis comparisons use 16-layer models across the tested representations; the single-layer 13-mer configurations provide the MetaTransformer-matched comparison and a depth comparison (Table S1). Exact embeddings use SparseAdam without weight decay or clipping; hashed embeddings use dense AdamW with both regularizers. The exact $d{=}64$ embedding table occupies 8 GiB, or 24 GiB including SparseAdam moments, compared with 1 GiB for hashed $d{=}64$ and 2 GiB for hashed $d{=}128$.

#### S2 Dataset manifests (Supplementary Data 1)

The workbook `supplementary_data_datasets.xlsx` lists every reference used in this paper and is also provided as five CSVs. The main-text counts are derived from these sheets:

- **gut_catalogue**: 1,535 reference-genome entries in the training pool, with the recorded species and genus class indices and whether the reference is a named RefSeq assembly (219 of them) or a metagenome-assembled genome resolving only to genus. The sheet is derived directly from the training labels.

- **gut_genera**: the 120 genera and how many reference-genome entries each contains.

- **soil_genera**: the 309 RefSoil genera. The genus index file distributed with those runs holds 315 entries. Seven original names (an empty string and six `Candidatus_NNN` placeholders) do not appear in the labels, but the empty name is represented as `class_0`. Thus only the six placeholder classes are absent.

- **track_a_genomes**: the 119 assemblies simulated for Track A, one per genus at 5,000 reads each, with the three that overlap the training reference flagged. Removing them removes three entire genera, which is why Track A is scored on 580,000 reads over 116 genera rather than 595,000 over 119.

- **track_b_ani_ladder**: 601 candidate genomes with accession, organism name, assembly level, average nucleotide identity (ANI) and alignment fraction to the closest training reference, assigned rung, and the cross-genus leak flag; 560 pass the filters.

Names in the released artifacts do not all match the names used here. The gut test set is `clean_common`, Track A is `newgenome`, and the three Track B rungs are `L1_strain`, `L2_species` and `L2_far`.

#### S3 Data splits and evaluation pools

Reads are simulated with ART (150 bp) from a gut catalog of 1,535 reference-genome entries (120 genera) and a soil catalog of 309 genera. Read identifiers are local to each simulation run and

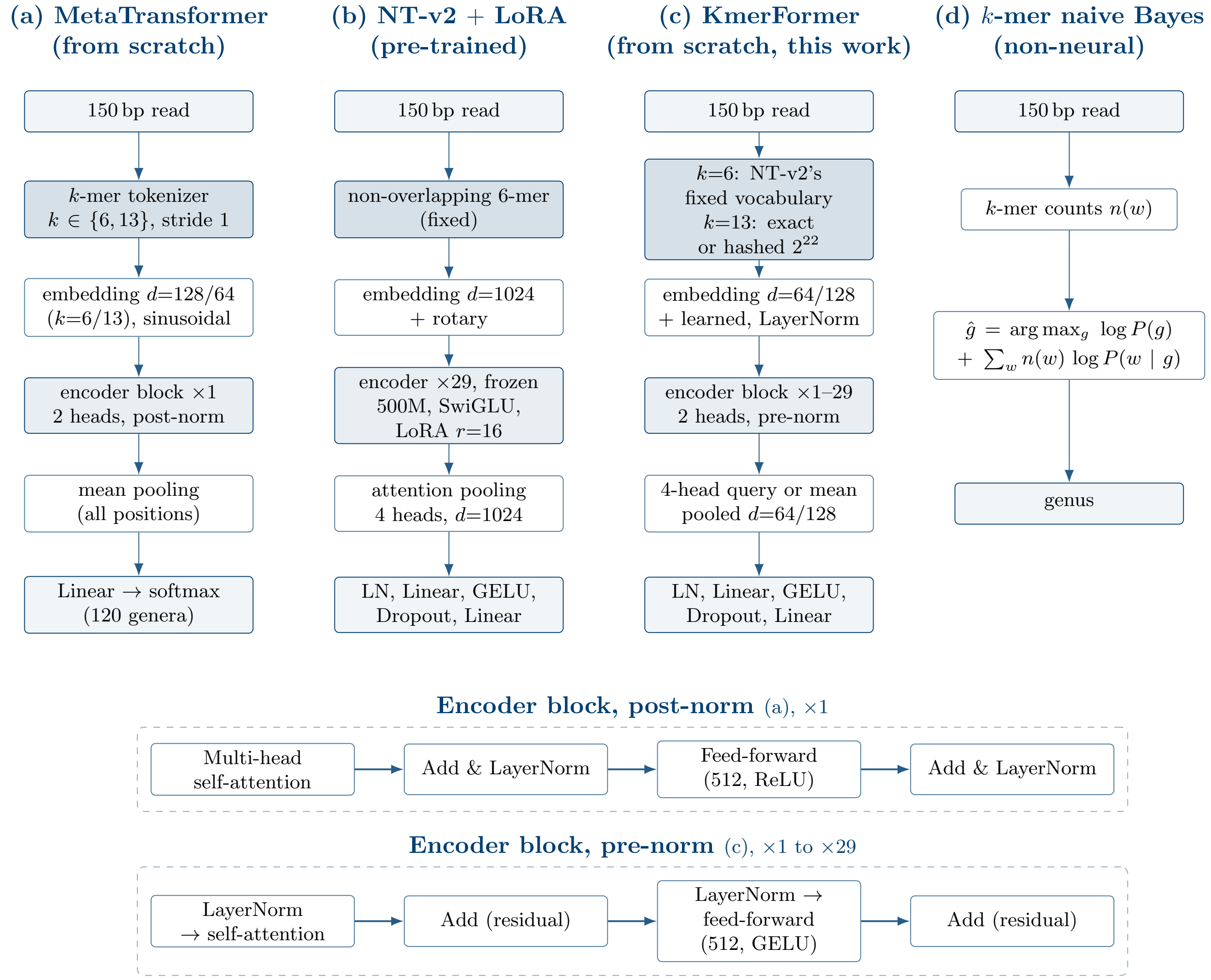


**Figure S1: The four compared classifier families.** All map a 150 bp read to one of 120 genera and differ in tokenizer, in whether the encoder is pre-trained, and in what sits above it. In these experiments, KmerFormer's depth, $k$, stride and vocabulary indexing are varied; MetaTransformer is evaluated with one encoder block and NT-v2 with 29 pre-trained blocks. The encoder block is drawn twice because it is not shared: MetaTransformer places its normalizations after each sublayer and uses ReLU, KmerFormer places them before and uses GELU, and NT-v2 is an ESM-style stack with rotary positions and a gated SwiGLU feed-forward. These differences, together with the classifier depth and the optimization settings, describe the configured differences between (a) and (c) at $k = 13$, where the two share an identical 33,545,099-key vocabulary and identical encoder dimensions (Table S8).

are not unique sequence identifiers. We use a 100,000-read gut test set as the primary read-level evaluation. A separate archived evaluation pool contains 99,742 reads, 258 fewer than the primary pool. The archived NT-v2 exclusion lists contain 174 identifiers for the 50M pool and 258 for the balanced 250M pool; the former is a subset of the latter. Removing their union from the primary FASTA reconstructs the archived FASTA byte for byte, with the same order and labels. This filters identifiers, not identical sequences. The primary and filtered pools contain 98,969 and 98,711 distinct identifiers, respectively; repeated identifiers are preserved as separate read occurrences. Supplementary Data 1 supplies an occurrence-level manifest with original index, identifier, sequence hash, label and inclusion flag, alongside the original exclusion lists. The three NT-v2 scores in the foundation-model comparison of the main text (67.12% at 50M, 67.29% at warm-start 250M, 64.84% on a second 250M run) are scored on that pool so they remain comparable. This is distinct from filtering the 1,345-sequence overlap with the 50M training pool alone, which would leave about 98,652 reads. Recovered per-read NT-v2 outputs reproduce all three scores obtained with reverse-complement test-time augmentation (RC-TTA). Restricting the primary 50M NT-v2 prediction array to the same 99,742 reads instead gives 67.083%, with 1,287 predictions differing from the archived subset evaluation (67.117%). Thus the difference from the primary 67.082% is not explained by membership alone. The two series remain separate.

Sequence identity and identifier reuse give different counts. A complete scan of the 50M-read training FASTA, hashing the sequence strings with 128-bit BLAKE2b and preserving strand orientation, yields 49,640,347 distinct sequence hashes (99.28%) and 359,653 duplicate occurrences, a duplication factor of 1.00725. The counting script and output accompany Supplementary Data 1. Reused identifiers cannot establish exhaustion of sequence space, and the measured data-scaling curves do not by themselves identify its cause.

ART numbers reads per reference genome, so identifiers collide across independent simulation runs without denoting the same read. A reader checking the released manifests will find 174 of the gut test set's identifiers among the 50M training reads; at all 1,110 of their occurrences the sequence differs, so these are collisions of name and not shared reads.

A distinct check, used for the 6-mer series rather than for those NT-v2 scores, is sequence identity with the 50M training pool alone. Of the test set's 99,997 distinct sequences, 1,345 (1.345%) occur among the 50M training reads. The overlapping reads are easier: the $k = 6$ depth series scores 80.4%, 86.0%, 88.4% and 89.7% on them at 1, 8, 16 and 29 layers compared with 53.92%, 65.44%, 67.94% and 69.52% overall. Their aggregate effect is small. Excluding them gives 53.56%, 65.16%, 67.66% and 69.24%, a shift of $-0.36$, $-0.28$, $-0.28$ and $-0.28$ points. The nearly uniform shift preserves the model ordering and the pattern of depth gains in the 6-mer comparison of the main text.

### S4 Training configurations

The gut 16- and 29-layer depth series covers all four labeled-read budgets on the same device. At each budget the paired configurations differ only in depth and output directory. Relative to sixteen layers, twenty-nine layers change accuracy by $-0.32$, $-0.16$, $+0.08$ and $+1.58$ points at 0.5M, 1M, 5M and 50M reads. Repeated training runs are reported in Section S15. MetaTransformer uses forward-only inference; KmerFormer and NT-v2 use RC-TTA (Section S7).

**Table S1: Key training settings for the two families trained here.** KmerFormer = the from-scratch $k$-mer transformer of this work; NT-v2 = pre-trained backbone adapted with LoRA. MetaTransformer's own settings are its authors' and are listed separately in Table S8.

| Setting | KmerFormer | NT-v2 + LoRA |
| --- | --- | --- |
| Tokenizer | $k \in \{6, 13\}$, stride $1/k$;<br>13-mer exact or hashed ($2^{22}$ buckets) | non-overlap 6-mer (fixed) |
| Backbone | from scratch, 1/8/16/29 blocks | frozen 29-layer, 500M pre-trained |
| Attention heads | 2 | backbone native; head 4 |
| Feed-forward width | 512 | backbone native |
| Adaptation | full training | LoRA $r$=16, $\alpha$=32 (q/k/v) |
| Pooling / head | attention pool (4 heads) or mean;<br>head width 512, then<br>LN, Linear, GELU, Dropout, Linear | attention pool (4 heads);<br>head width 512, then<br>LN, Linear, GELU, Dropout, Linear |
| Embedding dim | 128 (6-mer configurations); 64 (13-mer exact);<br>64/128 (13-mer hashed) | backbone native |
| Batch size | configuration-specific | 32–384 per GPU |
| Optimizer | AdamW / SparseAdam | AdamW |
| Precision | fp16/amp | fp16 |
| Epochs | early-stopped | 6–30, run-specific |
| Inference | RC-TTA Top-1 | RC-TTA Top-1 |

##### NT-v2 continuation protocols

For the archived 99,742-read series (Section S3), the 50M run continues from a 5M checkpoint, trains to 30 epochs and selects epoch 30. The warm-start 250M run loads the 50M checkpoint and resets the optimizer, schedule and epoch counter; the separate 250M run initializes new adapters and classifier weights. The separate and warm-start runs select epochs 24 and 14 after completing 25 and 15 configured epochs, respectively, by validation accuracy. Their head/adapter learning rates are $3 \times 10^{-4}/2 \times 10^{-5}$ and $3 \times 10^{-5}/2 \times 10^{-6}$, warmup ratios 0.03/0.05 and patience 5/3. Both use 64 H200 GPUs, batch 128 per GPU and a 2% validation split. The 50M run uses batch 256, a 10% validation split and learning rates $5 \times 10^{-4}/3 \times 10^{-5}$. These are comparisons of training recipes and histories as well as labeled-read budgets.

#### S5 Matched-scale backbone screen (DNABERT-1/2)

We compared three pre-trained genomic foundation models at a matched 5M-read budget (Table S2). Each backbone is scored from its stored predictions on a 500,000-read internal validation split, which is distinct from the gut test set used elsewhere. DNABERT-1 uses overlapping 6-mers, DNABERT-2 byte-pair encoding and NT-v2 non-overlapping 6-mers. NT-v2 leads this screen and was selected for the subsequent comparisons. Tokenizer, backbone and pre-training corpus vary together, so the screen compares adaptation pipelines. NT-v2 was pre-trained on 850 genomes, including 667 bacterial genomes, whereas DNABERT-1 was pre-trained on the human genome; a separate corpus effect is not estimated. Exploratory runs also adapted the prokaryote-pre-trained GENERanno backbone, and DNABERT-1 and DNABERT-2 were trained at 50M reads without final evaluations; none of these runs enters the screen.

**Table S2: Matched 5M-read backbone screen.** Genus Top-1 accuracy (%) on a 500,000-read internal validation split, from each backbone's stored predictions, with RC-TTA where applicable.

| Model | Tokenizer | 5M |
| --- | --- | ---: |
| NT-v2 | non-overlap 6-mer | 63.1 |
| DNABERT-1 | overlap 6-mer | 61.8 |
| DNABERT-2 | BPE | 58.9 |

#### S6 Abundance versus detection on simulated data

Fourteen configurations are scored from stored predictions: eight KmerFormer, one NT-v2, three MetaTransformer and two Kraken 2 index builds, one row each in Table S3. Abundance is evaluated on 100 disjoint partitions of 1,000 reads from the gut test set; genus detection uses 200 resampled communities of 1,000 reads from 60 randomly selected genera, with seed 42 for both analyses. Detection pools genus–community pairs using genus read fraction as the score; ROC points are formed only after complete groups of tied scores, including the origin, and AUC is the trapezoidal area over those points. Sensitivity is reported at exactly 95% and 99% specificity, interpolated linearly between the two adjacent realizable ROC points, which is equivalent to choosing at random between their two thresholds (Fawcett, *Pattern Recognit. Lett.* 2006, doi:10.1016/j.patrec.2005.10.010). The earlier rule, the highest sensitivity among realizable thresholds with specificity at least 95%, is listed in Table S3 with the specificity its threshold reaches; because the scores are read counts, that specificity differs between configurations. In 8.96% of present genus–community pairs the community contains no read of the present genus, so detection from reads is capped at 91.04% sensitivity. Between the one-read threshold and calling every genus, interpolation amounts to calling genera without reads at random and can exceed this cap, which is why sensitivity at 99% specificity is also reported.

Every read stays in the denominator of the abundance vectors, so a read that Kraken 2 declines counts as missing mass: it counts toward no genus, whereas a misassigned read counts toward another genus. A declined read is incorrect for read accuracy and adds no score for detection. Table S3 also gives coverage, accuracy on classified reads and a conditional Bray–Curtis dissimilarity with the predicted vector renormalized over classified reads. The raw value keeps the all-read denominator also used for the species-rung community later in this section. Its panel B keeps the same communities and removes from each, for every method, the 935 reads that genus-aware Kraken 2 declines; 99,065 reads remain, a detection community keeps 990.4 reads on average (981–997), and counts are divided by the reads left. Kraken 2 selects this subset, and 476 of the 845 errors of the 250M exact 13-mer configuration fall on the reads it declines, so panel B favors the learned configurations, whereas panel A favors Kraken 2.

On the gut test set, KmerFormer's exact 13-mer configuration at 250M reads reaches $r = 0.9999$, Bray–Curtis 0.0061 and 88.60% sensitivity at exactly 95% specificity; raw Kraken 2 on the genus-aware 1,535-genome index leads with a higher unrounded correlation ($r = 0.9999$), lower raw Bray–Curtis (0.0047) and higher sensitivity (91.44%), without re-estimation (Fig. S2). Renormalized over the reads it classifies, Kraken 2's Bray–Curtis is 0.0065, against 0.0061 for KmerFormer. At $k = 6$, KmerFormer reaches 19.4% sensitivity, compared with 17.2% for NT-v2 and 9.3% for MetaTransformer (earlier rule 19.2%, 16.3% and 9.2%); all learned configurations retain abundance correlation $r \geq 0.978$.

Read-level Top-1 across these configurations spans 48.92–99.16%, a 50.24-point spread between

MetaTransformer 6-mer at 50M reads and exact 13-mer KmerFormer at 250M reads, which also mixes labeled-data budgets. How much abundance correlation compresses that spread depends on composition: ten log-normal communities resampled from the same 100,000-read prediction pool give mean Pearson $r$ of 0.157 for MetaTransformer 6-mer, 0.417 for NT-v2 and 0.984 for MetaTransformer 13-mer, with Bray–Curtis dissimilarities 0.721, 0.540 and 0.112 (Supplementary Data 1). These are composition-shift evaluations of one read pool, not ten independent sequencing replicates.

The direct 13-mer comparison of the main text holds for every metric at both budgets. At 250M reads the sensitivity margin is 5.53 points (paired bootstrap 95% interval over the 200 communities, 4.54–6.72; community sampling only). Under the earlier realizable-threshold rule the two configurations were level at 77.49% and 77.47%, but at 98.42% and 97.56% specificity; the interpolated definition was adopted after these results had been seen, so both are reported. On the reads Kraken 2 classifies the margin is 2.76 points (91.02% versus 88.26%). At 250M reads, KmerFormer reaches 99.16% read accuracy, $r = 0.9999$, AUC 0.945 and 88.60% sensitivity versus MetaTransformer's 98.68%, 0.9998, 0.940 and 83.07%. At 50M, the corresponding values are 91.15%, 0.9981, 0.864 and 50.30% versus 87.46%, 0.9976, 0.837 and 42.91%. KmerFormer's 250M configuration also has the highest read accuracy of the 14 configurations scored, 99.16% versus Kraken 2's 99.06%. The unrounded scores are 99.155% and 99.062%, a 0.093-point gap for these archived predictions. The available repeats do not estimate training variance at 250M. KmerFormer reaches 88.60% sensitivity, while Kraken 2 retains the detection lead at 91.44%, a 2.84-point difference (1.53–3.89); under the earlier rule Kraken 2 reaches 90.99% at 99.94% specificity. At 99% specificity the two reach 91.08% and 71.01%, a 20.07-point difference (18.41–21.57). The lead comes mainly from specificity: with the same one-read threshold, sensitivity is 90.99% for Kraken 2 and 90.88% for KmerFormer, whereas specificity is 99.94% and 94.30%. Kraken 2's 95% value exceeds the 91.04% cap because its interpolated point lies beyond the one-read threshold. On the reads Kraken 2 classifies (Table S3, panel B), the 95% values are 91.44% and 91.02%, a 0.42-point difference (0.34–0.49), and the 99% values are 91.08% and 78.78%, a 12.30-point difference (11.15–13.27).

Three further analyses leave Kraken 2's detection lead in place (Table S3). Removing Kraken 2's declined reads from the pool and redrawing the communities (panel C) changes the samples, and only 99 partitions of 1,000 reads fit; the earlier rule is unstable under this redraw. Treating declined reads as a 121st unclassified bin (panel D), so that a declined read costs as much as a misassigned one, changes only Kraken 2's abundance values; its Bray–Curtis then exceeds that of the 250M exact 13-mer configuration, and detection is unchanged. Finally, KmerFormer can decline reads too (panel E): a read is declined when its temperature-scaled maximum softmax probability falls below a threshold fixed on a validation split at 99.065% target coverage, Kraken 2's coverage on this test set. On the test set 919 reads are declined (coverage 99.081%), accuracy on classified reads is 99.507%, and sensitivity is 90.81% at 95% specificity and 78.41% at 99%, against Kraken 2's 91.44% and 91.08%, differences of 0.63 (0.51–0.74) and 12.67 (11.88–13.47) points. The uncertainty estimate is described in Section S19, which also evaluates the same threshold on the ANI ladder and a novel-genus pool.

Both Kraken 2 builds are drawn because the pair isolates the effect of index construction. The species-only build reaches nearly identical detection: 91.36% versus 91.44%, with AUCs 0.954 and 0.955, respectively. Its abundance correlation is $r = 0.831$ instead of 0.9999. Reads ambiguous between two species of one genus are assigned to the root, affecting how much mass is counted without changing whether the genus is detected. This produces the same 19.09-point index defect that Fig. S5 shows for accuracy. Bracken is unnecessary for abundance on this pool and is omitted because its whole-report re-estimation has no per-read score under this protocol.

**Table S3: Declined reads and fixed specificity on the gut test set.** Fourteen configurations rescored from stored predictions with the communities above. KF = KmerFormer, MT = MetaTransformer; L is depth and M million training reads. Read Top-1, coverage and classified accuracy are percentages; classified accuracy uses classified reads only. BC = Bray–Curtis; BC cond. renormalizes the predicted vector over classified reads. Sens. 95% and 99% are sensitivities (%) at exactly that specificity, interpolated between adjacent realizable ROC points; the last column is the earlier rule with the specificity its threshold reaches. Present genera without a read cap sensitivity from reads at 91.04% in panel A and 90.99% in panel B. (A) All reads. (B) The same communities without the reads genus-aware Kraken 2 declines. (C) Those reads removed from the pool and the seed-42 communities redrawn; 99 partitions fit. (D) Declined reads as a 121st unclassified bin; read values are unchanged and detection equals panel A. (E) The 250M exact 13-mer configuration declines reads below a temperature-scaled maximum-softmax threshold fixed on a validation split; Kraken 2 is repeated for reference. The 6-mer KF row scores the float16 probability-averaged predictions (69.527%).

| Configuration | Read Top-1 | Coverage | Classified accuracy | $r$ | BC | BC cond. | AUC | Sens. 95% | Sens. 99% | Earlier rule: sens. (spec.) |
|---|---|---|---|---|---|---|---|---|---|---|
| *A. All 100,000 reads* | | | | | | | | | | |
| KF exact 13-mer, 1L, 250M | 99.155 | 100.000 | 99.155 | 0.9999 | 0.0061 | 0.0061 | 0.945 | 88.60 | 71.01 | 77.49 (98.42) |
| Kraken 2, genus-aware | 99.062 | 99.065 | 99.997 | 0.9999 | 0.0047 | 0.0065 | 0.955 | 91.44 | 91.08 | 90.99 (99.94) |
| MT 13-mer, 250M | 98.683 | 100.000 | 98.683 | 0.9998 | 0.0090 | 0.0090 | 0.940 | 83.07 | 66.14 | 77.47 (97.56) |
| KF exact 13-mer, 1L, 50M | 91.152 | 100.000 | 91.152 | 0.9981 | 0.0429 | 0.0429 | 0.864 | 50.30 | 21.39 | 46.19 (95.68) |
| MT 13-mer, 50M | 87.458 | 100.000 | 87.458 | 0.9976 | 0.0535 | 0.0535 | 0.837 | 42.91 | 17.93 | 41.49 (95.33) |
| KF hashed 13-mer, 1L/$d$=128, 50M | 86.805 | 100.000 | 86.805 | 0.9949 | 0.0637 | 0.0637 | 0.845 | 40.67 | 10.31 | 39.68 (95.18) |
| KF exact 13-mer, 16L, 50M | 85.629 | 100.000 | 85.629 | 0.9978 | 0.0560 | 0.0560 | 0.815 | 40.82 | 18.43 | 37.30 (95.79) |
| KF hashed 13-mer, 16L/$d$=128, 50M | 83.833 | 100.000 | 83.833 | 0.9949 | 0.0722 | 0.0722 | 0.805 | 35.46 | 10.78 | 35.05 (95.11) |
| Kraken 2, species-only | 79.968 | 79.994 | 99.967 | 0.8311 | 0.1114 | 0.1518 | 0.954 | 91.36 | 90.99 | 90.93 (99.75) |
| KF hashed 13-mer, 16L/$d$=64, 50M | 79.257 | 100.000 | 79.257 | 0.9881 | 0.0988 | 0.0988 | 0.766 | 28.65 | 7.37 | 27.98 (95.13) |
| KF 6-mer, 29L, 50M | 69.527 | 100.000 | 69.527 | 0.9920 | 0.1069 | 0.1069 | 0.692 | 19.44 | 5.98 | 19.18 (95.08) |
| NT-v2 6-mer, LoRA, 50M | 67.082 | 100.000 | 67.082 | 0.9894 | 0.1270 | 0.1270 | 0.671 | 17.15 | 4.75 | 16.31 (95.23) |
| KF overlapping 6-mer, 50M | 62.753 | 100.000 | 62.753 | 0.9873 | 0.1268 | 0.1268 | 0.640 | 15.64 | 4.48 | 15.45 (95.09) |
| MT 6-mer, 50M | 48.920 | 100.000 | 48.920 | 0.9778 | 0.1949 | 0.1949 | 0.569 | 9.28 | 2.51 | 9.23 (95.03) |
| *B. The 99,065 reads genus-aware Kraken 2 classifies, same samples* | | | | | | | | | | |
| KF exact 13-mer, 1L, 250M | 99.628 | 100.000 | 99.628 | 0.9999 | 0.0031 | 0.0031 | 0.950 | 91.02 | 78.78 | 90.82 (97.20) |
| Kraken 2, genus-aware | 99.997 | 100.000 | 99.997 | 1.0000 | 0.0000 | 0.0000 | 0.955 | 91.44 | 91.08 | 90.99 (99.94) |
| MT 13-mer, 250M | 99.184 | 100.000 | 99.184 | 0.9999 | 0.0064 | 0.0064 | 0.945 | 88.26 | 72.46 | 87.93 (95.11) |
| KF exact 13-mer, 1L, 50M | 91.530 | 100.000 | 91.530 | 0.9982 | 0.0422 | 0.0422 | 0.866 | 51.55 | 22.27 | 51.13 (95.08) |
| MT 13-mer, 50M | 87.870 | 100.000 | 87.870 | 0.9977 | 0.0528 | 0.0528 | 0.838 | 43.17 | 18.22 | 43.17 (95.00) |
| KF hashed 13-mer, 1L/$d$=128, 50M | 87.172 | 100.000 | 87.172 | 0.9950 | 0.0629 | 0.0629 | 0.846 | 41.03 | 10.70 | 40.82 (95.03) |
| KF exact 13-mer, 16L, 50M | 85.998 | 100.000 | 85.998 | 0.9978 | 0.0556 | 0.0556 | 0.816 | 41.22 | 19.03 | 41.18 (95.03) |
| KF hashed 13-mer, 16L/$d$=128, 50M | 84.183 | 100.000 | 84.183 | 0.9950 | 0.0717 | 0.0717 | 0.807 | 35.64 | 11.03 | 35.61 (95.01) |
| Kraken 2, species-only | 80.723 | 80.749 | 99.967 | 0.8290 | 0.1068 | 0.1521 | 0.954 | 91.36 | 90.99 | 90.93 (99.75) |
| KF hashed 13-mer, 16L/$d$=64, 50M | 79.574 | 100.000 | 79.574 | 0.9882 | 0.0982 | 0.0982 | 0.767 | 28.96 | 7.53 | 28.93 (95.01) |
| KF 6-mer, 29L, 50M | 69.919 | 100.000 | 69.919 | 0.9923 | 0.1060 | 0.1060 | 0.693 | 19.85 | 6.14 | 19.82 (95.01) |
| NT-v2 6-mer, LoRA, 50M | 67.457 | 100.000 | 67.457 | 0.9898 | 0.1263 | 0.1263 | 0.671 | 17.35 | 4.82 | 17.35 (95.00) |
| KF overlapping 6-mer, 50M | 63.109 | 100.000 | 63.109 | 0.9878 | 0.1261 | 0.1261 | 0.640 | 15.82 | 4.48 | 15.74 (95.03) |
| MT 6-mer, 50M | 49.176 | 100.000 | 49.176 | 0.9783 | 0.1942 | 0.1942 | 0.570 | 9.35 | 2.48 | 9.33 (95.01) |
| *C. Kraken 2’s 935 declined reads removed from the pool, samples redrawn* | | | | | | | | | | |
| KF exact 13-mer, 1L, 250M | 99.628 | 100.000 | 99.628 | 1.0000 | 0.0030 | 0.0030 | 0.949 | 90.74 | 79.71 | 90.52 (97.32) |
| MT 13-mer, 250M | 99.184 | 100.000 | 99.184 | 0.9999 | 0.0063 | 0.0063 | 0.944 | 89.08 | 75.94 | 76.91 (98.93) |
| Kraken 2, genus-aware | 99.997 | 100.000 | 99.997 | 1.0000 | 0.0000 | 0.0000 | 0.953 | 91.13 | 90.76 | 90.67 (99.97) |
| Kraken 2, species-only | 80.723 | 80.749 | 99.967 | 0.8289 | 0.1067 | 0.1522 | 0.953 | 91.08 | 90.71 | 90.63 (99.78) |
| KF exact 13-mer, 1L, 50M | 91.530 | 100.000 | 91.530 | 0.9982 | 0.0424 | 0.0424 | 0.869 | 52.53 | 22.12 | 46.59 (95.96) |
| KF 6-mer, 29L, 50M | 69.919 | 100.000 | 69.919 | 0.9924 | 0.1060 | 0.1060 | 0.691 | 19.97 | 6.55 | 18.89 (95.33) |
| *D. Declined reads as a 121st unclassified bin (abundance only)* | | | | | | | | | | |
| KF exact 13-mer, 1L, 250M | 99.155 | 100.000 | 99.155 | 0.9999 | 0.0061 | – | – | – | – | – |
| MT 13-mer, 250M | 98.683 | 100.000 | 98.683 | 0.9998 | 0.0090 | – | – | – | – | – |
| Kraken 2, genus-aware | 99.062 | 99.065 | 99.997 | 0.9993 | 0.0094 | – | – | – | – | – |
| Kraken 2, species-only | 79.968 | 79.994 | 99.967 | 0.5086 | 0.2002 | – | – | – | – | – |
| KF exact 13-mer, 1L, 50M | 91.152 | 100.000 | 91.152 | 0.9981 | 0.0429 | – | – | – | – | – |
| KF 6-mer, 29L, 50M | 69.527 | 100.000 | 69.527 | 0.9920 | 0.1069 | – | – | – | – | – |
| *E. KF exact 13-mer, 1L, 250M also declines reads; all reads* | | | | | | | | | | |
| KF exact 13-mer, 1L, 250M | 98.593 | 99.081 | 99.507 | 0.9999 | 0.0074 | 0.0097 | 0.948 | 90.81 | 78.41 | 90.68 (96.38) |
| Kraken 2, genus-aware | 99.062 | 99.065 | 99.997 | 0.9999 | 0.0047 | 0.0065 | 0.955 | 91.44 | 91.08 | 90.99 (99.94) |

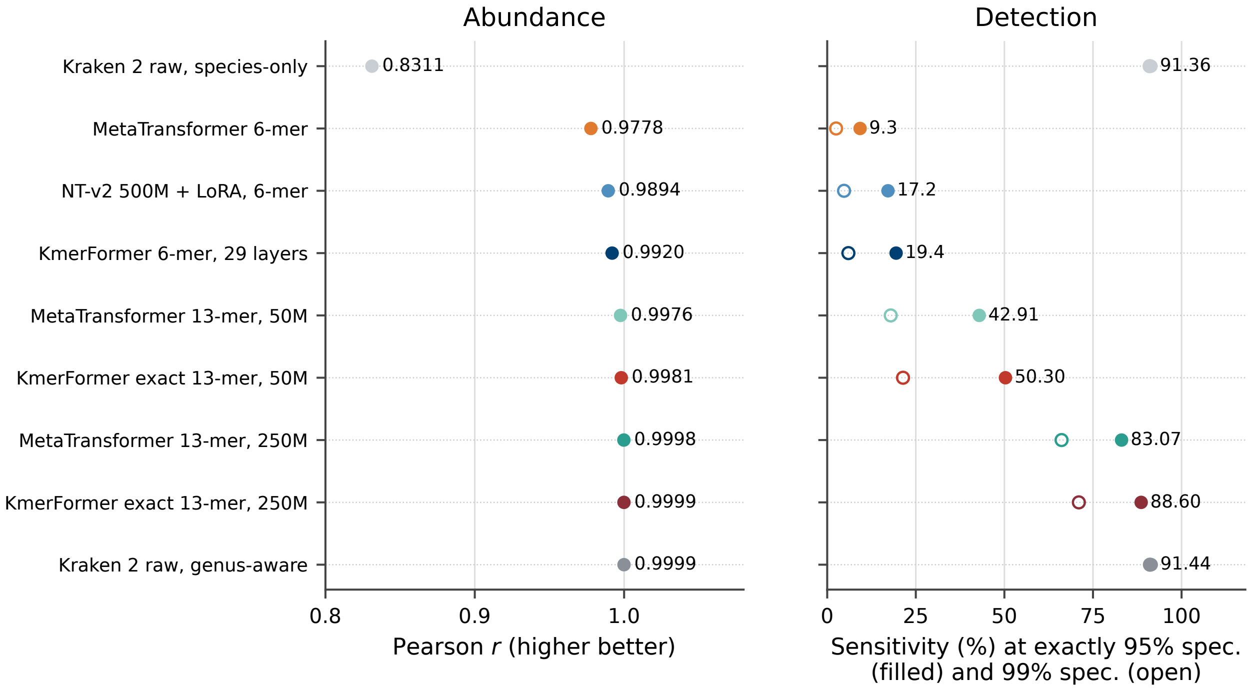


**Figure S2: Abundance versus detection on the gut test set.** Abundance fidelity (Pearson $r$) versus genus detection (sensitivity at exactly 95% specificity, filled, and 99%, open; interpolated between adjacent realizable points of the tie-grouped ROC curve) on the gut test set, nine configurations rescored in one run from stored predictions, all reads scored. Kraken 2 appears twice, on the genus-aware index the paper uses and on the species-only build: the two are nearly identical on detection and differ by 0.17 in $r$, so the species-only deficit is a missing-mass artifact of the index rather than a property of the method. Correctly indexed, Kraken 2 leads on both axes. The 250M exact 13-mer KmerFormer configuration trails it by 2.84 points at 95% specificity (88.60% versus 91.44%) and by 20.07 points at 99% (71.01% versus 91.08%); earlier-rule values are in Table S3. Bracken is not shown because it re-estimates from the whole report and cannot be restricted per read under this protocol.

##### Abundance over the complete classifier label space

The 129,997-read species-rung log-normal community uses species-pool predictions matched by unique read ID. All fractions use the total read count as denominator. Full-120 Bray–Curtis includes absent catalog genera without renormalizing assigned mass. Correlation uses the 57 expected-present genera; recall applies a 1% threshold to both expected and predicted fractions. This thresholded evaluation differs from the AUROC protocol above for the gut test set. Bracken's estimated abundance allocations support the aggregate threshold calculation. Of the 33 genera above the threshold, the 29-layer 6-mer KmerFormer recovers 22, raw Kraken 2 recovers 18 and Bracken recovers 23, with 10, 0 and 3 false positives, respectively (Table S4).

Supplementary Data 1 also supplies full-label metrics for the real mocks, including unassigned and out-of-catalog input mass. Full-120 error covers catalog labels, rather than the entire out-of-catalog community.

**Table S4: Species-rung log-normal abundance.** Absent mass, unassigned mass and recall are percentages. Recall uses a fixed 1% abundance threshold. KF denotes KmerFormer and MT MetaTransformer. Lower Bray–Curtis (BC) is better.

| Method | $r$ | BC (120) | Absent | Unassigned | Recall |
|---|---:|---:|---:|---:|---:|
| KF 6-mer, 29 layers | 0.522 | 0.390 | 23.8 | 0.0 | 66.7 |
| NT-v2 + LoRA | 0.448 | 0.424 | 25.1 | 0.0 | 57.6 |
| MT 6-mer | 0.132 | 0.601 | 32.9 | 0.0 | 42.4 |
| MT 13-mer 50M | 0.449 | 0.448 | 29.3 | 0.0 | 48.5 |
| MT 13-mer 250M | 0.463 | 0.436 | 26.7 | 0.0 | 48.5 |
| KF exact, 1 layer, 50M | 0.385 | 0.478 | 31.4 | 0.0 | 48.5 |
| KF exact, 1 layer, 250M | 0.414 | 0.470 | 30.9 | 0.0 | 48.5 |
| Kraken 2 raw | 0.814 | 0.351 | 1.1 | 50.1 | 54.5 |
| Kraken 2 + Bracken | 0.818 | 0.204 | 0.7 | 0.2 | 69.7 |

#### S7 Reverse-complement test-time augmentation

Combining predictions for a read and its reverse complement has different effects across tokenizers (Fig. S3). The pre-trained configurations shown gain 0.58–1.54 points, and the four non-overlapping 6-mer KmerFormer depths gain 0.02–0.21. The exact canonical 13-mer configuration at sixteen layers changes from 85.620% to 85.629%, a 0.009-point gain. The hashed 13-mer configurations instead gain 6.711 points at sixteen layers and $d=128$ (77.122% to 83.833%), 6.946 at sixteen layers and $d=64$ (72.311% to 79.257%), and 5.437 at one layer and $d=128$ (81.368% to 86.805%). These forward-only and RC-TTA accuracies come from the paired evaluation records of each checkpoint. The hashed results rule out attributing RC-TTA sensitivity to pre-training alone; hashing and canonicalization are not separately controlled here. Main-text KmerFormer and NT-v2 accuracies use RC-TTA, whereas MetaTransformer's are forward-only. The KmerFormer evaluator averages logits before softmax, using float32 weights and CUDA bfloat16 autocast for the primary protocol. The recovered NT-v2 evaluator uses float16 autocast and averages softmax probabilities. Re-evaluation of the exact one-layer mean-pooling checkpoints on the verified 100,000-read FASTA reproduces 91.152% at 50M and 99.155% at 250M, compared with forward-only 91.144% and 99.160%. MetaTransformer, scored forward-only, reaches 87.458% at 50M. Removing reverse-complement augmentation during training changes the 16-layer, 5M-read 6-mer KmerFormer configuration by 0.13 points. Sequence manifests and precision/aggregation diagnostics accompany Supplementary Data 1.

Because the input is strand-symmetric, we also asked whether reverse complement matters during *training*, which is a different mechanism. Ablating RC augmentation from KmerFormer (6-mer, 16 layers, 5M reads, identical in every other respect) changes genus Top-1 on the gut test set from 54.11% to 53.98% with RC-TTA and from 53.98% to 53.80% forward-only; balanced accuracy is unchanged at 23.2%, and macro F1 is marginally *higher* without it (0.2690 versus 0.2685). This is a small training-time effect for the tested 6-mer configuration; it does not establish the effect of removing augmentation from the hashed 13-mer configurations.

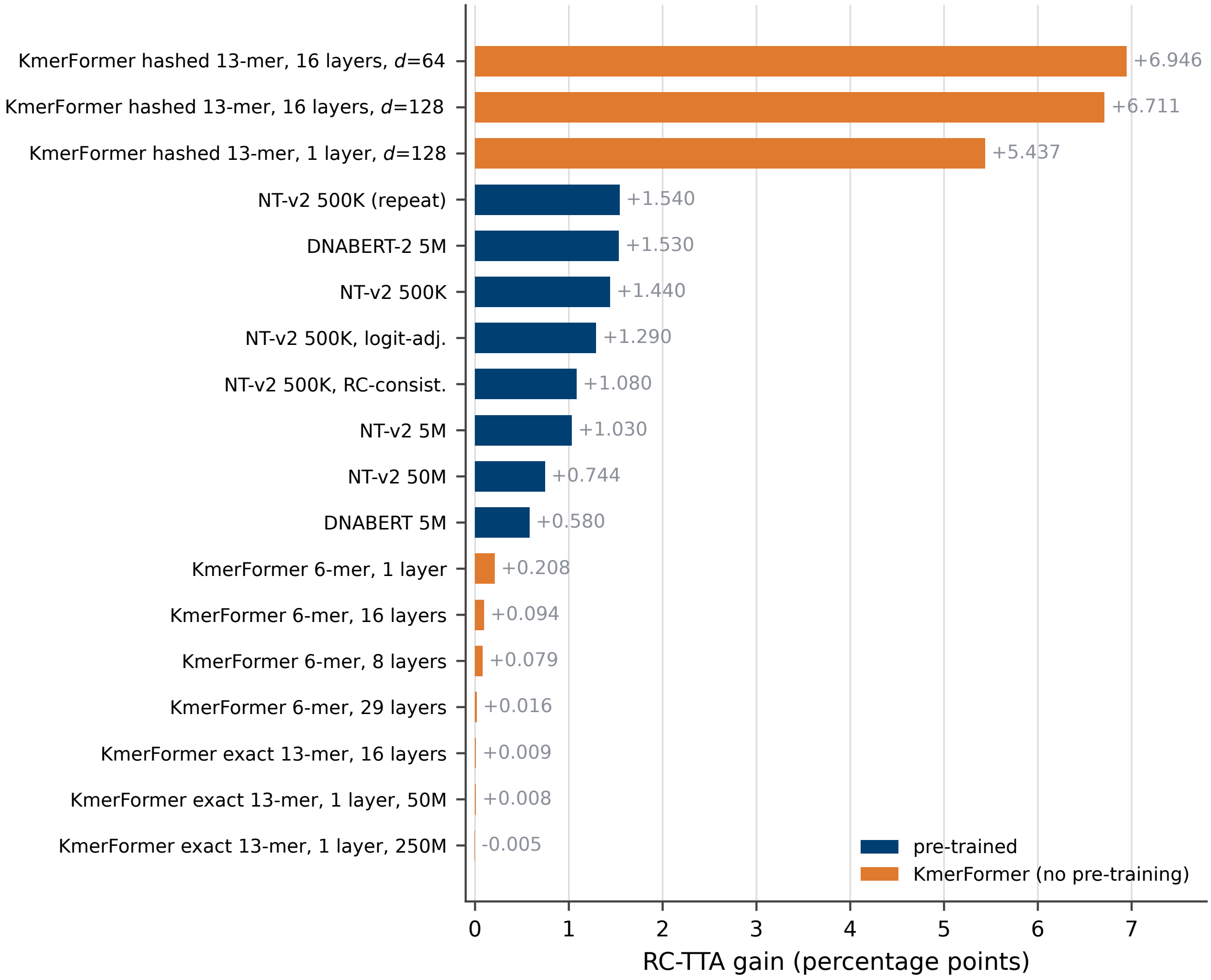


**Figure S3: RC-TTA gain (percentage points) by setting, sorted.** The three hashed 13-mer configurations gain 5.44–6.95 points, exceeding the gains of both the pre-trained models and the non-overlapping 6-mer configurations. The exact canonical 13-mer rows include the sixteen-layer configuration and the two one-layer mean-pooling checkpoints. Gains are differences between each checkpoint's stored forward-only and RC-TTA accuracies on the gut test set.

### S8 Evaluation-pool composition and the corrected Kraken 2 index

This section gives two figures referred to from Methods. Figure S4 shows the composition of each out-of-genome track by ANI to the reference; Figure S5 shows the gut test set with the matched index built both ways, and the 19.09-point difference between the two builds is the reason the genus-aware build is used throughout. Accuracy on classified reads is 99.967% for the species-only build and 99.997% for the genus-aware build, so the difference comes almost entirely from the reads the species-only build declines (20.006% versus 0.935%).

The main text gives Track B's composition only as a total. Of 601 candidate assemblies, 37 are dropped as duplicates and 332 have no reliable hit to a same-genus reference genome; four of those carry cross-genus ambiguity and are dropped too. The 560 retained genomes comprise 93 from the same species as a reference genome, 139 from a different species of a represented genus and 328 with no reliable same-genus hit. No kept genome has a reported ANI above 99.9%. Rungs are assigned from the best reliable same-genus skani hit, whereas this overlap audit uses the best reported hit to any reference genome.

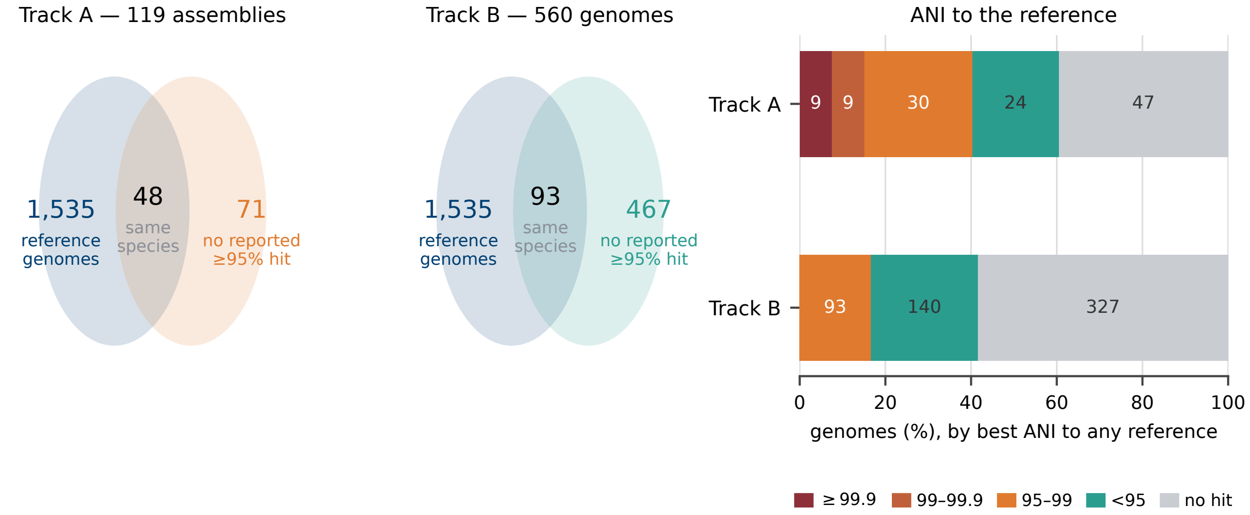


**Figure S4: Species-level overlap between the reference and the two out-of-genome tracks.** Overlap is an ANI of at least 95% to some reference genome, since the two sides carry incompatible identifiers. The gut test set is not shown: it is held-out reads from the reference genomes themselves. The right panel resolves an ambiguity in the left two: Track A's shared lobe contains nine genomes at 99.9% ANI or above, whereas Track B contains none. The bars use the best reported ANI to *any* reference genus. One retained far-rung genome has an 89.89% hit to a different genus, giving 327 any-genus no-hit genomes here versus 328 same-genus no-hit genomes in the ladder.

### S9 Track A: out-of-genome accuracy, by depth and by 13-mer configuration

Track A is the second out-of-genome pool: 580,000 reads over 116 genera, 5,000 per genus, so micro and balanced accuracy coincide. It guarantees only unseen *assemblies* and mixes strains of seen species with novel species under one number, where the main text's Track B separates those levels of divergence by construction. Both are reported without averaging because they contain different genome sets. This section presents Track A's counterpart to the out-of-genome experiments of the

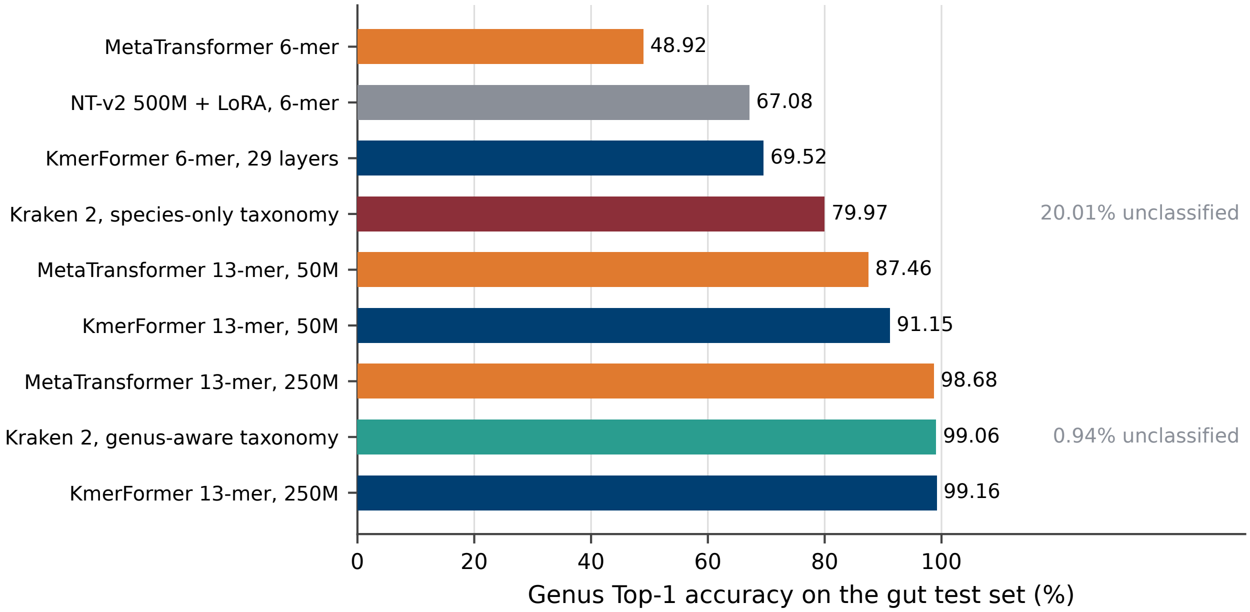


**Figure S5: The gut test set, with both Kraken 2 databases.** The two Kraken 2 rows are the same 1,535-genome library indexed twice: once with species attached directly to the root, once with 120 genus nodes between them. Database construction is the sole difference, and the correction is 19.09 points. The learned configurations provide scale rather than an additional comparison.

main text. Its two series are separated from the corresponding results on the gut test set because the scales differ by a factor of three.

#### Depth, and the reversal at $k = 13$

The $k = 6$ depth series rises *monotonically* on Track A: 15.22%, 25.17%, 27.46% and 28.90% at 1, 8, 16 and 29 layers (Fig. S6), so depth continues to improve out-of-genome accuracy after the in-distribution gains have diminished. Among all models trained on 50M reads the 29-layer KmerFormer is the best out-of-genome classifier we measured, ahead of MetaTransformer’s 13-mer model (27.05%) and NT-v2 (25.81%).

The 13-mer configurations show the opposite depth trend, within a narrower range. The single-layer exact configuration reaches 27.44% with mean pooling and 26.12% with attention pooling. The remaining configurations are lower: exact 16 layers 23.14%, hashed $d$=128 one layer 23.37%, hashed $d$=128 16 layers 21.23% and hashed $d$=64 18.81%. With attention pooling matched, one layer leads sixteen by 2.98 points for the exact configurations; the 4.30-point gap between the primary single-layer configuration and the 16-layer exact configuration also includes mean pooling. The hashed $d$=128 gap is 2.14 points (Fig. S7). This pool is where that reversal is clearest: on Track B’s far rung the exact configurations separate by 1.61 points and the two hashed configurations overlap. The pooling ablation is also stronger here: mean pooling adds 1.32 points on Track A compared with 0.41 on the gut test set, so it leads attention pooling on both evaluations.

The 3.69-point advantage in the direct 13-mer comparison of the main text narrows on Track A to 27.44% versus MetaTransformer’s 27.05%. At the 250M budget, the ordering reverses: 31.92% for KmerFormer versus 32.67% for MetaTransformer. Both gaps are small relative to the margin on the gut test set.

##### Effect of the near-identical genomes

Six Track A genomes sit at 99.9% ANI or above to a reference genome without being among the three the protocol excludes by name (Section S8). Removing them tests the contribution of near-identical genomes. Their removal lowers the exact 13-mer configuration by 1.13 points at 50M (27.44% → 26.31%) and by 1.75 at 250M (31.92% → 30.17%), while the 29-layer 6-mer model remains at 28.90% → 28.90%. On the strict pool, our 6-mer model leads every 13-mer configuration trained from the same 50M-read source pool by more than two points. The 250M 13-mer's lead over it falls from 3.02 points to 1.27.

Of the 119 assemblies Track A simulates, one per genus, 48 are the same species as a reference genome and 71 have no reported hit at or above 95% ANI; nine sit at or above 99.9%, the same genome under another accession, of which the protocol excludes three by name (`GCF_000010185`, `GCF_000158275`, `GCF_000312005`). The six that remain contribute 30,000 reads, on which the exact 13-mer configuration scores 48.06%, compared with 26.31% on the rest of the pool. The 29-layer 6-mer model scores 28.98% versus 28.90%. These contrasts explain the different effect of removing the six genomes. Track A is reported both as the protocol defines it and with those six removed.

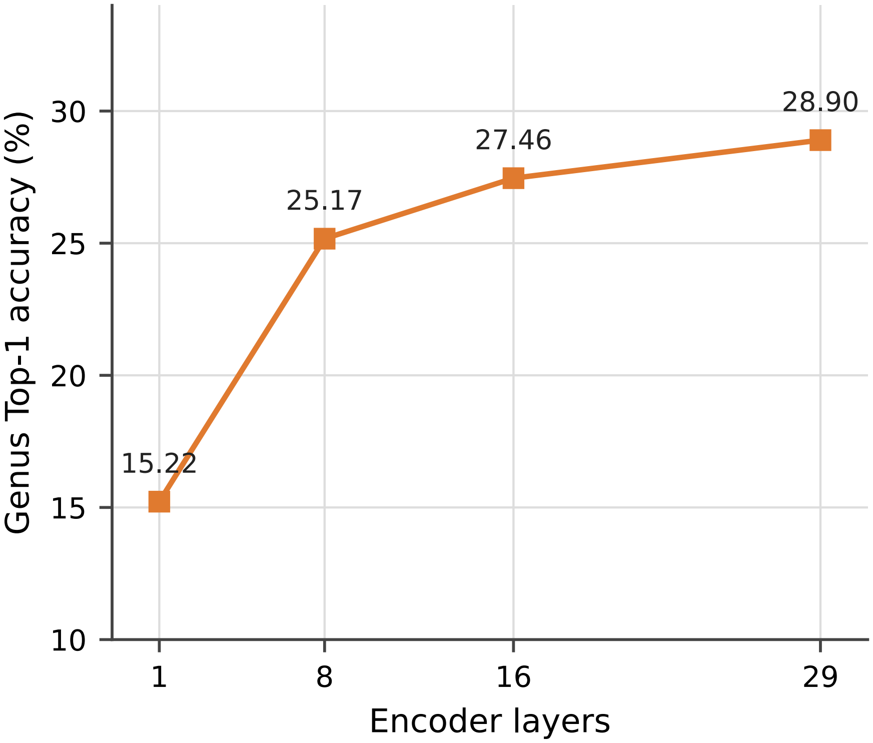


**Figure S6: Encoder depth on out-of-genome reads.** The same $k = 6$ series as Figure 4b of the main text, on Track A. Here the curve is still rising at 29 layers, while incremental in-distribution gains have diminished. The two series are plotted separately because they differ by a factor of three and share no axis.

#### S10 Full soil tokenization × data-scale matrix

Table S5 gives the complete soil study (309 genera, reference genomes from RefSoil), all evaluated on the same held-out soil test set (`test_final` in the released artifacts). The 13-mer advantage

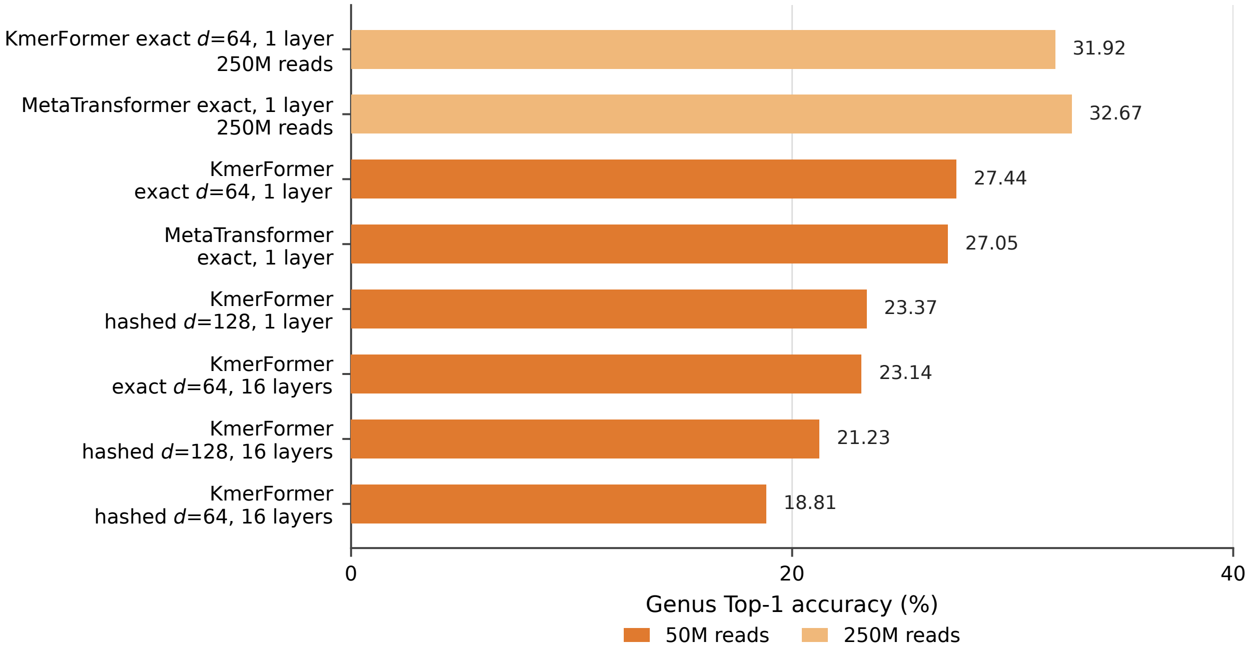


**Figure S7: Accuracy of the 13-mer configurations on out-of-genome reads.** The same configurations and the same row order as Figure 5 of the main text, which spans 79–99% on the gut test set. The horizontal axis here ends at 40%.

reproduces the gut result (MetaTransformer's 13-mer configuration at 50M: 87.5% on gut versus 89.2% on soil), and a data-scale crossover is visible: at 5M reads the pre-trained GFM is ahead (MetaTransformer's full-vocabulary 13-mer overfits), while at 50M the 13-mer model is ahead. The same crossover appears on the 6-mer tokenizer: the converged 16-layer KmerFormer trails NT-v2 at 5M and leads it at 50M. MetaTransformer's soil 6-mer configuration gains 2.2 points from doubling the embedding, 64 to 128 dimensions, 26.6% to 28.8% at 50M. That is a measurement on one model on one catalog and does not isolate a width effect for KmerFormer, whose 6-mer configurations were not trained at width 64. Cross-model comparisons pair very different model sizes; each model is reported at its own configuration rather than at a matched size.

The recorded soil NT-v2 configurations use no training-time RC augmentation, a 5% validation split, batch 384, six configured epochs and stopping patience 2. The gut counterparts use RC augmentation and a 10% validation split; their batch sizes, epoch budgets and stopping settings vary with labeled-read budget. These differences accompany the change in catalog. The recurrence of the low-data ordering on soil is therefore evidence across two tested settings, not an experiment varying only the environment.

Every soil accuracy in this table is measured at the depth its row names. The 29-block row is the depth fixed by NT-v2 and quoted in the main text, and both of its cells are measured. The measured 50M configuration, whose job file is included in the released repository, reaches 46.35%. Both 29-block cells use the same RC-TTA protocol as the rows above and the same 5,000,000-read label vector as their 16-block twins. The 50M configuration differs from its 16-block twin only in layer count and output directory. Reverse-complement augmentation moves that configuration by 0.04 points, 46.31% forward to 46.35% with test-time augmentation, consistent with the small effects measured for the 6-mer configurations (Section S7).

Depth yields larger gains on soil than on gut at both budgets. From 16 blocks to 29 soil gains

+0.26 and +2.67 points, whereas gut gains +0.08 and +1.58. The observed depth gains therefore differ between catalogs.

**Table S5: Soil genus Top-1 accuracy (%) on the held-out soil test set.** MetaTransformer forward-only; NT-v2 forward / RC-TTA; KmerFormer 6-mer RC-TTA. MetaTransformer uses stride-1 overlap; the other 6-mer configurations use non-overlapping tokens. $^{\dagger}$overfits at low data.

| Model | Tokenizer | 5M | 50M |
|---|---|---|---|
| MetaTransformer | 13-mer (embed 64) | $20.5^{\dagger}$ | 89.2 |
| MetaTransformer | 6-mer (embed 64) | 25.2 | 26.6 |
| MetaTransformer | 6-mer (embed 128) | 27.3 | 28.8 |
| KmerFormer, 16 blocks | 6-mer | 27.4 | 43.7 |
| KmerFormer, 29 blocks | 6-mer | 27.7 | 46.4 |
| NT-v2 + LoRA | 6-mer | 31.0 / 32.0 | — / 39.8 |

#### S11 Real mock communities

Table S6 reports the available configurations on the two real mock communities, with a percentile bootstrap over genera and two metrics beside Pearson $r$. On D6331, 11 of 17 genera are in catalog (81.5% of DNA). The second community is the Mori *et al.* cell-mix (DDBJ DRR466867; BioSample SAMD00611011; library `Cmix_MetaHit_Hi`), an equal-cell mixture of eighteen bacterial strains. Expected DNA fractions are proportional to genome mass per cell in Table S1 of the source study (doi:10.1093/dnares/dsad010). Its *Agathobacter rectalis* is mapped to the catalog label *Eubacterium*, the former genus named in that source. Seventeen genera are represented, covering 93.79% of expected DNA mass; *Flavonifractor* is outside the catalog. These expectations describe the input cell mixture; extraction and sequencing can change the observed composition. The strain table, label mapping, accession records and recalculated scores accompany Supplementary Data 1. MetaTransformer's 13-mer predictions cover 1.5M reads from this run; the other neural configurations cover 3M. Neural abundance fractions divide genus counts by all predicted reads; Kraken 2+Bracken uses the fractions reported by Bracken. The primary composition metrics then condition each vector on the expected in-catalog genera. The exact one-layer comparison below additionally matches the Mori input prefix across checkpoints.

These real-mock evaluations complement the simulated-read benchmarks at sample level. Broad genus-bootstrap intervals describe uncertainty across the represented taxa; the results are interpreted descriptively for these communities.

The additional metrics help interpret the correlations. On Mori, Spearman is 0.07–0.23 versus Pearson's 0.33–0.68, so high correlation need not imply recovery of the full composition. *Clostridium* is present in Mori, at 10.31% of expected input DNA, and cannot be counted as an absent-genus false positive there. On D6331, by contrast, *Clostridium* is expected at 0.0001% and predicted at 19.2% of all reads by MetaTransformer's 6-mer configuration (Fig. S8), which is why that configuration reads 0.065 across all eleven genera and 0.497 once genera below 1% are dropped. Restricting to $\geq 1\%$ removes this failure from the evaluation, so the table reports the unrestricted number.

For the 8-, 16- and 29-layer 6-mer configurations, the two D6331 replicates differ by 0.017, 0.019 and 0.018 in Pearson $r$, respectively.

**Table S6: Genus relative abundance on the two real mocks, over expected in-catalog genera.** The 95% percentile intervals resample *genera*. BC = Bray–Curtis dissimilarity and $L_2$ the Euclidean abundance error MetaTransformer reports, both lower-is-better; FP counts genera predicted above 1% that the community does not contain, using the whole-community predicted fractions before conditioning on the expected genera. Composition metrics renormalize both vectors over the expected in-catalog genera. Mori uses theoretical input DNA fractions from its equal-cell design; its 13-mer MetaTransformer row uses 1.5M reads and the other neural rows 3M. Per-genus vectors are released alongside.

| Configuration | Pearson $r$ | 95% CI | Spearman | BC | $L_2$ | FP |
|---|---|---|---|---|---|---|
| *D6331 replicate 1 ($n = 11$ expected genera)* | | | | | | |
| KmerFormer 6-mer, 1 layer | 0.345 | [−0.48, 0.80] | 0.186 | 0.484 | 0.396 | 7 |
| KmerFormer 6-mer, 8 layers | 0.281 | [−0.47, 0.87] | 0.257 | 0.390 | 0.320 | 11 |
| KmerFormer 6-mer, 16 layers | 0.426 | [−0.31, 0.89] | 0.338 | 0.349 | 0.277 | 8 |
| KmerFormer 6-mer, 29 layers | 0.393 | [−0.35, 0.88] | 0.400 | 0.378 | 0.292 | 7 |
| KmerFormer 13-mer exact $d$=64, 16 layers | 0.500 | [−0.28, 0.92] | 0.429 | 0.334 | 0.263 | 11 |
| KmerFormer 13-mer hashed $d$=128, 1 layer | 0.418 | [−0.38, 0.91] | 0.429 | 0.345 | 0.282 | 9 |
| KmerFormer 13-mer hashed $d$=128, 16 layers | 0.412 | [−0.38, 0.91] | 0.391 | 0.345 | 0.279 | 9 |
| KmerFormer 13-mer hashed $d$=64, 16 layers | 0.283 | [−0.47, 0.90] | 0.310 | 0.362 | 0.307 | 10 |
| MetaTransformer 13-mer | 0.545 | [−0.18, 0.91] | 0.439 | 0.344 | 0.284 | 7 |
| MetaTransformer 6-mer | 0.065 | [−0.57, 0.86] | 0.200 | 0.409 | 0.377 | 10 |
| NT-v2 500M + LoRA | 0.420 | [−0.36, 0.88] | 0.338 | 0.376 | 0.304 | 7 |
| Kraken 2 + Bracken | 0.580 | [−0.11, 0.89] | 0.572 | 0.437 | 0.394 | 4 |
| *Mori cell-mix, DDBJ DRR466867 ($n = 17$)* | | | | | | |
| KmerFormer 6-mer, 8 layers | 0.665 | [−0.33, 0.85] | 0.206 | 0.289 | 0.213 | 4 |
| KmerFormer 6-mer, 16 layers | 0.664 | [−0.34, 0.85] | 0.221 | 0.286 | 0.200 | 4 |
| KmerFormer 6-mer, 29 layers | 0.657 | [−0.33, 0.85] | 0.203 | 0.286 | 0.195 | 4 |
| KmerFormer 13-mer exact $d$=64, 16 layers | 0.590 | [−0.29, 0.82] | 0.147 | 0.287 | 0.178 | 4 |
| KmerFormer 13-mer hashed $d$=128, 1 layer | 0.640 | [−0.26, 0.85] | 0.142 | 0.322 | 0.205 | 3 |
| KmerFormer 13-mer hashed $d$=128, 16 layers | 0.630 | [−0.25, 0.84] | 0.191 | 0.307 | 0.203 | 3 |
| KmerFormer 13-mer hashed $d$=64, 16 layers | 0.643 | [−0.18, 0.85] | 0.218 | 0.321 | 0.239 | 4 |
| MetaTransformer 13-mer | 0.581 | [−0.38, 0.83] | 0.174 | 0.308 | 0.182 | 2 |
| MetaTransformer 6-mer | 0.681 | [−0.34, 0.87] | 0.228 | 0.355 | 0.291 | 3 |
| NT-v2 500M + LoRA | 0.668 | [−0.33, 0.86] | 0.213 | 0.295 | 0.213 | 4 |
| Kraken 2 + Bracken | 0.335 | [−0.50, 0.69] | 0.071 | 0.341 | 0.186 | 1 |

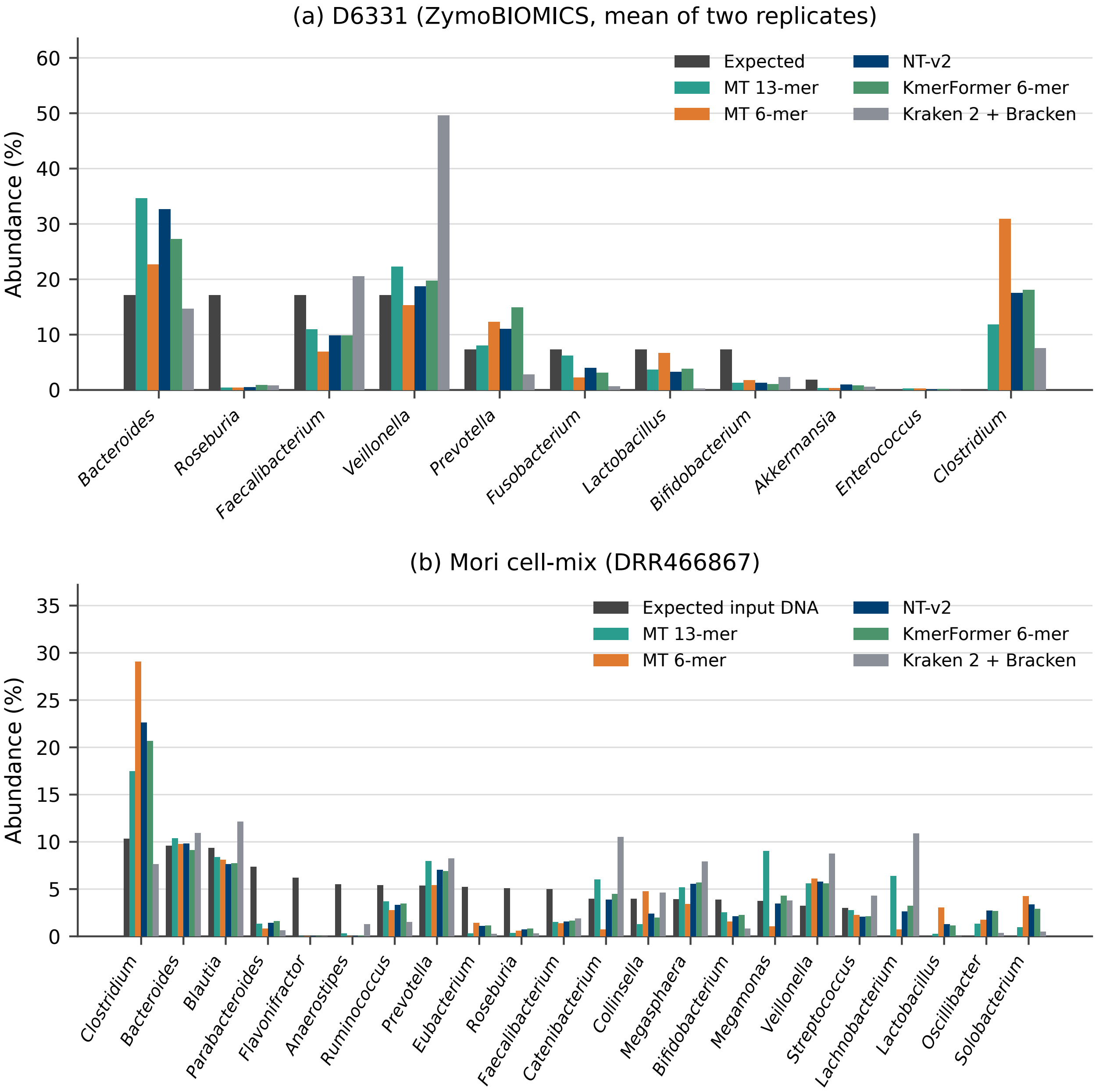


**Figure S8: Per-genus composition on the two real mocks.** (a) D6331, mean of two Illumina replicates, renormalized over the expected in-catalog genera. MetaTransformer's 6-mer configuration assigns 19.2% of all reads to *Clostridium*, or 30.3% of the expected-genus slice in replicate 1. (b) Mori cell-mix: expected input DNA fractions and whole-community predicted fractions, including expected genera and absent genera exceeding 2% in a plotted method. *Flavonifractor* is outside the classifier catalog and appears only in the expectation. *Clostridium* is present at 10.31% of expected DNA; its predictions range from 7.65% to 29.06% among the plotted methods. It is therefore overestimated by some models, not an absent-genus false positive in this community.

##### The exact one-layer models on real reads

Both exact one-layer mean-pooling checkpoints were evaluated forward-only and with mean-logit RC-TTA (Table S7), using float32 weights and CUDA bfloat16 autocast. No fitting or checkpoint selection used these communities. Each D6331 replicate contains 3M reads; Mori uses the first 1.5M reads, the same FASTA subset as the MetaTransformer 13-mer evaluation. Expected fractions describe published input DNA (D6331) or genome-mass-weighted equal cells (Mori), rather than measured post-extraction composition.

**Table S7: Exact 13-mer one-layer mean-pooling models with RC-TTA.** Pearson 95% percentile intervals resample expected-present genera (2,000 replicates, seed 0), for fixed communities and checkpoints. BC (present) renormalizes over expected-present genera; BC (120) uses all catalog labels and raw input fractions. Absent mass is a percentage of all reads.

| Budget | Pool | $r$ [95% interval] | BC (present) | BC (120) | Absent |
| --- | --- | --- | --- | --- | --- |
| 50M | D6331 rep. 1 | 0.504 [−0.26, 0.92] | 0.330 | 0.418 | 25.6 |
| 50M | D6331 rep. 2 | 0.487 [−0.29, 0.91] | 0.347 | 0.432 | 25.5 |
| 50M | Mori 1.5M | 0.601 [−0.40, 0.83] | 0.300 | 0.353 | 17.3 |
| 250M | D6331 rep. 1 | 0.509 [−0.26, 0.91] | 0.340 | 0.417 | 22.1 |
| 250M | D6331 rep. 2 | 0.493 [−0.28, 0.90] | 0.358 | 0.432 | 21.9 |
| 250M | Mori 1.5M | 0.576 [−0.40, 0.83] | 0.296 | 0.341 | 14.1 |

#### S12 Differences from MetaTransformer at $k = 13$

The exact 13-mer comparison combines architectural and training-recipe differences. Table S8 lists the settings recorded in the two checkpoint configurations. The ablations below test how much of KmerFormer's advantage these settings explain.

##### Implementation controls

With the exact vocabulary and encoder dimensions held fixed, applying MetaTransformer-style optimization settings alone changes accuracy by −0.21 points; architectural changes alone give −1.53, and both together give −0.98 (90.17%). Their effects are non-additive: adding the optimization changes to the architectural changes recovers 0.55 points. The converted configuration matches the recorded encoder and optimization settings and contains the same 90,936 parameters above the embedding table, yet retains 2.71 points over MetaTransformer's 87.46%.

The controls do not isolate token-sequence handling, read trimming, checkpoint selection or data shuffling. KmerFormer uses a prepended class token and padded length 140; MetaTransformer uses 138 $k$-mer positions. MetaTransformer's training code removes a random 0–75 bases from the end of every training and validation read; KmerFormer and the controls use full-length reads. MetaTransformer selects the lowest-validation-loss checkpoint from evaluations every 10,000 steps, whereas KmerFormer selects by validation accuracy from epoch-based training. MetaTransformer streams FASTA chunk files and tokenizes each read as it is loaded; each data-loader worker reads its share of the files in shuffled order and the reads within a file in stored order. KmerFormer shuffles reads each epoch. The residual is therefore reported at configuration level.

**Table S8: Configured differences between the exact 13-mer single-layer KmerFormer configuration and MetaTransformer.** The settings are taken from the checkpoints used in the main text; read trimming is taken from MetaTransformer's training code. Both use the same 33,545,099-key canonical 13-mer vocabulary and encoders with $d_{\text{model}} = 64$, 2 heads, $d_{\text{ff}} = 512$, one layer and dropout 0.1. Their tokenizer implementations and resulting token sequences are not identical, as listed below.

| Component | MetaTransformer | KmerFormer |
| --- | --- | --- |
| *Vocabulary and token sequence* | | |
| Canonical vocabulary | 33,545,099 keys | 33,545,099 keys |
| Token sequence | 138 $k$-mer positions;<br>no prepended class token | `[CLS]` + 138 $k$-mer positions;<br>padded length 140 |
| *Architectural differences* | | |
| Positional encoding | sinusoidal | learned |
| Norm placement | post-norm | pre-norm |
| Activation | ReLU | GELU |
| Post-embedding | scale by $\sqrt{d}$ | LayerNorm |
| Norm after the stack | LayerNorm | none |
| Pooling | mean, all positions | masked mean[*] |
| Classifier | Linear | LN, Linear, GELU, Dropout, Linear |
| *Optimization* | | |
| Optimizer (dense) | Adam | AdamW, weight decay 0.02 |
| Optimizer (embedding) | SparseAdam | SparseAdam, no weight decay |
| Learning rate | $1 \times 10^{-3}$ | $5 \times 10^{-4}$ |
| Schedule | none[†] | linear warmup 5%, then decay |
| Batch (effective) | 2048 | 512 (256 × 2 accumulation) |
| Training length | ≤300,000 steps (≤614M reads) | 15 epochs (675M reads) |
| Precision | mixed (`amp`) | fp16 with loss scaling |
| Gradient clipping | none | 5.0, excluding the sparse table |
| RC augmentation | none | yes |
| Read trimming | random 0–75 bases from the end[‡] | none |

[*]the setting used for this configuration, and the one the main text reports; attention pooling is the ablation and is 0.41 points worse (Section S13). [†]a step decay is present in the configuration but disabled. [‡]applied to every training and validation read; not described in the original MetaTransformer study.

#### Single-change ablations at $k = 6$

A separate set of runs changes one MetaTransformer element at a time in the 16-layer, 5M-read 6-mer KmerFormer with attention pooling (Table S9). The baseline is the three repeats of Table S16, with a mean RC-TTA accuracy of 54.115% (SD 0.152); each configuration keeps the baseline's data, split, schedule, early stopping, RC augmentation and evaluation, and was trained once. A configuration check confirms that each configuration changes only the intended element, and each parameter count equals the baseline's minus the modules removed plus those added. Post-normalization and ReLU change RC-TTA accuracy by $-0.014$ and $-0.160$ points, within about one baseline standard deviation. MetaTransformer's head, an unmasked mean over all positions followed by one linear layer, costs 4.752 points. With a masked mean and one linear layer the cost is still 4.588 points, whereas the unmasked mean followed by KmerFormer's two-layer classifier gives 54.425%, 0.310 points above the baseline mean, so the loss comes from the single linear layer. One run cannot show that this configuration exceeds the baseline, and averaging the class token and padding positions shows no visible effect. Fixed sinusoidal positions in place of learned ones cost 6.099 points, and MetaTransformer's whole embedding stage, with token embeddings scaled by $\sqrt{d}$, sinusoidal positions and no LayerNorm, still costs 4.894 points. These runs differ from the exact 13-mer, one-layer comparison in $k$, depth, width and training data, so their effects cannot be transferred to it or combined with the controls above.

**Table S9: Single-change ablations toward MetaTransformer.** 16-layer 6-mer KmerFormer with attention pooling, trained on 5M reads and evaluated on the gut test set, one run per configuration. Accuracies and Fwd $\neq$ RC are percentages; $\Delta$: difference from the baseline mean, from the printed values; $\Delta$/SD: that difference in baseline sample standard deviations. Val. acc.: accuracy on the 500K-read validation split. A3 replaces the learned positions by fixed sinusoidal ones and keeps the post-embedding LayerNorm. [a]Token embeddings scaled by $\sqrt{d}$ plus sinusoidal positions, without the post-embedding LayerNorm. A4: mean over all 32 positions, including the class token and padding; A4a: mean over the $k$-mer tokens only; Linear: one linear layer, as in MetaTransformer. [b]KmerFormer's two-layer classifier (LayerNorm, Linear, GELU, dropout, Linear).

| | | bfloat16 | | | | | fp32 |
|---|---|---|---|---|---|---|---|
| Run | Params | RC-TTA | $\Delta$ (pp) | $\Delta$/SD | Fwd $\neq$ RC | Val. acc. | RC-TTA |
| Baseline mean (3 runs) | 3,875,704 | $54.115 \pm 0.152$ | — | — | $7.067 \pm 0.123$ | $54.126 \pm 0.101$ | $54.117 \pm 0.145$ |
| A1 post-norm | 3,875,704 | 54.101 | $-0.014$ | $-0.1$ | 5.730 | 54.140 | 54.097 |
| A2 ReLU | 3,875,704 | 53.955 | $-0.160$ | $-1.1$ | 7.744 | 54.009 | 53.955 |
| A3 sinusoidal positions | 3,859,320 | 48.016 | $-6.099$ | $-40.2$ | 3.835 | 47.880 | 48.007 |
| A3′ MT embedding stage[a] | 3,859,064 | 49.221 | $-4.894$ | $-32.2$ | 5.742 | 49.185 | 49.214 |
| A4 unmasked mean, Linear | 3,730,168 | 49.363 | $-4.752$ | $-31.3$ | 5.388 | 49.373 | 49.361 |
| A4a masked mean, Linear | 3,730,168 | 49.527 | $-4.588$ | $-30.2$ | 5.254 | 49.465 | 49.550 |
| A4b unmasked mean, MLP[b] | 3,842,552 | 54.425 | $+0.310$ | $+2.0$ | 6.513 | 54.490 | 54.428 |

#### Comparison at 250M reads

At the 250M-read budget, the same primary 100,000-read test set gives 99.155% for KmerFormer with RC-TTA and 98.683% for MetaTransformer forward-only, a 0.472-point margin. Both approach saturation on this evaluation; out-of-genome comparisons are reported in the main text and Section S9.

### S13 Pooling ablation

KmerFormer offers two pooling heads, a learnable attention query and a masked mean. The exact 13-mer configuration reported in the main text uses the masked mean; attention pooling is the ablation here, changed as the only difference. The classifier that follows is identical across the two KmerFormer variants, so the table isolates pooling. MetaTransformer remains a separate comparison because it uses a single linear classifier and pools without a padding mask.

For encoder outputs $H_t$ over the non-padding positions $T$, including the prepended class token, masked mean pooling is $z = \frac{1}{|T|} \sum_{t \in T} H_t$. The attention head learns one query $q_h \in \mathbb{R}^{d/4}$ for each of four heads, projects $H$ to keys and values using $W_K, W_V \in \mathbb{R}^{d \times d}$ with no down-projection, and pools each head separately,

$$z_h = \sum_{t \in T} \alpha_{h,t} V_{h,t}, \qquad \alpha_{h,\cdot} = \mathrm{softmax}\left( \frac{q_h^\top K_{h,\cdot}}{\sqrt{d/4}} \right), \tag{2}$$

taking $z = [z_1, \ldots, z_4]$, so the pooled width is $d$ under either scheme.

**Table S10: Pooling ablation, exact 13-mer, one layer, 50M reads.** Evaluations use the same pools and protocol as the main text. The comparison on the gut test set uses a byte-identical label vector over 100,000 held-out reads. Each configuration is scored at its own best-validation checkpoint. Checkpoint epochs are recorded in the metrics files rather than the output directory names.

| Head | gut test set | balanced | Track A | macro F1 |
| --- | --- | --- | --- | --- |
| attention pooling | 90.74 | 80.37 | 26.12 | 0.850 |
| mean pooling | 91.15 | 81.69 | 27.44 | 0.857 |

Mean pooling is better on both evaluations, by 0.41 points on the gut test set and 1.32 on Track A. The same swap at $k = 6$ (16 layers, 5M reads) moves accuracy from 54.11% to 54.29% and balanced accuracy from 23.18% to 23.87%, so the direction holds at both tokenizations though the magnitude is much smaller where depth rather than the vocabulary does the work. Mean pooling therefore strengthens KmerFormer's advantage over MetaTransformer at $k = 13$. The main text uses mean pooling for the one-layer exact 13-mer configuration.

#### Additional design controls

A multiscale convolutional front-end applies parallel width-preserving kernels of size 2, 3 and 5, followed by GELU and a learned projection, with residual addition and LayerNorm before the encoder. In the 29-layer 6-mer configuration, accuracy changes from 69.52% to 69.72% on the gut test set and from 28.90% to 29.23% on Track A. These results apply to the tested front-end. Reverse-complement controls are reported in Section S7.

### S14 ANI ladder construction

Each candidate genome is compared by ANI (skani) against all 1,535 training genomes and placed on the ladder by its highest reported ANI to a training genome *of the same genus*, using the 95% species boundary (the Genome Taxonomy Database; Parks *et al.*, *Nucleic Acids Res.* 2022, doi:10.1093/nar/gkab776). The main pass uses `skani dist -s 70` with default compression (`-c`

`125`) and minimum aligned fraction (`--min-af 15`). A no-hit result therefore means that no same-genus pair passed these reporting criteria, not that ANI was measured below 80%. What changes from rung to rung is the set of genera observed, not the label space: every configuration still emits one of the same 120 genus labels at every rung. The assignment rule and observed counts are:

**Table S11: ANI-ladder rungs and genome counts.** The strain, species and far rungs use the archive identifiers L1_strain, L2_species and L2_far, respectively. Reads are simulated with Track A's ART settings into balanced pools of 5,000 reads per genome, capped at 10,000 per genus.

| Rung | max ANI to a same-genus training genome | Cand. | Excl. | Final |
| --- | --- | ---: | ---: | ---: |
| L0_dup | $\geq 99\%$ (near-duplicate; dropped) | 37 | — | 0 |
| L1_strain | 95–99% (same species, unseen strain) | 93 | 0 | 93 |
| L2_species | 80–95% criterion; 81.95–94.99% observed | 139 | 0 | 139 |
| L2_far | no reliable hit; all observed cases | 332 | 4 | 328 |
| kept | | | | 560 |

The implementation also assigns any reported ANI below 80% to L2_far, but all 332 candidates on this rung have no same-genus hit in the main pass. An audit with `-s 40 --min-af 0` recovers local same-genus hits for 291 of them: ANI spans 77.91–100%, with query aligned fractions of only 0.02–14.9%. These low-coverage hits are recorded for inspection and do not change rung membership. The far rung is thus an operational no-reliable-hit group, not a measured interval of genome-wide ANI below 80%.

Two filters guard the labels. A candidate with a reported ANI of at least 95% to a training genome labeled as a *different* genus has an ambiguous ground truth and is dropped. Four far-rung candidates meet this rule; their cross-genus ANI values are 98.50, 98.73, 98.97 and 99.22%. Supplementary Data 1 includes the best same-genus and any-genus hits, the low-alignment-fraction audit and the exclusion flags. Evaluation proceeds only when the labels stored with each prediction file match the pool's label table position by position.

The genus label space is unchanged throughout: every read on every rung comes from a genome whose genus is one of the 120 trained on, so the task is the same 120-way decision as on the gut test set. The rungs distinguish reported ANI to same-genus references from the absence of a reliable hit under this protocol.

#### The fourteen-genus matched subset

Table 1 of the main text, its Figures 6 and 7, and Fig. S9 here are all scored on the intersection of the genus labels present at all three rungs, not on the full pools of Table S11. The restriction exists because the full pools do not hold the evaluated genus set fixed: they span 53, 57 and 85 genera at L1_strain, L2_species and L2_far, over 364,992, 409,965 and 749,933 reads, so a line drawn through them would partly be measuring how many classes each rung contains. Fourteen genera survive at all three.

**The two non-neural configurations are scored on a subsample.** Every neural configuration and Kraken 2 are scored on all 94,999, 109,997 and 114,991 reads. The two naive Bayes configurations are scored on 5,185, 5,374 and 3,083 reads, 18 to 37 times fewer. Their sampling intervals are near $\pm 1.2$ points, compared with about $\pm 0.2$ for the other configurations. The smaller

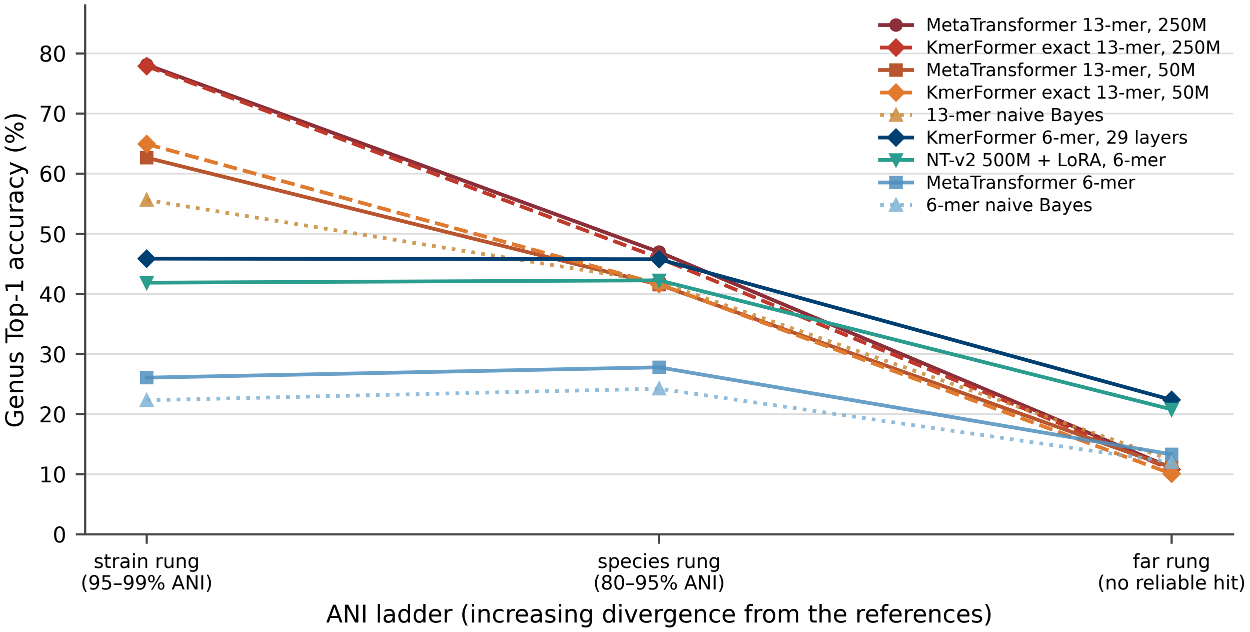


**Figure S9: Genus accuracy along the ANI ladder.** Fourteen genera are held present at every rung. The strain and species rungs have reported ANI in the 95–99% and 80–95% ranges, respectively; the far rung has no reliable same-genus reference hit. Nine of the thirteen configurations are drawn; Table 1 of the main text also includes the three hashed configurations and the 16-layer exact configuration. Warm colors denote 13-mer vocabularies, cool colors denote 6-mer vocabularies, and dotted lines denote the two non-neural baselines. Retention is far-rung accuracy divided by strain-rung accuracy: 13–22% for all nine long-$k$ configurations and 49–54% for all four 6-mer configurations, across one to twenty-nine layers and exact and hashed vocabularies. Far-rung accuracies overlap for the naive-Bayes pair (12.36% at $k = 13$ versus 12.00% at $k = 6$), so retention is the quantity with two separated bands. Among the plotted configurations, nineteen of the twenty cross-vocabulary pairs reverse their strain-rung ordering at the far rung; the exception is the naive-Bayes pair.

sample is relevant because the 13-mer naive Bayes sets the upper edge of the long-$k$ retention band at 22% and belongs to the pair whose far-rung accuracies overlap.

#### Retention with every genus weighted equally

Table 1 of the main text is a read-weighted average over the fourteen matched genera, and those genera do not carry equal weight: within one rung a genus supplies either 5,000 or about 10,000 reads, and which of them supply the larger share is not the same at all three rungs. Holding the genus set fixed therefore fixes the class count but not the weighting, so a crossover measured this way could in principle be partly a reweighting of easier and harder genera rather than an effect of divergence alone.

Table S14 removes the weighting by scoring each genus separately and averaging the fourteen with equal weight, so every genus contributes 1/14 at every rung by construction. The two bands stay apart: 14–25% versus 49–53%; the 23.8-point gap is computed from unrounded retentions (26.5 points for the read-weighted analysis). Every configuration remains in its original vocabulary band, so the separation survives equal weighting of genera.

**Table S12: The fourteen matched genera and the reads each contributes per rung.** The counts are *not* equal, so a rung's accuracy is a read-weighted mean over the subset rather than a macro average over genera.

| Label | Genus | L1_strain | L2_species | L2_far |
|---:|:---|---:|---:|---:|
| 22 | *Blautia* | 10,000 | 10,000 | 5,000 |
| 34 | *Collinsella* | 5,000 | 5,000 | 5,000 |
| 44 | *Eggerthella* | 5,000 | 5,000 | 5,000 |
| 64 | *Lactobacillus* | 5,000 | 9,999 | 9,999 |
| 65 | *Leuconostoc* | 10,000 | 10,000 | 10,000 |
| 66 | *Listeria* | 5,000 | 10,000 | 10,000 |
| 70 | *Megasphaera* | 10,000 | 5,000 | 5,000 |
| 81 | *Pantoea* | 5,000 | 9,999 | 10,000 |
| 82 | *Parabacteroides* | 10,000 | 5,000 | 10,000 |
| 89 | *Phyllobacterium* | 5,000 | 10,000 | 10,000 |
| 90 | *Porphyromonas* | 5,000 | 5,000 | 9,996 |
| 95 | *Providencia* | 5,000 | 10,000 | 10,000 |
| 117 | *Veillonella* | 9,999 | 9,999 | 5,000 |
| 118 | *Weissella* | 5,000 | 5,000 | 9,996 |
| | total | **94,999** | **109,997** | **114,991** |

**Table S13: Binomial 95% intervals on the accuracies of Table 1 of the main text.** They are computed on the reads scored for each configuration and describe sampling uncertainty for the measured checkpoints. Run-to-run variation is considered separately in Table S16.

| Configuration | strain rung | species rung | far rung |
|:---|:---:|:---:|:---:|
| MetaTransformer 13-mer, 250M | 78.12 [77.86, 78.38] | 46.96 [46.66, 47.25] | 11.07 [10.89, 11.25] |
| KmerFormer exact 13-mer, 1 layer, 250M | 77.89 [77.63, 78.16] | 45.97 [45.67, 46.26] | 10.80 [10.62, 10.97] |
| KmerFormer exact 13-mer, 1 layer, 50M | 64.94 [64.64, 65.25] | 41.62 [41.33, 41.91] | 10.08 [9.90, 10.25] |
| MetaTransformer 13-mer, 50M | 62.66 [62.35, 62.97] | 41.54 [41.25, 41.83] | 11.10 [10.92, 11.28] |
| KmerFormer exact 13-mer, 16 layers | 55.89 [55.57, 56.21] | 35.59 [35.30, 35.87] | 8.47 [8.31, 8.64] |
| 13-mer naive Bayes | 55.62 [54.27, 56.97] | 41.96 [40.64, 43.28] | 12.36 [11.20, 13.52] |
| KmerFormer hashed $d$=128, 1 layer | 50.03 [49.72, 50.35] | 31.51 [31.23, 31.78] | 6.57 [6.43, 6.71] |
| KmerFormer hashed $d$=128, 16 layers | 44.41 [44.10, 44.73] | 29.50 [29.23, 29.77] | 6.55 [6.41, 6.69] |
| KmerFormer hashed $d$=64, 16 layers | 39.14 [38.83, 39.45] | 28.11 [27.84, 28.37] | 6.39 [6.25, 6.53] |
| KmerFormer 6-mer, 29 layers | 45.87 [45.55, 46.19] | 45.77 [45.47, 46.06] | 22.37 [22.13, 22.61] |
| NT-v2 500M + LoRA, 6-mer | 41.87 [41.56, 42.19] | 42.26 [41.97, 42.56] | 20.79 [20.56, 21.02] |
| MetaTransformer 6-mer | 26.07 [25.79, 26.35] | 27.79 [27.52, 28.05] | 13.31 [13.12, 13.51] |
| 6-mer naive Bayes | 22.31 [21.18, 23.45] | 24.23 [23.08, 25.37] | 12.00 [10.85, 13.15] |

**Table S14: Retention with every genus weighted equally.** Unlike the read-weighted accuracy in main-text Table 1, accuracy here is averaged equally over the fourteen matched genera, which contribute 5,000 or about 10,000 reads each per rung. Retention is far-rung accuracy divided by strain-rung accuracy after equal weighting. The bands remain separate: **14–25%** for long-$k$ and **49–53%** for 6-mer configurations.

| Configuration | strain rung | far rung | retention |
| --- | ---: | ---: | ---: |
| *long k* | | | |
| MetaTransformer 13-mer, 250M | 78.01 | 11.08 | 14% |
| KmerFormer exact 13-mer, 1 layer, 250M | 77.72 | 11.11 | 14% |
| KmerFormer exact 13-mer, 1 layer, 50M | 64.13 | 10.48 | 16% |
| MetaTransformer 13-mer, 50M | 61.80 | 11.21 | 18% |
| KmerFormer exact 13-mer, 16 layers, 50M | 55.14 | 8.72 | 16% |
| 13-mer naive Bayes | 53.06 | 13.33 | 25% |
| KmerFormer hashed 13-mer $d$=128, 1 layer | 49.48 | 6.93 | 14% |
| KmerFormer hashed 13-mer $d$=128, 16 layers | 43.49 | 6.92 | 16% |
| KmerFormer hashed 13-mer $d$=64, 16 layers | 38.13 | 6.72 | 18% |
| $k = 6$ | | | |
| KmerFormer 6-mer, 29 layers | 45.58 | 22.30 | 49% |
| NT-v2 500M + LoRA, 6-mer | 41.40 | 20.98 | 51% |
| MetaTransformer 6-mer | 25.85 | 13.81 | 53% |
| 6-mer naive Bayes | 22.00 | 11.54 | 52% |

#### Paired genus/genome uncertainty

We resampled the fourteen common genera with replacement, using the same draw at every rung, then resampled genomes within each genus and rung while retaining all reads of each selected genome. Models share sampled genomes and weights; rungs share genera but contain different genomes. We used 5,000 replicates, seed 20260908 and 95% percentile intervals. Table S15 reports read-weighted retention; equally genus-weighted results accompany Supplementary Data 1. These intervals describe sampled-taxon variation at fixed checkpoints, rather than training-seed or benchmark-selection uncertainty.

All 24 neural cross-vocabulary pairs have a positive lower bound for the 6-mer-minus-13-mer retention difference. Sixteen also have endpoint accuracy difference intervals supporting reversal at both rungs. The intervals are exploratory and pointwise, without multiplicity correction; the smaller naive Bayes read subsets are excluded. Historical arrays match the current labels, but most lack read IDs, so their recorded sequence membership is assumed.

#### Retention when strain-rung accuracies cross

The split in retention persists when strain-rung accuracies cross: one-layer hashed $d = 128$ begins above the 29-layer 6-mer model (50.03% versus 45.87%) but ends below it (6.57% versus 22.37%). Retention describes the shape of a curve rather than the overall value of a model: 6-mer naive Bayes retains 53.8% but ends at 12.00%, whereas the 29-layer KmerFormer remains the highest 6-mer configuration at the far rung.

**Table S15: Retention after resampling genera and genomes.** Retention is far-rung accuracy divided by strain-rung accuracy (%).

| Configuration | Retention (%) | 95% interval |
|---|---|---|
| MetaTransformer 13-mer, 250M | 14.2 | [7.6, 21.6] |
| KmerFormer exact 13-mer, 1 layer, 250M | 13.9 | [7.6, 21.0] |
| KmerFormer exact 13-mer, 1 layer, 50M | 15.5 | [8.5, 23.9] |
| MetaTransformer 13-mer, 50M | 17.7 | [9.6, 26.9] |
| KmerFormer exact 13-mer, 16 layers, 50M | 15.2 | [8.4, 22.9] |
| KmerFormer hashed 13-mer $d$=128, 1 layer | 13.1 | [7.4, 20.0] |
| KmerFormer hashed 13-mer $d$=128, 16 layers | 14.8 | [8.6, 22.0] |
| KmerFormer hashed 13-mer $d$=64, 16 layers | 16.3 | [9.1, 25.3] |
| KmerFormer 6-mer, 29 layers | 48.8 | [30.6, 69.4] |
| NT-v2 500M + LoRA, 6-mer | 49.6 | [30.7, 72.2] |
| MetaTransformer 6-mer | 51.1 | [30.7, 80.0] |

##### Depth trends on the ladder

Increasing 6-mer KmerFormer depth improved accuracy on every rung. Far-rung accuracy rose from 12.01% to 20.10%, 21.27% and 22.37% at 1, 8, 16 and 29 layers, respectively. The tested 13-mer configurations showed the opposite trend: one layer exceeded 16 by 9.05, 6.03 and 1.61 percentage points across the strain, species and far rungs for the exact vocabulary, and by 5.62, 2.01 and 0.02 points for hashed $d = 128$. The hashed pair's far-rung accuracies were nearly identical (6.57% versus 6.55%; Table S13). The exact configurations also differ in pooling, so these comparisons describe complete configurations. The matched-pooling gut-test control (Section S13) supports the same direction but does not isolate depth effects on the ANI ladder. Track A results are in Section S9.

##### Genus-neighbor purity

Figure 6 of the main text reports genus-neighbor purity on the pooled vectors supplied to each model's classifier. Purity uses twenty nearest neighbors under cosine distance in the original embedding space, excluding the query itself: for read $i$ with genus label $y_i$ and neighbor set $\mathcal{N}(i)$ of size $m = 20$,

$$P = \frac{1}{n} \sum_{i=1}^{n} \frac{1}{m} \sum_{j \in \mathcal{N}(i)} \mathbf{1}[y_j = y_i]. \tag{3}$$

Each panel contains 250 reads from each of the fourteen matched genera ($n = 3{,}500$), giving chance purity $1/14 = 7.1\%$. The UMAP projection is used only for display, with `n_neighbors=30`, `min_dist=0.10`, cosine metric and seed 0. Purity values are descriptive point estimates.

#### S15 Run-to-run variability

Unless a repeat is specified below, each configuration is represented by a single training run. The training implementation seeds only the train/validation split; initialization, dropout and shuffling remain unseeded.

We repeated the 6-mer, 16-layer, 5M-read configuration three further times without changing its settings. Table S16 reports all four runs.

**Table S16: Four runs of one configuration.** Three repeats plus the original (6-mer, 16 layers, 5M reads), gut test set with RC-TTA.

| Run | Top-1 (%) | balanced (%) |
|---|---|---|
| repeat 1 | 54.03 | 23.16 |
| repeat 2 | 54.03 | 23.40 |
| repeat 3 | 54.29 | 23.62 |
| original run | 54.11 | 23.18 |
| mean ± s.d. | $54.12 \pm 0.12$ | $23.34 \pm 0.21$ |

Across these four runs, Top-1 accuracy has a 0.26-point range and a standard deviation of 0.12, describing this configuration's observed training variation.

The exact 13-mer, one-layer, 50M-read mean-pooling configuration was also repeated. Micro accuracy is 91.152% and 91.265% (+0.113 points); balanced accuracy is 81.694% and 81.610% (−0.084 points). The best-validation checkpoints are epochs 12 and 14 of fifteen. Their paired comparison assumes the recorded common input order. Ordered-sequence checks independently verify the original 50M and 250M checkpoint re-evaluations; detailed provenance is supplied with Supplementary Data 1.

These repeats characterize only the two tested configurations. Other comparisons, including the 250M margins, describe fixed checkpoints. Read-binomial intervals (Table S13) and paired genus/genome bootstrap intervals (Section S14) quantify sampling uncertainty separately from training variation.

### S16 Compute for the configurations not in Table 2

Table 2 of the main text carries only the configurations a claim there rests on. The intermediate depths and the 16-layer 13-mer configurations were measured in the same run, on the same device, at the same batch and under the same protocol, and are given here so the two axes can be read across the whole sweep rather than at its ends.

**Table S17: Throughput and peak memory for the remaining configurations.** Conditions are identical to Table 2: one RTX A6000 at batch 128, 150 bp reads, warm-up excluded. s1 = stride-1 overlap.

| | tok/ | reads/s | | peak MiB | | params (M) |
|---|---|---|---|---|---|---|
| Model | read | infer | train | infer | train | embed / rest |
| KmerFormer 6-mer, 8 layers | 32 | 30,681 | 5,264 | 38 | 248 | 0.5 / 1.8 |
| KmerFormer 6-mer, 16 layers | 32 | 16,741 | 3,844 | 47 | 453 | 0.5 / 3.4 |
| KmerFormer 6-mer s1, 16 layers | 150 | 11,686 | 2,699 | 104 | 1,789 | 0.5 / 3.4 |
| KmerFormer 13-mer hashed $d$=64, 16 layers | 140 | 16,577 | 1,866 | 1,093 | 5,159 | 268.4 / 1.4 |
| KmerFormer 13-mer hashed $d$=128, 16 layers | 140 | 11,942 | 1,082 | 2,146 | 10,308 | 536.9 / 3.4 |
| KmerFormer 13-mer exact $d$=64, 16 layers | 140 | 16,946 | 3,253 | 8,259 | 25,812 | 2,146.9 / 1.4 |

The stride-1 6-mer row is the one the 6-mer comparison uses as a control: at 16 layers it costs 1,789 MiB of training memory compared with the non-overlapping row's 453, four times as much for 5.19 points less accuracy.

These rows are also where the 24 GiB ceiling of the main text can be read off. Training the exact 13-mer configuration peaks at 24.13 GiB at one layer (Table 2) and 25.21 GiB at sixteen. Both exceed a 24 GiB card's capacity, which is why Table 2 was measured on a 48 GiB card. The hashed vocabulary removes the constraint at 10.07 GiB for $d=128$ and 5.04 GiB for $d=64$. The exact KmerFormer and MetaTransformer rows of Table 2 agree to within a few per cent on both axes: 187,862 versus 193,942 reads/s and 24,712 versus 24,698 MiB to train. The shared 2.1 B embedding table accounts for almost all of each model.

The exact single-layer 13-mer configuration trains at 16,088 reads/s against 1,643 for the hashed one (Table 2). Its table uses SparseAdam updates rather than dense AdamW, and width, canonicalization and representation also differ, so the comparison does not isolate hashing.

At $k = 6$, one-layer MetaTransformer delivers 15.2× the inference throughput of 29-layer KmerFormer, with similar inference memory but lower accuracy (48.92% versus 69.52%); this comparison also differs in depth, stride and architecture. Kraken 2 processed 45,496 and 138,889 reads/s on one and twenty CPU threads, respectively, using 5.4 GiB resident memory; these CPU measurements are operational references rather than hardware-equivalent comparisons.

#### S17 MetaTransformer retrained at stride 6

MetaTransformer uses an overlapping stride-1 6-mer while KmerFormer and NT-v2 use the non-overlapping one, so the stride is a candidate explanation for the 20.6-point gap at $k = 6$ in the main text. We retrained it at stride 6, changing only `kmer_stride` and the experiment name against its stride-1 configuration (Table S18).

**Table S18: MetaTransformer 6-mer at both strides on the 50M pool.** Both are evaluated identically (5,001,216 samples). The stride-6 run at the matched learning rate diverged at 80,000 steps. Its best checkpoint is at 50,000 versus 130,000 steps, a 2.6× difference in effective training length that also affects the accuracy comparison.

| Stride | LR | Best step | Val loss | Top-1 |
|---|---|---:|---:|---:|
| 1 | $10^{-3}$ | 130,000 | 2.1607 | 48.87% |
| 6 | $10^{-3}$ | 50,000 | 2.4174 | 42.90% |
| 6 | $10^{-4}$ | 280,000 | 2.2452 | 47.00% |

At stride 6, the lower learning rate reaches 47.00% at $10^{-4}$ versus 42.90% at $10^{-3}$, the rate used by the stride-1 configuration. Matching the learning rate therefore does not match effective training length. The runs show lower training stability for non-overlapping tokens at matched hyperparameters, but do not isolate a numeric stride penalty.

### S18 Use of generative AI tools

- **Tools.** OpenAI Codex (GPT-6 series models; Codex CLI 0.154.0 at submission) and Anthropic Claude (Claude Opus 5 series models; Claude Code 2.1.280 at submission), used during manuscript preparation in 2026.

- **Manuscript.** Editing for clarity and consistency, and checking that numbers, cross-references and terminology agree across the main text, this supplement and the figures.

- **Code.** Drafting and reviewing figure-generation and consistency-checking scripts, and reviewing analysis code.

- **Author responsibility.** The authors designed and ran all experiments, decided the results to report and how to interpret them, checked every printed number against the stored predictions and experiment logs, and ran the manuscript's automated consistency checks on each revision.

### S19 Uncertainty scores and the unclassifiable output

Protocols and complete results support main-text Methods 2.4 and Results 3.5.4. The generator `figures_src/s2_uncertainty_tables.py` checks each value against the run records before producing tables.

#### Scores

A read is reported as unclassifiable when its confidence score falls below a threshold; coverage is the fraction of reads that receive a genus and selective accuracy is the accuracy on them (Geifman and El-Yaniv, NeurIPS 2017, doi:10.48550/arXiv.1705.08500). All scores are computed from the trained checkpoints of the exact 13-mer KmerFormer configurations at 50M and 250M reads and the 29-layer 6-mer configuration at 50M, without retraining.

- **MSP and TS-MSP.** The maximum softmax probability after RC-TTA (Hendrycks and Gimpel, ICLR 2017, doi:10.48550/arXiv.1610.02136), and the same after dividing the averaged logits by one temperature fitted by validation negative log-likelihood (NLL; Guo et al., ICML 2017, PMLR 70:1321–1330). TS-MSP is the primary score. Temperature scaling leaves every predicted genus unchanged.

- **MC dropout** (Gal and Ghahramani, ICML 2016, PMLR 48:1050–1059). The trained dropout layers (rates 0.10 and 0.15) stay active, and 20 stochastic passes are run on each strand with independent masks. Each pass averages its forward and reverse-complement logits, and the predictive distribution is the mean of the resulting softmax vectors. Scores are its maximum, the negative predictive entropy and the negative mutual information (MI). The run first confirmed that two passes over the same batch differ for every read, also with only the encoder in training mode, so the encoder's dropout is not bypassed by the transformer layers' inference fast path.

- **Last-layer Laplace** (Kristiadi et al., ICML 2020, PMLR 119:5436–5446; Daxberger et al., NeurIPS 2021, doi:10.48550/arXiv.2106.14806). A Gaussian posterior around the trained weights of the head's final linear layer ($512 \rightarrow 120$, 61,560 parameters). Its precision is a

Kronecker-factored generalized Gauss–Newton curvature from 500,000 training reads with both strands, scaled to the full training set, plus a prior precision chosen by validation NLL on a logarithmic grid from $10^{-6}$ to $10^{10}$. The predictive distribution averages the softmax of 100 sampled logit vectors; a probit approximation is a secondary variant. The probit variant's selected prior precision lies at an edge of the grid for all three configurations and the MC predictive's inside it; either way validation NLL changes by at most 0.00035.

TS-MSP adds no encoder passes. MC dropout needs 40 encoder passes per read instead of two, and the Laplace predictive reuses the penultimate features of the deterministic pass.

#### Validation splits and thresholds

Temperatures, prior precisions and thresholds are fitted on 500,000 reads drawn with a fixed seed from each configuration's own validation split. The historical runs did not store split indices, so each split was rebuilt by rerunning the seed-42 rule of the training data loader (a random permutation for the exact 13-mer configurations, a stratified split for the 6-mer configuration). Forward-only inference over each complete rebuilt split reproduces the recorded number of correct validation reads at the selected epoch exactly: 24,796,753 of 25,000,000 (exact, 250M), 4,555,591 of 5,000,000 (exact, 50M) and 3,463,860 of 5,000,000 (6-mer). These reads did not contribute gradient updates; like the gut test set, they come from the training reference genomes. After fitting temperature by NLL, the main threshold retains the most confident 99.065% of validation reads. This coverage target comes from Kraken 2's gut-test output, so the protocol is not wholly independent of the test set. Targets of 95% coverage and selective accuracy of at least 99% and 99.5% are also reported. Thresholds are applied unchanged to the test set, the ANI ladder and L3. A separate comparison keeps, on each test set, the fraction of reads that Kraken 2 classifies there; because it sets coverage on the test set, it is descriptive only.

#### Novel-genus pool

L3 contains 492,000 reads simulated with the same ART protocol from 123 evaluated genomes out of 130 candidates, of genera outside the 120-genus label space chosen as sister genera within the training families. Every genus assignment on L3 is wrong. Far-rung and L3 genomes both lack a close reference, so the far-versus-L3 contrast asks whether a score responds to label-space membership beyond divergence from the references. Separation is summarized by AUROC and by acceptance at the threshold accepting 95% of the test set.

#### MetaTransformer

MetaTransformer 13-mer uses its published model inference path (forward strand only, float16 autocast, batches of 1,024). A re-implemented tokenizer gives the same token identifiers as MetaTransformer's own transform on the first 20,000 reads of every set, and the stored test-set predictions are reproduced with 0 differing reads at 250M and 2 at 50M. MetaTransformer drew its own 90/10 split from the same simulated pools, and both models are additionally calibrated on 500,000 reads of their own validation files (Table S22). For the 250M model, the validation file (25,007,326 reads) was recovered from the training cluster and checked by rebuilding the split: rerunning MetaTransformer's splitting rule on the 250M pool (Python `random.Random(42)`, 90% training) gives a validation split with the same number of reads that contains all 500,000 reads sampled from the file, whereas seed 43, the negative control, gives 24,997,777 reads containing 50,094 of them. On the sampled reads, full-length accuracy is 98.723%. With the training-time transform, which trims each read at random by 0–75 bases, loss, precision and recall are 0.1401, 0.9741 and 0.9687, against 0.1368, 0.9747 and 0.9694 at the last best checkpoint in the training log; $T = 1.5907$. The 50M model's file has 4,999,993 reads (full-length accuracy 87.428%); with the same transform its mean loss is 0.8061 against 0.8093 in the training log at the selected checkpoint.

Before the 250M file was recovered, temperature and thresholds were cross-fitted on the test set: fitted on one half and applied to the other, in both directions, after removing the 2,436 reads whose sequence or reverse complement occurs in the 50M training pool (97,564 kept). Excluding nothing, or the 8,406 reads found in the 250M pool, gives the other two cross-fit rows of Table S22; for the ladder and L3 the values are fitted once on all kept reads. This version is kept as a consistency check: fold temperatures 1.5978 and 1.6185, test coverage 99.057% against 99.070% with selective accuracy 99.191% against 99.204%, and L3 acceptance 61.94% against 61.97%.

The KmerFormer validation subsample is not used for MetaTransformer: roughly 90% of its reads are expected to be MetaTransformer training reads. MetaTransformer's accuracy there is 99.296% (250M) and 97.332% (50M) versus 98.683% and 87.459% on the test set, and thresholds fitted there give 98.561% and 94.992% test coverage rather than the 99.065% target.

MetaTransformer 6-mer at 50M reads, shown in main-text Fig. 7, is calibrated the same way on 500,000 reads of the 50M validation file named in its training configuration, the file used for the 13-mer model at 50M. Its rerun predictions match the stored ones on every read of the strain, species and far rungs, and its threshold leaves 0.96% of gut test-set reads unassigned.

These temperature-scaled thresholds are diagnostic additions to MetaTransformer; its original output rule uses raw MSP $\geq 0.5$. The main-text common-read comparison uses that original rule, KmerFormer's validation TS-MSP threshold and native Kraken 2 declines. It keeps MetaTransformer's rule as published, a choice made after both versions had been run, so the comparison is exploratory. It retains 98,272 of 100,000 reads; paired accuracy intervals resample reads 1,000 times and an exact McNemar test compares paired correctness, while detection redraws 1,000-read communities from that pool and resamples communities for its intervals. Giving MetaTransformer the validation-fitted TS-MSP rule instead retains 97,950 reads and gives a 0.34-point KmerFormer accuracy lead (95% interval 0.30–0.39). The main-text comparison therefore evaluates complete output pipelines on their shared subset.

#### Results

Tables S19–S20 give calibration, ranking and fixed thresholds. Temperature scaling gives the lowest expected calibration error for every configuration. MC-dropout MI gives the lowest area under the risk–coverage curve (AURC) for the exact 13-mer configurations (0.00053 versus 0.00091 for TS-MSP at 250M) and the highest for the 6-mer configuration (0.12607 versus 0.09427). The 250M exact configuration keeps 99.823% selective accuracy at 95% coverage and 99.943% at 70%, below Kraken 2's 99.997% on the reads it classifies.

Table S21 and Fig. S10 cover the far rung and L3. When each configuration keeps the fraction of far-rung reads that Kraken 2 classifies, accuracy on the fourteen shared genera is 65.90% for Kraken 2, 42.85% for the 6-mer configuration, 34.17% for MetaTransformer at 250M and 21.65% for the 250M exact configuration. Over all 749,933 far-rung reads, the 6-mer configuration exceeds Kraken 2 (60.97% versus 53.71%). At 95% test acceptance, far-minus-L3 acceptance ranges from $-0.21$ to 3.95 points across scores (TS-MSP: $-0.01$–2.97; AUROC 0.509–0.521). The largest separation, from MC-dropout MI on the 6-mer configuration (AUROC 0.545; 3.50 points), comes from that configuration's worst in-distribution score. Supplementary Data 1 lists every score (`s2_uncertainty/full_tables.xlsx`): validation and test-set calibration and ranking, thresholds, ANI ladder and L3 acceptance, Kraken 2-coverage-matched accuracy and separation of read sets.

An earlier experiment (E44) had tested the same question on MetaTransformer and NT-v2 with normalized entropy (100,000 reads per set, seed 17, threshold accepting 95% of strain-rung reads). Rerun with this study's MetaTransformer inference, it reproduces E44's strain-versus-L3 AUROC to six decimals (0.831787 at 250M, 0.745704 at 50M) and its acceptance rates exactly (Table S23). The NT-v2 and MetaTransformer 6-mer configurations were not rerun under that protocol.

#### Deep ensemble and family-level fallback

Two further approaches were tested after the main analysis (Table S24). A deep ensemble averages the temperature-scaled RC-TTA probabilities of the three repeats in Table S16; each member's validation recount equals its training record, and its test-set accuracy equals the value in that table. On the test set the ensemble improves accuracy to 54.785% from a member mean of 54.115% and AURC to 0.20679 from 0.21198, while its ECE rises from 0.39% to 1.23% because the averaged probabilities were not recalibrated. The far-versus-L3 AUROC of its confidence, entropy and agreement scores, of the single members and of MC-dropout confidence and entropy is 0.487–0.500; mutual information reaches 0.527 for the ensemble and 0.538 for MC dropout.

A family head, one linear layer on the frozen input of each main configuration's final genus layer, predicts the 59 families of the 120 genera. A read below the genus threshold receives a family when the family confidence passes a second threshold fixed on validation reads. For genera seen in training this works: the 250M exact configuration's family head is correct on 99.06% of test reads, and with the genus threshold at 95% validation coverage, 3.65% of test reads fall back to the correct family and 0.41% to a wrong one. All 123 L3 genomes belong to families in the label space, yet the family head is correct on 11.04% of L3 reads at 250M and 19.76% for the 6-mer configuration, against 1.69% for a uniform guess and 0.74–0.94% for heads trained on a shuffled genus-to-family map. At the main thresholds 0.12% of L3 reads fall back to the correct family, because the genus threshold already accepts most of them. Kraken 2's database taxonomy has genus and species nodes but no family nodes, so it has no family-level output to compare.

Reproduction: `python3 -I figures_src/s2_uncertainty_tables.py build --target paper`; the `selftest` command stages one failure per check and requires each to be caught. Per-read validation, ladder and L3 scores are not bundled; their source paths are in the bundle's `SOURCES.json`.

**Table S19: Calibration and error ranking on the gut test set.** KF = KmerFormer, MT = MetaTransformer. Acc.: accuracy (%) of the predictions each score accompanies (MC dropout and Laplace use their own predictive distributions; the MI row shares the ECE and NLL of the MC predictive). AURC: area under the risk–coverage curve. Err.-det. AUROC: ranking of correct above incorrect reads. ECE (%, 15 equal-width bins); NLL in nats. Sel. acc.: accuracy (%) on the most confident 99.065% and 95% of reads (coverage set on the test set). MT is forward-only, with temperatures from its own validation files.

| Configuration | Score | Acc. | AURC | Err.-det. AUROC | ECE | NLL | Sel. acc. 99.065% | Sel. acc. 95% |
|---|---|---|---|---|---|---|---|---|
| KF exact 13-mer, 1L, 250M | MSP ($T$=1) | 99.155 | 0.00105 | 0.9363 | 1.12 | 0.0457 | 99.487 | 99.808 |
| | TS-MSP | 99.155 | 0.00091 | 0.9447 | 0.19 | 0.0381 | 99.512 | 99.823 |
| | MC-dropout MSP | 99.164 | 0.00086 | 0.9437 | 1.51 | 0.0475 | 99.493 | 99.815 |
| | MC-dropout MI | 99.164 | 0.00053 | 0.9532 | 1.51 | 0.0475 | 99.483 | 99.823 |
| | Laplace (MC) | 99.154 | 0.00105 | 0.9364 | 1.12 | 0.0457 | 99.487 | 99.808 |
| KF exact 13-mer, 1L, 50M | MSP ($T$=1) | 91.152 | 0.01136 | 0.9361 | 0.54 | 0.4002 | 91.839 | 94.294 |
| | TS-MSP | 91.152 | 0.01133 | 0.9362 | 0.50 | 0.3999 | 91.838 | 94.297 |
| | MC-dropout MSP | 91.167 | 0.01110 | 0.9369 | 1.08 | 0.3985 | 91.854 | 94.332 |
| | MC-dropout MI | 91.167 | 0.01056 | 0.9347 | 1.08 | 0.3985 | 91.675 | 93.884 |
| | Laplace (MC) | 91.145 | 0.01147 | 0.9353 | 0.65 | 0.3998 | 91.843 | 94.300 |
| KF 6-mer, 29L, 50M | MSP ($T$=1) | 69.519 | 0.09428 | 0.8716 | 0.99 | 1.0803 | 70.054 | 72.260 |
| | TS-MSP | 69.519 | 0.09427 | 0.8717 | 0.33 | 1.0797 | 70.056 | 72.260 |
| | MC-dropout MSP | 69.525 | 0.09547 | 0.8681 | 2.01 | 1.0860 | 70.043 | 72.220 |
| | MC-dropout MI | 69.525 | 0.12607 | 0.7784 | 2.01 | 1.0860 | 69.699 | 70.778 |
| | Laplace (MC) | 69.521 | 0.09429 | 0.8716 | 0.96 | 1.0803 | 70.055 | 72.257 |
| MT 13-mer, 250M | MSP ($T$=1) | 98.683 | 0.00040 | 0.9791 | 0.72 | 0.0591 | 99.211 | 99.867 |
| | TS-MSP | 98.683 | 0.00041 | 0.9791 | 0.20 | 0.0482 | 99.206 | 99.862 |
| MT 13-mer, 50M | MSP ($T$=1) | 87.459 | 0.01601 | 0.9430 | 4.23 | 0.5613 | 88.139 | 90.828 |
| | TS-MSP | 87.459 | 0.01601 | 0.9432 | 0.38 | 0.5178 | 88.134 | 90.816 |

**Table S20: Validation thresholds applied to the gut test set (TS-MSP).** Val. cov.: validation coverage (%). Test cov. and Sel. acc.: test-set coverage and accuracy on accepted reads (%). Declined: of 100,000 reads. [b]Fitted on MT's own validation files; threshold values not shown.

| | | | Target coverage 99.065% | | | | Target coverage 95% | |
|---|---|---|---|---|---|---|---|---|
| Configuration | $T$ | $\tau$ | Val. cov. | Test cov. | Sel. acc. | Declined | Test cov. | Sel. acc. |
| KF exact 13-mer, 1L, 250M | 0.7834 | 0.798 | 99.065 | 99.081 | 99.507 | 919 | 95.113 | 99.821 |
| KF exact 13-mer, 1L, 50M | 0.9766 | 0.197 | 99.065 | 99.077 | 91.834 | 923 | 95.112 | 94.234 |
| KF 6-mer, 29L, 50M | 1.0283 | 0.145 | 99.065 | 99.033 | 70.076 | 967 | 94.937 | 72.293 |
| MT 13-mer, 250M[b] | 1.5907 | – | – | 99.070 | 99.204 | 930 | 94.912 | 99.868 |
| MT 13-mer, 50M[b] | 1.3647 | – | – | 99.087 | 88.123 | 913 | 95.068 | 90.772 |

**Table S21: Far rung and novel-genus pool (L3) at the validation threshold** (TS-MSP, target coverage 99.065%). Accepted: reads given a genus (%); Acc. of accepted: correct among them (%); every accepted L3 read is wrong. Matched far acc.: accuracy when each configuration keeps the fraction of far-rung reads that Kraken 2 classifies (11.49% of the fourteen-genus subset, 9.56% of all reads); descriptive only. Far vs L3: AUROC of TS-MSP between all far-rung and L3 reads, and far minus L3 acceptance (points) at the threshold accepting 95% of the test set. [c]Kraken 2's single operating point: 9.56% of far-rung and 8.00% of L3 reads assigned.

| | Far rung, 14 genera | | L3 | Matched far acc. | | Far vs L3 | |
|---|---|---|---|---|---|---|---|
| Method | Accepted | Acc. of accepted | Accepted | 14 genera | All reads | AUROC | Gap (pp) |
| Kraken 2, genus-aware | 11.49 | 65.90 | 8.00 | 65.90 | 53.71 | – | 1.56[c] |
| KF exact 13-mer, 1L, 250M | 30.29 | 17.10 | 30.81 | 21.65 | 19.07 | 0.521 | 1.22 |
| KF exact 13-mer, 1L, 50M | 85.79 | 10.96 | 86.90 | 20.88 | 19.89 | 0.521 | 2.97 |
| KF 6-mer, 29L, 50M | 96.93 | 22.88 | 97.67 | 42.85 | 60.97 | 0.509 | −0.01 |
| MT 13-mer, 250M | 60.67 | 14.61 | 61.97 | 34.17 | 31.34 | 0.514 | 1.52 |
| MT 13-mer, 50M | 91.36 | 11.74 | 92.15 | 30.60 | 31.51 | 0.511 | 1.22 |

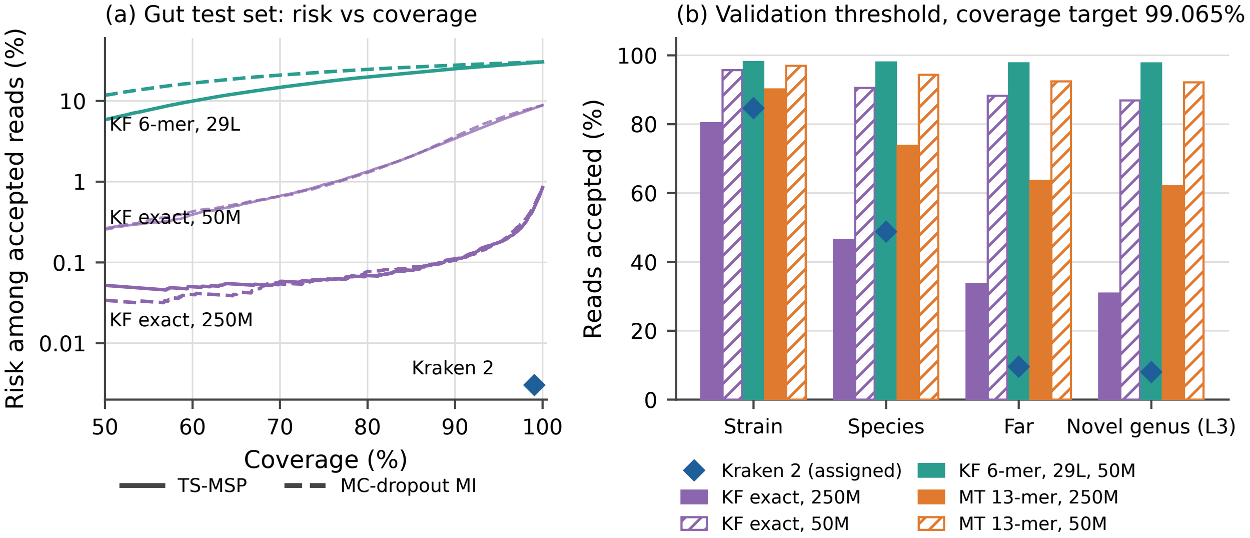



**Figure S10: Uncertainty scores in and beyond the reference.** (a) Risk among accepted reads (100% minus selective accuracy, logarithmic axis) against coverage on the gut test set for the three KmerFormer configurations: TS-MSP (solid) and MC-dropout mutual information (dashed). The diamond is Kraken 2's operating point (99.065% coverage, 99.997% accuracy on classified reads). MI has the lower AURC on the two exact 13-mer configurations and the higher on the 29-layer 6-mer configuration. (b) Reads accepted at the validation threshold (TS-MSP, target coverage 99.065%) on the ANI-ladder rungs (all reads) and on L3, where every accepted read is wrong; diamonds give Kraken 2's assigned fractions. Hatched bars are the 50M configurations of each family. Each neural configuration accepts far-rung and L3 reads at rates within 2.82 points of each other; Kraken 2's differ by 1.56 points.

**Table S22: MetaTransformer temperature and threshold versions.** Scored on: reads used for accuracy and ECE (kept: sequence and reverse complement absent from the named training pool, 50M unless stated). $T$: temperature, or the two fold temperatures of a cross-fit. Coverage, selective accuracy and declined reads refer to the test set at the 99.065% target, over kept reads for cross-fits.

| | | | | | | Target coverage 99.065% | | |
|---|---|---|---|---|---|---|---|---|
| Version | Scored on | $T$ | Acc. | ECE $T{=}1$ | ECE TS | Test cov. | Sel. acc. | Declined |
| *MT 13-mer, 250M* | | | | | | | | |
| Own validation file | own val. subsample | 1.5907 | 98.723 | 0.68 | 0.17 | – | – | – |
| | test pool, all | 1.5907 | 98.683 | 0.72 | 0.20 | 99.070 | 99.204 | 930 |
| KF validation subsample (not used) | KF val. subsample | 1.4479 | 99.296 | 0.33 | 0.11 | – | – | – |
| | test pool, all | 1.4479 | 98.683 | 0.72 | 0.34 | 98.561 | 99.407 | 1,439 |
| Two-fold cross-fit on test pool | test pool, kept | 1.598/1.619 | 98.663 | 0.74 | 0.17 | 99.057 | 99.191 | 920 |
| | test pool, all | 1.618/1.593 | 98.683 | 0.72 | 0.18 | 99.066 | 99.204 | 934 |
| | test pool, kept (250M) | 1.613/1.612 | 98.632 | 0.76 | 0.17 | 99.064 | 99.159 | 857 |
| *MT 13-mer, 50M* | | | | | | | | |
| Own validation file | own val. subsample | 1.3647 | 87.406 | 4.25 | 0.31 | – | – | – |
| | test pool, all | 1.3647 | 87.459 | 4.23 | 0.38 | 99.087 | 88.123 | 913 |
| KF validation subsample (not used) | KF val. subsample | 1.1429 | 97.332 | 0.43 | 0.23 | – | – | – |
| | test pool, all | 1.1429 | 87.459 | 4.23 | 2.64 | 94.992 | 90.829 | 5,008 |
| Two-fold cross-fit on test pool | test pool, kept | 1.371/1.364 | 87.173 | 4.33 | 0.41 | 99.067 | 87.843 | 910 |
| | test pool, all | 1.373/1.362 | 87.459 | 4.23 | 0.39 | 99.063 | 88.134 | 937 |
| | test pool, kept (250M) | 1.363/1.371 | 86.771 | 4.45 | 0.43 | 99.064 | 87.444 | 857 |

**Table S23: Reproduction of E44.** 100,000 reads per set (seed 17), normalized entropy, threshold accepting 95% of strain-rung reads. Gap: far minus L3 acceptance from the E44 values. [e]Single operating point over all far-rung and L3 reads.

| | AUROC, strain vs L3 | | Accepted, far | | Accepted, L3 | | |
|---|---|---|---|---|---|---|---|
| Model | E44 | Rerun | E44 | Rerun | E44 | Rerun | Gap (pp) |
| MT 13-mer, 250M | 0.831787 | 0.831787 | 80.24 | 80.24 | 78.50 | 78.50 | 1.74 |
| MT 13-mer, 50M | 0.745704 | 0.745704 | 87.46 | 87.46 | 86.93 | 86.93 | 0.53 |
| NT-v2 6-mer, 50M | 0.568574 | – | 93.92 | – | 94.05 | – | −0.13 |
| MT 6-mer, 50M | 0.491366 | – | 94.68 | – | 95.14 | – | −0.46 |
| Kraken 2, genus-aware[e] | – | – | 9.56 | 9.56 | 8.00 | 8.00 | 1.56 |

**Table S24: Deep ensemble and family-level fallback.** (a) Gut test set, 16-layer 5M-read 6-mer KmerFormer: the mean of the three single models with TS-MSP, MC dropout on repeat 1, and the three-member ensemble with its maximum softmax probability (MSP), predictive entropy, mutual information (MI) and the share of members agreeing with its prediction. Columns as in Table S19; Sel. acc.: accuracy on the test reads accepted at the validation threshold for 99.065% coverage. Far vs L3 and Gap as in Table S21. (b) Family head on each main configuration's frozen encoder: accuracy over all reads, the same head trained on a shuffled genus-to-family map, and the shares of reads output as the correct family, a wrong family or unclassifiable at two settings of the genus threshold (validation coverage) and the family threshold (validation selective accuracy). (c) Kraken 2's genus outcomes and the share of all reads it assigns to a wrong genus of the true family; its database has no family rank.

| Score | Acc. | AURC | Err.-det. AUROC | ECE | NLL | Sel. acc. val. $\tau$ | Far vs L3 AUROC | Gap (pp) |
|---|---|---|---|---|---|---|---|---|
| *(a) Deep ensemble of the three 16-layer 5M 6-mer repeats, primary pool* | | | | | | | | |
| Single model, TS-MSP (mean of 3) | 54.115 | 0.21198 | 0.8254 | 0.39 | 1.6979 | 54.546 | 0.494 | −0.61 |
| MC dropout, MSP | 54.107 | 0.21204 | 0.8252 | 0.50 | 1.6931 | 54.524 | 0.492 | −0.70 |
| MC dropout, MI | 54.107 | 0.26238 | 0.7194 | 0.50 | 1.6931 | 54.264 | 0.538 | 3.10 |
| Ensemble, MSP | 54.785 | 0.20679 | 0.8255 | 1.23 | 1.6715 | 55.214 | 0.494 | −0.61 |
| Ensemble, entropy | 54.785 | 0.21233 | 0.8139 | 1.23 | 1.6715 | 55.196 | 0.490 | −0.71 |
| Ensemble, MI | 54.785 | 0.26088 | 0.7151 | 1.23 | 1.6715 | 54.940 | 0.527 | 1.43 |
| Ensemble, agreement | 54.785 | 0.21046 | 0.8145 | 1.23 | 1.6715 | 55.228 | 0.500 | 0.31 |

| | | | Genus cov. 99.065%, family 95% | | | Genus cov. 95%, family 90% | | |
|---|---|---|---|---|---|---|---|---|
| Set | Family head | Shuffled map | Family correct | Family wrong | Uncl. | Family correct | Family wrong | Uncl. |
| *(b) KF exact 13-mer, 1L, 250M: family fallback (%)* | | | | | | | | |
| Primary pool | 99.06 | 1.73 | 0.04 | 0.00 | 0.88 | 3.65 | 0.41 | 0.83 |
| Strain | 80.80 | 3.33 | 0.35 | 0.01 | 19.34 | 20.28 | 6.90 | 14.05 |
| Species | 49.13 | 4.06 | 0.97 | 0.02 | 52.64 | 23.96 | 17.60 | 36.98 |
| Far | 19.05 | 4.72 | 0.14 | 0.04 | 66.19 | 9.61 | 28.68 | 51.38 |
| L3 | 11.04 | 0.94 | 0.12 | 0.05 | 69.02 | 4.85 | 31.15 | 54.90 |
| *KF exact 13-mer, 1L, 50M* | | | | | | | | |
| Primary pool | 90.85 | 1.90 | 0.00 | 0.00 | 0.92 | 0.03 | 0.00 | 4.86 |
| Strain | 69.36 | 3.86 | 0.00 | 0.00 | 4.30 | 0.15 | 0.00 | 18.82 |
| Species | 44.09 | 4.34 | 0.00 | 0.00 | 9.46 | 0.28 | 0.01 | 36.75 |
| Far | 18.84 | 4.87 | 0.00 | 0.00 | 11.76 | 0.05 | 0.02 | 44.71 |
| L3 | 11.03 | 0.92 | 0.00 | 0.00 | 13.10 | 0.04 | 0.02 | 47.68 |
| *KF 6-mer, 29L, 50M* | | | | | | | | |
| Primary pool | 72.73 | 1.90 | 0.00 | 0.00 | 0.97 | 0.00 | 0.00 | 5.06 |
| Strain | 56.31 | 3.75 | 0.00 | 0.00 | 1.96 | 0.01 | 0.00 | 9.07 |
| Species | 53.73 | 2.99 | 0.00 | 0.00 | 2.06 | 0.01 | 0.00 | 9.16 |
| Far | 33.92 | 3.71 | 0.00 | 0.00 | 2.31 | 0.00 | 0.00 | 11.08 |
| L3 | 19.76 | 0.74 | 0.00 | 0.00 | 2.33 | 0.00 | 0.00 | 11.07 |

| Set | Genus correct | Genus wrong | Declined | Wrong genus, true family |
|---|---|---|---|---|
| *(c) Kraken 2, genus-aware (%)* | | | | |
| Strain | 81.77 | 2.89 | 15.34 | 1.07 |
| Species | 44.64 | 4.15 | 51.21 | 2.21 |
| Far | 5.14 | 4.43 | 90.44 | 1.33 |
| L3 | 0.00 | 8.00 | 92.00 | 4.32 |
